# Testing optical embolism tracking against cumulative water loss using mass conservation

**DOI:** 10.64898/2026.12.12.773606

**Authors:** Zhongyuan Wang, Jiangbo Xie, Hairong Qian, Linfeng Ye, Qi Wu, Shuyi Hong, Yan Li

## Abstract

Optical vulnerability (OV) methods are widely used to construct xylem vulnerability curves, but cross-method calibration lacks an independent anchor. We test a method-internal water-mass-balance screen in a closed system, relating embolism percentage (Φ; PEP optically, PLC hydraulically) to cumulative water loss 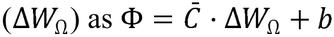. Because first-occurrence accounting makes monotonicity structural, positive coupling 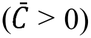, rather than monotonicity alone, provides the discriminating test; 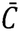 quantifies response efficiency to water loss.

Using a portable leaf-chamber microscope coupled to an LI-6800 gas-exchange system, we screened NewXylem and Cavitools on *Triadica sebifera*: 18 plants in the 2025 batch and 11 runs in 2026. All 29 samples showed positive coupling, but the pipelines diverged with the same ranking in both batches: NewXylem’s 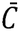 exceeded Cavitools’ (2025: 0.275 vs 0.0545, P < 0.001; 2026: 0.112 vs 0.007, P = 0.04), and its *Ψ*_*PEP*,12_ was less negative by 0.40 MPa (2025) and 0.24 MPa (2026) (exact P < 0.001 both).

Once control-volume assumptions are met, mass conservation thus provides a reference-free, falsifiable validation test: monotonicity alone is structural and non-discriminating, whereas coupling strength distinguishes pipelines and shifts validation from cross-method agreement to consistency with the plant’s own water balance.

## 1. Introduction

As climate change intensifies the frequency and severity of drought events, hydraulic failure induced by xylem embolism has become a key trait for predicting forest dieback, crop yield collapse, and vegetation–climate feedbacks (Sperry & Tyree, 1988; McDowell *et al*., 2008; Choat *et al*., 2012; Johnson *et al*., 2022; Bose *et al*., 2024; Torres-Ruiz *et al*., 2024). Vulnerability curves—quantifying the decline in xylem water transport capacity with decreasing water potential—have become one of the most influential measurements in plant ecophysiology. Traditional methods include bench-top dehydration, centrifugation, air-injection, micro-computed tomography (μCT), ultrasonic acoustic emission (UAE), the pneumatic method, and optical vulnerability (OV); other approaches are variants or refinements of these seven families. However, these seven representative method families operate under mutually incompatible physiological boundary conditions, and their outputs are phenomenologically distinct variables rather than alternative estimates of a single biological truth (Cochard *et al*., 2013; Pratt *et al*., 2020; Savi, 2023; Losso *et al*., 2025)

Systematic comparisons among methods reveal a paradox: at *Ψ*_50_, different methods often exhibit striking “agreement,” yet systematic differences persist in the early segment (*Ψ*_12_), the late segment (*Ψ*_88_), and the slope (Cochard *et al*., 2005; Choat *et al*., 2010; Pratt *et al*., 2020; Feng *et al*., 2023; West *et al*., 2024). *Ψ*_50_ “convergence” may therefore mask a deeper divergence; likewise, cross-method calibration lacks an independent anchor, because calibrating one biased method against another is circular (Xie *et al*., 2026).

What, then, should verify the accuracy of a vulnerability curve? The fundamental reason why methods cannot validate each other is that they alter different boundary conditions: excised vs. living, static vs. dynamic, destructive vs. non-destructive. The “gold standard” should therefore rest not on cross-method numerical agreement, but on physiological fidelity—how closely a method’s boundary conditions match the real state during natural drought. This defines the functional-validation framework: rather than asking whether one method’s output is numerically equivalent to another’s, we test whether its functional tissue proportion index predicts live physiological decline, with physical conservation as the minimum empirical threshold: in a closed system, cumulative water loss Δ*W*_Ω_ must drive embolism accumulation Φ (i.e., the percentage of embolized pixels, PEP) in a physically consistent manner. The geometric basis for this framework is presented in Box 1, and the framework itself in Box 2. Here we implement an experimental test, using a portable leaf-chamber microscope (PLCM) and the NewXylem algorithm to validate optical vulnerability against physical conservation.

OV is currently the most practical technique for continuous, same-site tracking of the whole dehydration process at second-scale resolution over several days in an intact, living plant under dynamic transpiration and simultaneous photosynthesis. This builds on the *in vivo* optical-dendrometry lineage (Bourbia & Brodribb, 2023; Bourbia *et al*., 2023; Bourbia *et al*., 2025; Harrison Day *et al*., 2026), but tests a different question: water-mass conservation of the embolism signal itself. μCT is limited by radiation dose, time throughput, and site constraints, allowing only short-term snapshots (Petruzzellis *et al*., 2018); centrifuge, bench-top dehydration, air-injection, and pneumatic methods operate entirely under excised, static, destructive conditions, completely reconstituting the organ’s hydraulic environment. However, this potential has long remained unrealized due to two methodological blind spots: (i) the detection gates of traditional software platforms (Cavitools’ fixed grayscale increment gate and median kernel; OSOV’s operator-set global thresholds) can miss early fine-vein embolism signals; and (ii) the classic spatial-separation design in the literature between photosynthetic physiology and embolism measurements (Hochberg *et al*., 2017; Creek *et al*., 2019; Corso *et al*., 2020).

The PLCM and NewXylem together provide the technical basis for the same-site mass-conservation test reported here. They do not, by themselves, constitute a new OV method or the first *in vivo* OV validation (Wang *et al*., 2026). In the transmitted-light OV framework, embolized conduits exhibit optical contrast changes due to the liquid-to-gas phase transition within the lumen (Brodribb *et al*., 2016), and the downstream mesophyll becomes irreversibly darkened due to hydraulic disconnection (Brodribb *et al*., 2021).

Leaf xylem vulnerability is operationally defined as the percentage of embolized pixels (PEP; Φ(*t*), definition in Methods); correspondingly, 100 − Φ(*t*)is defined as the optically patent pixel proportion (OPPP; i.e., the fraction of vein pixels that remain optically patent), serving as an optical-state index for tracking the decline of transpiration and photosynthesis in living plants.

Using *Triadica sebifera* as the material, we tested the physical-conservation framework under controlled progressive dehydration (intact plants uprooted, roots wrapped in wet paper towels, natural dehydration). The main analysis is based on the 2025 batch (n = 18, first-generation instrument configuration, no leaf-temperature probe or direct *g*_s_ measurement); the 2026 batch (n = 11, second-generation configuration with added leaf-temperature probe and simultaneous *g*_s_ measurement) serves a supplementary role for inferential-closure and energy-balance diagnostics, reported separately in the Notes S1 and not included in the main statistics. To be clear, the goal of this paper is to test whether NewXylem passes the physical-conservation screen and its improvement relative to Cavitools. A full temporal-coupling validation, which requires simultaneous *g*_s_ measurements and tests whether the lag pattern is repeatable within a species, remains a future direction (Xie *et al*., 2026, Section 2.5.7). By eliminating spatial-separation confounding and establishing physical conservation as the minimum empirical threshold, this paper supports interpreting OV as a live observation window on the dynamics of xylem hydraulic status, rather than only as a PLC surrogate, providing a biologically grounded tool for plant hydraulics.

## 2. Materials and Methods

### 2.1 Plant material and experimental conditions

*Triadica sebifera* (L.) Small (Euphorbiaceae), Chinese tallow tree, is a fast-growing deciduous tree native to subtropical China and invasive in the southeastern United States.

#### Plant cultivation

Plants were maintained under standard greenhouse conditions, planted in plastic pots (30 cm diameter, 35 cm height) with a substrate of nutrient soil : perlite = 3 : 1 (v/v) and fully irrigated half-strength Hoagland solution (Hoagland & Arnon, 1938). Over the experiment period, plants were tested individually. Before each experiment, one randomly selected plant was moved to a growth chamber (25 °C, 60% relative humidity, 400 µmol m^-2^ s^-1^ photosynthetic photon flux density) for a one-week acclimation period, and was then measured over a ∼24-h period from morning to the following morning.

#### 2025 batch (main analysis)

From the cultivated cohort, 18 independent 4-year-old saplings (height 213.12 ± 12.54 cm, basal diameter 4.23 ± 0.57 cm) were randomly selected and measured with the first-generation PLCM configuration (without a leaf-temperature probe). Gas-exchange recording (∼6 h per run) was limited by cartridge endurance; it suffices because E reached its plateau within this window, matching the analysis window by design.

#### 2026 batch (supplementary)

From a different cohort, 11 independent 2-year-old seedlings (height 101.04 ± 9.46 cm, basal diameter 0.83 ± 0.11 cm) were randomly selected and measured with the second-generation PLCM (adding a leaf-temperature probe for simultaneous stomatal conductance measurement). The protocol was identical to the 2025 batch except for LI-6800 sampling at 1-min intervals (Wang *et al*., 2026). All analyses of this batch are reported Notes S1 Section 10.

#### Between-batch comparability

The two batches (2025 and 2026) differed in ontogenetic stage (saplings vs. seedlings), plant cohort, and instrument generation; because these factors are fully confounded, the absolute values of the coupling coefficient 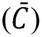 are not directly comparable across batches. The 2025 batch therefore constitutes the sole primary statistical population, and all primary cross-pipeline inference is drawn from it. The 2026 batch serves as an independent replication cohort: its results are reported descriptively, are not pooled with the 2025 population, and the only cross-batch inference drawn from it is the batch-heterogeneity test of 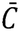 (Fig. S2; Notes S1, Section 10.6). The specific effect of ontogenetic stage on 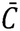 remains unresolved and would require targeted experiments across multiple age cohorts.

### 2.2 Portable Leaf Chamber Microscope (PLCM) and NewXylem software

The Portable Leaf Chamber Microscope (PLCM) integrates transmitted-light optical vulnerability (OV) imaging (Brodribb *et al*., 2016) with LI-6800 (LI-COR Environmental, Lincoln, NE, USA) gas-exchange measurements on the same leaf area (2.27 cm^2^), enabling continuous, simultaneous monitoring of embolism optical signals and transpiration (*E*_Ω_, from the optical window Ω) and photosynthesis (A) from the same leaf and same site. Imaging uses transmitted-mode constant-current white LED (matched to LI-6800 protocol PPFD 400 µmol m^−2^ s^−1^), leaf temperature maintained by PID feedback at 25.0 ± 0.5 °C, images acquired at 10-s intervals and synchronized with LI-6800 timestamps. Detailed descriptions of the instrument’s mechanical structure, electronic system, environmental control, and leak-check procedures are given in Wang *et al*. (2026).

The NewXylem software performs differencing of each frame against the initial (fully hydrated) frame and adaptive vein segmentation on the image sequence, lowering the minimum embolism-area threshold and relaxing pixel-connectivity constraints to directly capture early, small-area embolism events in fine veins (events systematically missed by traditional OV software’s fixed increment gates and smoothing kernels; Giese et al., 2024). Output is the percentage of embolized pixels (PEP) over total vein pixels, as a time series Φ(*t*) [We write Φ for the embolism percentage as measured by any method (PEP optically, PLC hydraulically); all measurements in this study are optical]:

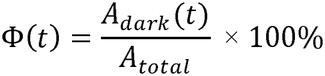

PEP is computed by initial-frame differencing with first-occurrence accounting: a vein pixel enters Φ(*t*) the first time its corrected greyscale falls below the adaptive threshold relative to the fully hydrated reference frame, and the cumulative register is never decremented—subsequent darkening of an already-recorded pixel is not re-counted even if the pixel has re-brightened in between. Re-brightening events (pixels newly brighter than the reference frame, transition-deduplicated per frame) are recorded in a separate diagnostic channel rather than subtracted from Φ(*t*), in both the main segmentation path and the auxiliary adjacent-frame differencing path (without area filtering); the auxiliary-path record, which additionally captures fine-scale brightening below the main path’s area threshold, is used for the brightening-event analyses reported in Sections 3.2 and 4.2 (see Wang *et al*., 2026, for the full dual-path architecture). These brightening diagnostics are not restricted to pixels with a previously registered embolized state and therefore do not constitute a strict post-embolism refilling metric. Φ(*t*) is therefore non-decreasing by construction and represents the cumulative proportion of vein pixels that have embolised at least once. Full re-brightening beyond the hydrated reference was rare: the per-frame proportion of vein pixels brighter than the reference frame had a median of 0.14% across all 29 samples (IQR 0.05 −0.31%) and reached only 4.31 −6.92% in the final frames of dehydration (Fig. S1). Φ(0) = 0% corresponds to zero embolised pixels in the fully hydrated state. In this study, we define 100 − Φ(*t*) as the optically patent pixel proportion (OPPP), an optical state index that predicts the timing and magnitude of declines in transpiration (E) and photosynthesis (A) in living plants by tracking the transition from liquid to gas phase in the optical field of view. Because OPPP is the complement of cumulative PEP, it is an operational optical index rather than a direct measure of the current net patent state when brightening occurs.

Φ(*t*) and 100 − Φ(*t*) are mathematically complementary, but the literature has long focused only on the former as a vulnerability indicator, without adequately exploiting the latter as a predictor of functional decline in living plants. In the fully hydrated state, Φ = 0%, 100 − Φ = 100%, corresponding to maximum photosynthesis and transpiration; as dehydration stress intensifies, if the decline trajectory of 100 − Φ(*t*) is synchronous with that of E and A (strictly limited to synchronous observations from the same leaf and same site to eliminate spatial artefacts), then the optically patent pixel proportion can serve as an effective predictive proxy for the proportion of functional tissue. If not synchronous, it suggests temporal decoupling between stomatal closure and embolism, or detection bias in the OV algorithm. In that case, Φ(*t*) acquires physiological meaning—it is the optical metric of functional loss.

These parameters are preset values based on fine-vein anatomical scales and do not rely on iterative optimization against any synchronized gas-exchange data. The open-source NewXylem platform (GNU Octave and Python implementations; MATLAB version used in-house). Software version details, image preprocessing details, and the user interface are described in Wang *et al*. (2026).

For reference, the same image sequences were also analyzed with the traditional OV software Cavitools (Giese *et al*., 2024). Cavitools gates on the adjacent-frame increment: a fixed grayscale threshold (default 5 gray levels per interval) truncates slow darkening, and a fixed median kernel (default 9) erodes small dispersed clusters; it outputs relative embolized area (RelArea)—by definition forced to normalize to 100% at the end of the sequence. Both algorithms analyze the same field of view and same time series; all differences arise solely from the detection end. Calibration between RelArea and NewXylem PEP is described in 2.4.2.

### 2.3 Synchronized dehydration protocol

On the evening before each run, the plant was irrigated to saturation and kept in complete darkness overnight, so that leaf water potential at the onset of dehydration equilibrated near zero. The following morning, the plant was gently removed from the substrate, roots wrapped in wet paper towels, and the whole plant placed in the growth chamber for continuous dehydration (modified whole-plant air dehydration; Harrison Day *et al*., 2023), with monitoring lasting ≥ 24 h. One healthy, fully expanded leaf was mounted in the PLCM (Section 2.2), and the coupled PLCM–LI-6800 system was sealed and leak-checked (Flow leak = 0). The LI-6800 was set to initial CO_2_ 400 µmol mol^-1^, relative humidity approximately 60%, flow rate 500 µmol s^-1^, leaf temperature 25.0 °C, VPD 1.5 kPa. Leaf water potential was measured on an adjacent leaf with a PSY1 psychrometer (ICT International, Armidale, NSW, Australia) installed in a modified PLCM leaf chamber in which the CMOS camera was replaced, while the LED light source (at the same intensity as the PLCM chamber) and annular soft-rubber sealing pad were retained; this chamber performed no optical imaging. The modified chamber replicated the PLCM illumination and background environmental conditions, keeping the water-potential axis on the same plant and organ scale as the optical embolism measurement (monitoring details in Wang *et al*., 2026).

Synchronized timestamp protocol: LI-6800 data were recorded at 5-min intervals in 2025 batch and 1-min intervals in 2026 batch, PLCM images at 10-s intervals (controlled by a hardware timer, independent of NewXylem software settings), and PSY1 readings every 10 min; all timestamps were uniformly calibrated to the experimental start time (t = 0, after the plant was mounted and A and E had stabilized). Because LI-6800 logging intervals differed between batches (5-min records in 2025, 1-min in 2026), we tested for resolution bias by aggregating the 2026 transpiration series to 5-min means and repeating the integration and regression. Across the 11 runs, down sampling changed median 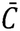 by +4.2% (range −11.7% to +41.3%; the upper extreme reflects a run with only 12 coarse-grid points) for NewXylem and by 0.0% (range −5.7% to +14.3%) for Cavitools, indicating that the batch differences in embolism–water-loss coupling are not artifacts of logging resolution.

### 2.4 Physical-conservation validation methods

#### 2.4.1 Validation window delineation

The end point of the net dehydration validation window is the point at which *E*_Ω_ has declined to a stable plateau (residual level); the start point is where *E*_Ω_ begins to decline persistently after its diurnal peak. The plateau criterion was: a continuous window (50 min) with coefficient of variation CV < 5% and mean below 30% of peak, including forward-looking stability verification; fallback criteria in order: *E*_Ω_ < 20% of peak and A ≤ 0, A ≤ 0, end of data. Φ was not used in window delineation to avoid circularity (Notes S1, Section 8.2).

#### 2.4.2 Estimation of the coupling coefficient 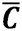

Within the validation window, at the original gas-exchange time points, PEP (Φ) is regressed linearly against cumulative transpiration Δ*W*_Ω_ = ∫ *E*_Ω_ *dt* (time integral of *E*_Ω_); the slope is the coupling coefficient 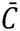 (integral form of 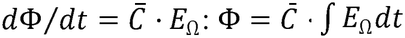; Notes S1, Section 5). Samples with fewer than 5 effective regression points within the window are flagged as QC failure. Cavitools output (RelArea, forced to 100% at sequence end) and NewXylem PEP (absolute proportion of the Mask) are not on the same physical scale; according to the definition of absolute proportion, Cavitools PEP is multiplied day-by-day by *k* = NX_PEP,final_ / 100 before entering the regression; raw and normalised coefficients are reported in parallel (Wang *et al*., 2026).

#### 2.4.3 Physical-conservation screening criterion

The physical-conservation screening test interval is from the start of the experiment to the window end point (i.e., the end of the net-dehydration window), within which cumulative transpiration Δ*W*_Ω_ = ∫ *E*_Ω_ *dt* increases monotonically. Traversing adjacent effective data points within this interval where cumulative transpiration increases monotonically, if Φ(t) shows a decrease of any magnitude (i.e., Δ*W*_Ω_ (*i*) > Δ*W*_Ω_(*i* − 1) and Φ (*i*) < Φ(*i* − 1)), it is counted as one violation. This test does not set a tolerance threshold—any positive-magnitude decrease is counted. Zero violations indicate passing the physical-conservation screen. This test only examines the directional constraint (monotonicity), not the response amplitude or the uniformity of temporal distribution; passing this test is a necessary condition, not a sufficient one, for an algorithm to be physically reasonable. The coupling coefficient 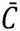 (Section 2.4.2), with sign and magnitude, is reported separately as a quantitative indicator of coupling strength. The main analysis is based on the 2025 batch (n=18); results for the 2026 batch sensitivity analysis are given in Notes S1, Section 10.2.

#### 2.4.4 Robustness analysis: flux-artefact exclusion

To exclude the possibility that the optical signal originates from flux artefacts inside the leaf chamber (rather than xylem hydraulic status), in the post-plateau segment where *E*_Ω_ falls to a residual low-flux plateau (CV < 10%), we linearly detrend Φ(*t*) and *E*_Ω_(*t*) separately and compute the Pearson correlation between the two residual series; if the residual fluctuations of Φ are not significantly correlated with those of *E*_Ω_ (decoupling), it indicates that the signal is not an oversensitive response to flux signals. This analysis does not presuppose the post-plateau direction of Φ evolution—according to the 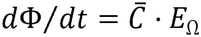 model, after window end *E*_Ω_ drops to residual levels, and Φ entering a plateau or slowly evolving with residual dehydration are both physically acceptable outcomes.

#### 2.4.5 Time-lag analysis

Transpiration occurs in the mesophyll intercellular spaces (evaporation surface), while air-seeding occurs in leaf vein conduits; a hydraulic propagation time lag may exist between them. The time lag Δ*t* is determined from experimental data by cross-correlation analysis, rather than assumed a priori. The calculation is performed on a unified time grid within the validation window (Section 2.4.1), taking NewXylem Vein-layer PEP; cross-correlation is performed between *E*_Ω_ and (100 − Φ):

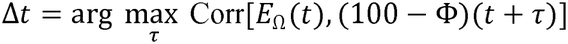

where Corr[., .] denotes the Pearson correlation coefficient, *τ* is the scan lag (range ±120− min and not exceeding half the series length; both series are z-score standardised); 100 − Φ is the optically patent (non-embolized) tissue proportion. The reason for using (100 − Φ) rather than Φ itself: during dehydration, *E*_Ω_ decreases while Φ increases; the two series trend in opposite directions, so the negative-correlation peak of the direct cross-correlation does not have a physically interpretable time-lag meaning; (100 − Φ) and *E*_Ω_ both decline in the same direction, so the positive-correlation peak abscissa can be read as a time lag. By the above definition, Δ*t* > 0 means that the decline in optically patent tissue proportion lags behind the decline in transpiration; Δ*t* < 0 means it precedes it. Physical estimation of the time lag needs to distinguish two levels: (i) hydraulic signal propagation lag (pressure-wave form in xylem, speed close to sound speed, negligible); (ii) threshold accumulation lag (air-seeding must wait for water potential to drop to the bubble-pressure threshold of pit membranes, usually minutes in experimental observations). The sign and magnitude of the measured Δ*t* are used to discriminate which of the two levels dominates (cross-correlation methodology in Notes S1, Section 6.3).

This time-lag analysis is an auxiliary diagnostic of signal source, not a formal test of temporal coupling (Xie *et al*., 2026).

#### 2.4.6 Vulnerability-curve fitting

Quality-controlled PSY1 records were interpolated to image-frame times for vulnerability-curve alignment, with the fully hydrated state at imaging start used as the Ψ_leaf_ ≈ 0 MPa anchor; interpolation did not increase the effective temporal resolution of the water-potential measurements.

Using the synchronously recorded PSY-1 water-potential data (*Ψ*_leaf_) and the PEP time series, vulnerability curves are fitted with a Weibull function (Neufeld *et al*., 1992):

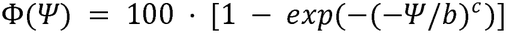

where b is the scale parameter and c is the shape parameter. The corresponding water potentials are extracted as *Ψ*_*PEP*,12_/*Ψ*_*PEP*,50_/*Ψ*_*PEP*,88_ (i.e., the leaf water potential at PEP = 12%/50%/88%). Although the physical-conservation validation itself does not depend on water-potential data, vulnerability-curve parameters are necessary metrics for comparison with the literature; therefore, PSY-1 water-potential data are used here to construct the *Ψ*-PEP relationship, not for the physical-conservation screening validation.

#### 2.4.7 Exponential decline of leaf water potential and organ-mismatch simulation

For each plant-run, the recorded leaf water potential was fitted to an exponential decay:

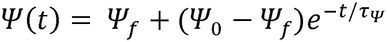

where *τ*_*Ψ*_ is the characteristic time constant (grid search over *τ*_*Ψ*_ with linear least squares for *Ψ*_0_ and *Ψ*_*f*_). To quantify the bias introduced by the cross-organ water-potential practice of the literature (leaf embolism imaged but *Ψ* measured on stem, petiole, or branch), the measured *Φ*(*t*) was remapped from the measured leaf-*Ψ* axis onto two linear stem-*Ψ* constructs sharing the tail point *Ψ*(*t*_*end*_) Scheme A, a straight line from *Ψ*_0_ to *Ψ*(*t*_*end*_) (linear decline); and Scheme B, a straight line through the leaf *Ψ* at PEP = 50% and *Ψ*(*t*_*end*_) (*Ψ*_*PEP*,50_-aligned). Weibull vulnerability curves were then refitted for the leaf axis and for both stem axes, and the shifts Δ*Ψ*_*x*_ = *Ψ*_(*PEP,x*),*stem*_ − *Ψ*_(*PEP,x*),*leaf*_ (*x* = 12, 50, 88) were computed.

### 2.5 Statistical methods

All analyses were performed in MATLAB (MathWorks, R2016b); image analysis was performed with NewXylem (open-source MATLAB, GNU Octave and Python implementations; see Section 2.2). The supplementary 2026 batch was not pooled with the main 2025 dataset (Section 2.1); the between-batch comparison (Mann–Whitney test) and all 2026 analyses are reported in Notes S1. Within the main batch, comparisons between NewXylem and Cavitools (coupling coefficient 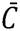 and vulnerability-curve parameters *Ψ*_*PEP*,12_/*Ψ*_*PEP*,50_/*Ψ*_*PEP*,88_) used two-sided paired Wilcoxon signed-rank tests (per batch); whether 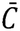 differed from zero was assessed by one-sample Wilcoxon signed-rank tests (per pipeline, per batch). Time-lag analyses used cross-correlation function peak tests; flux-artefact exclusion used Pearson correlation tests on detrended residuals; vulnerability curves were fitted with the Weibull function. Significance level α = 0.05. The QC threshold for 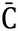 regression was ≥ 5 effective points within the validation window. Symbol definitions and known pitfalls of the physical-conservation screen are summarized in Notes S1, Tables S1 and S2.

The QC threshold for 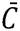 regression was ≥ 5 effective points within the validation window. Symbol definitions and known pitfalls of the physical-conservation screen are summarized in Notes S1, Tables S1 and S2.

## 3 Results

### 3.1 Validation window and data quality

The net-dehydration validation windows were successfully delineated for all 18 samples of the 2025 main-analysis batch, with no QC exclusions. End points for the 2025 batch were determined by the E-plateau criterion (continuous 50-min window with CV < 5% and mean below 30% of peak, including forward-looking stability verification).

Cavitools output was normalised day-by-day by coefficient *k* = NX_PEP,final_ / 100: 2025 batch *k* median 0.985 (IQR 0.940 – 0.995; the lowest value (20250712, *k* = 0.912, more than 7% below the batch median) and four other runs (0.914–0.939) fell just below the lower quartile, corresponding to final embolism of 91–94%: dehydration was near-complete on all retained runs (Table S3).

### 3.2 Core hypothesis test: physical-conservation screening passed by all

According to the physical-conservation screening criterion (Section 2.4.3), within the net-dehydration window from the start of the experiment to the window end point, the directional constraint of Φ(*t*) against cumulative transpiration ∫*E*_Ω_*dt* was checked sample-by-sample for the 2025 main-analysis batch (n = 18): all 18 samples (Vein layer and Cat layer) passed with zero violations (three representative runs are illustrated in Fig. 1; other runs see Figs. S5–S30), i.e., in all samples Φ(*t*) satisfied the necessary condition of not decreasing when cumulative water loss increased. This test only examines direction (monotonicity), not response amplitude or temporal uniformity. Therefore, passing this test only indicates that the outputs of both algorithms do not violate the basic directional constraint of water conservation; it does not imply that the two are equivalent in response efficiency—the coupling coefficient 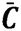 (Section 3.3) provides the quantitative distinction in response amplitude (see below). The corresponding result for the supplementary 2026 batch (zero violations in all 11 samples) is reported in Notes S1, Section 10.2 (Table S3).

**Fig. 1.**
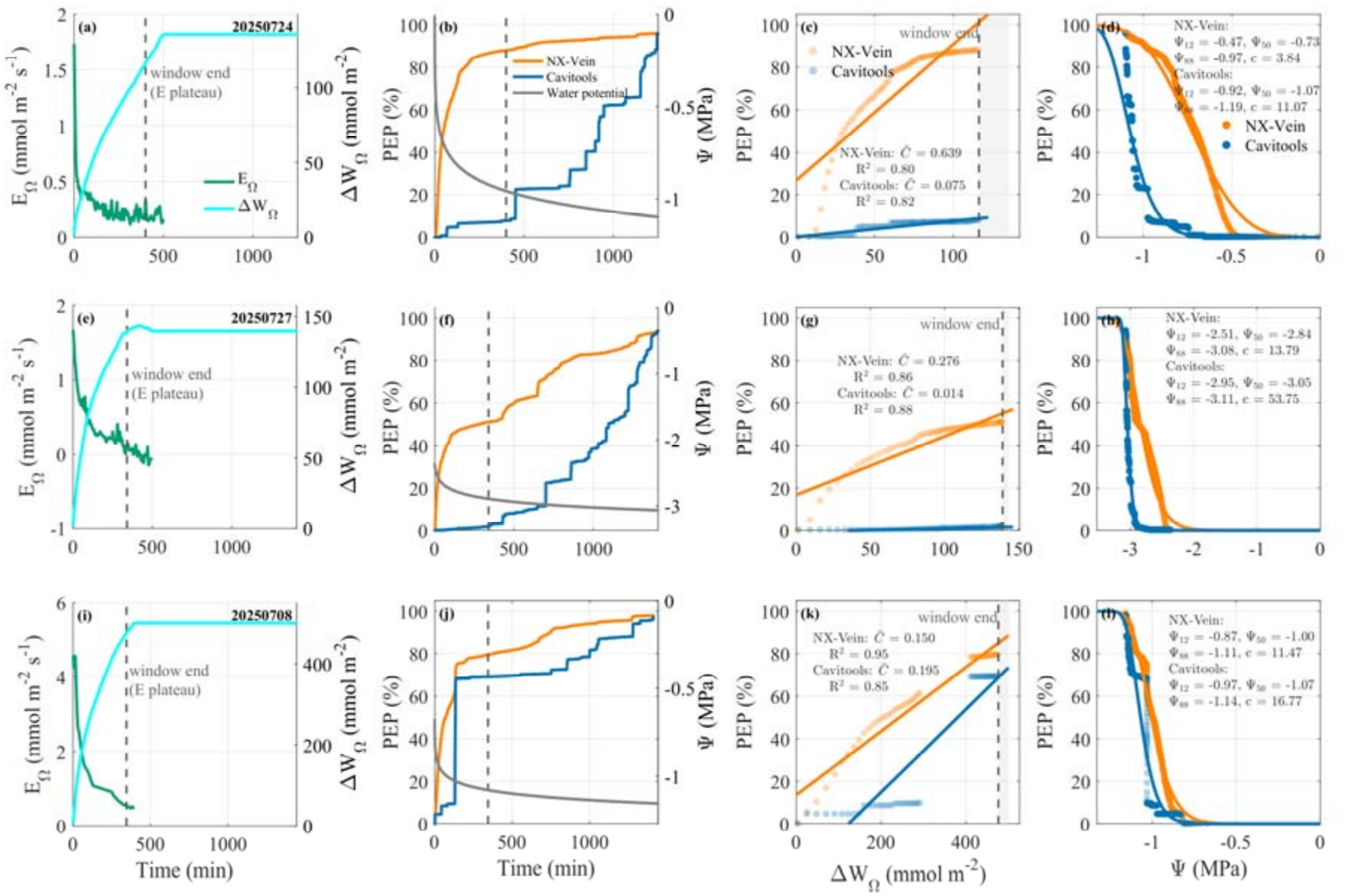
Dual-algorithm comparison of optical embolism detection on three representative dehydration runs (2025 batch). Rows are ordered by decreasing NewXylem coupling strength 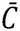 (high → intermediate → low): (a–d) 2025-07-24 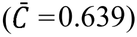; (e–h) 2025-07-27 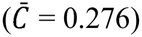; (i–l) 2025-07-08 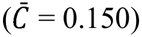. One sapling per run; (a, e, i) Transpiration rate *E*_Ω_ (green, left axis) and cumulative water loss Δ*W*_Ω_ (cyan solid, right axis) versus time since chamber closure. The vertical dashed line marks the end of the analysis window (E plateau), to which the coupling fit is restricted. (b, f, j) Optically measured embolism percentage (PEP, %) versus time for NewXylem (orange) and Cavitools (blue; *k*-normalized), with leaf water potential *Ψ* (grey solid, right axis) measured synchronously. Note the earlier rise of the NewXylem curve in all three runs. (c, g, k) PEP versus Δ*W*_Ω_ over the full record; grey shading denotes the dehydration window used for fitting. Annotated values give the coupling coefficient 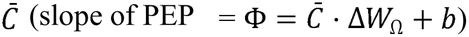 and the coefficient of determination R^2^ for each pipeline. The near-zero 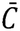 of Cavitools indicates failure to register early embolism against water loss. (d, h, l) Vulnerability curves: PEP plotted against leaf water potential *Ψ* (MPa; negative values, 0 at right). Symbols are 10-s interval measurements; solid lines are Weibull fits. Annotated values are *Ψ*_*PEP*,12_/*Ψ*_*PEP*,50_/*Ψ*_*PEP*,88_ and the Weibull shape parameter c. Cavitools curves are artefactually steep (large c) because early embolism is missed.

Brightening events (pixels newly brighter than the hydrated reference frame) were recorded in all samples of both batches (18/18 in 2025; 11/11 in 2026), but were small in magnitude: the per-frame peak of the brightening proportion had a median of 1.66% of vein pixels in 2025 (IQR 1.52–2.24%) and 1.11% in 2026 (IQR 0.75–1.61%; Table S4). Full reversal above the reference frame was rarer still (median per-frame proportion 0.14% across all samples; Fig. S1). These events are therefore common but subordinate: they did not reverse the net embolism trajectory in any sample.

### 3.3 Coupling coefficient 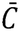: hydraulic coupling strength of NewXylem is about 5 times that of Cavitools

Both pipelines report cumulative darkening proportions that are non-decreasing by construction (unidirectional in Cavitools; first-occurrence in NewXylem): neither decrements its embolized-pixel count upon re-brightening (Fig. S1). The two PEP time series are therefore bookkeeping-matched, and their divergence isolates the detection front-end—adaptive, state-referenced thresholds in NewXylem versus a fixed increment gate with median smoothing in Cavitools—rather than any difference in metric convention (Fig. 1).

In the 2025 main-analysis batch (n = 18), the median 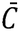 for NewXylem (Vein layer) was 0.275 (IQR 0.161–0.364), while for Cavitools it was 0.0545 (IQR 0.0102–0.1012); the paired Wilcoxon test showed NewXylem significantly higher than Cavitools (p < 0.0001), approximately 5.0 times that of Cavitools (Table 1; Fig. 2a). Cavitools 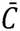 values fluctuated widely across dates (range 0.0009–0.1947), whereas NewXylem 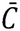 exceeded Cavitools 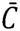 in 17 of 18 samples (range 0.089–0.998; Fig. 2a). Between-batch heterogeneity of 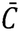 (Mann–Whitney test) and all analyses of the supplementary 2026 batch are reported in Notes S1, Sections 10.2 and 10.6; the distribution of the coupling coefficient across all 29 paired runs is shown in Fig. 2b, and per-run dual-algorithm analyses for the remaining 26 measurement runs are given in Fig. S5–S30.

**Table 1.**
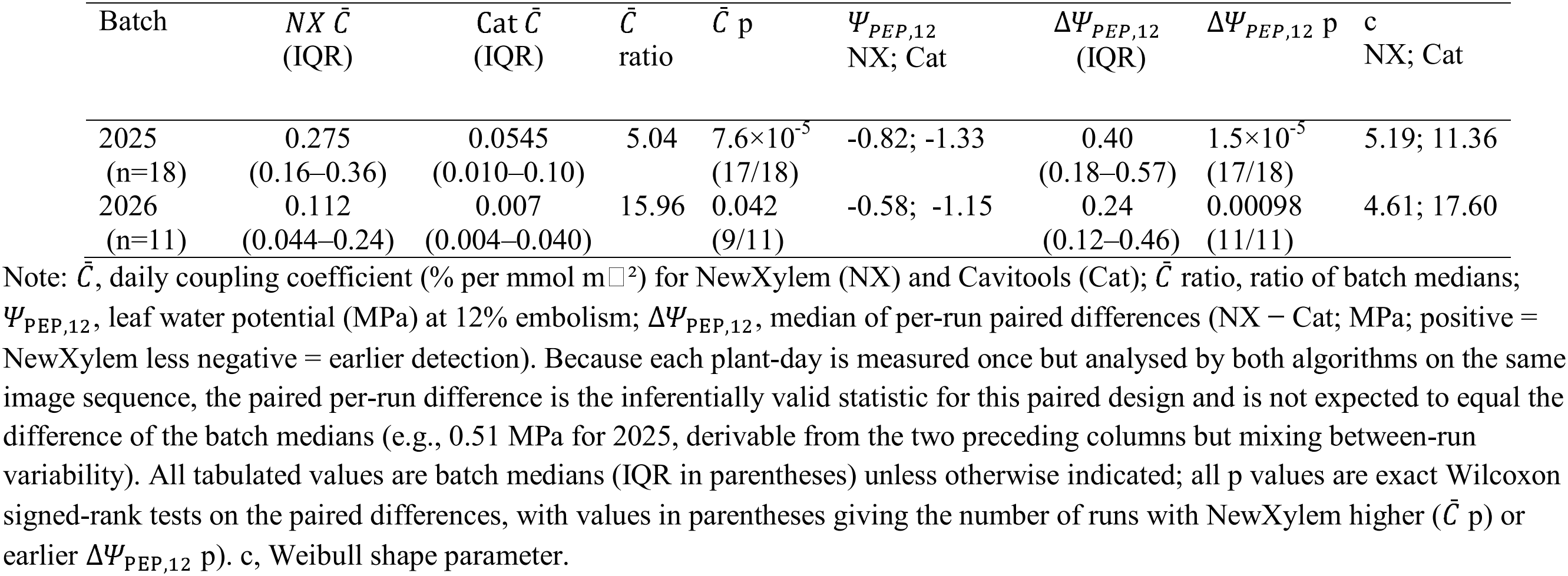
Dual-algorithm comparison of coupling strength and early-segment vulnerability by measurement batch.

**Fig. 2.**
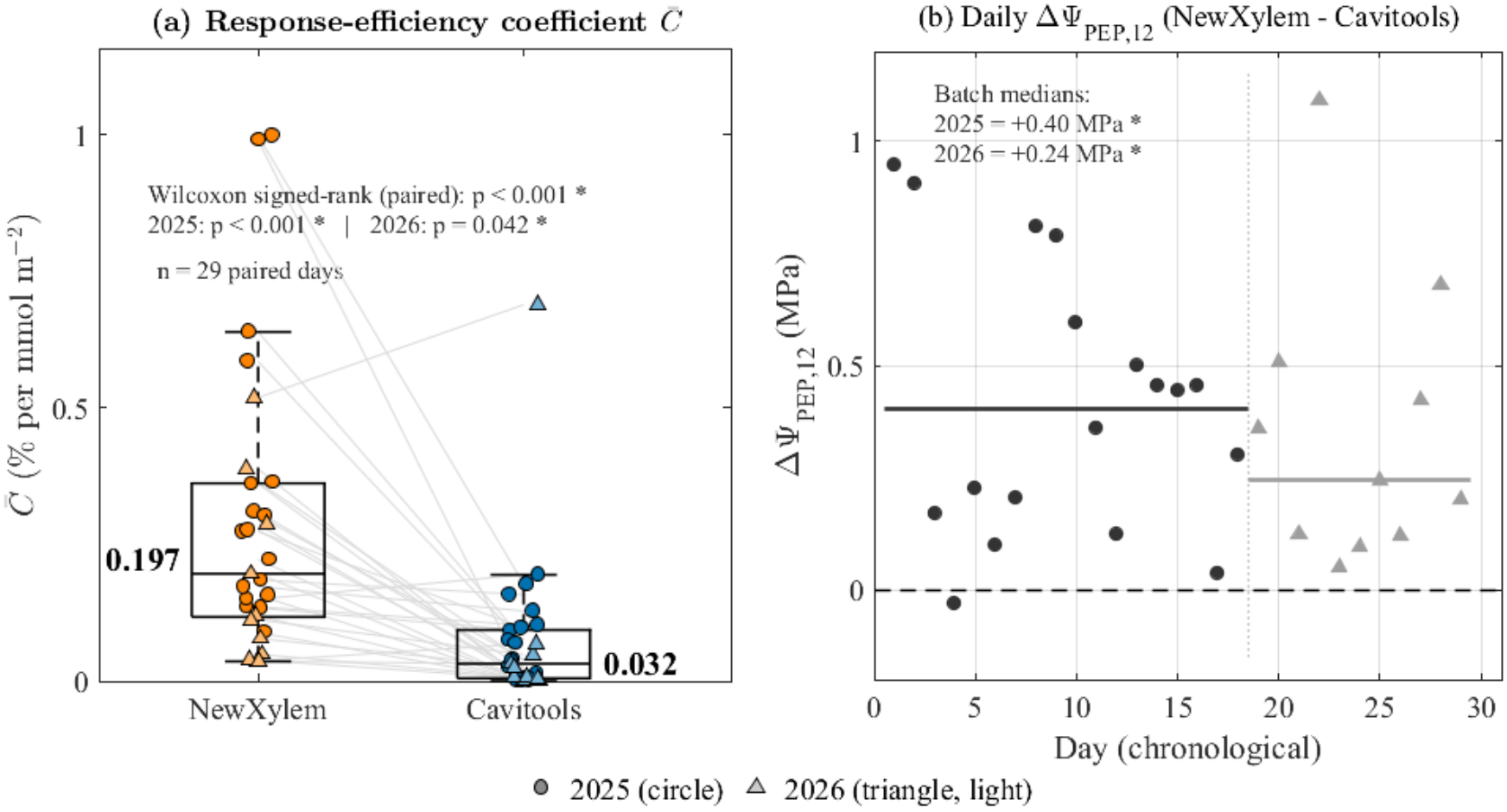
Cross-algorithm distribution of the response-efficiency coefficient and the early-segment bias across all 29 paired measurement runs. (a) Response-efficiency coefficient 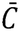 (% per mmol m^-2^) for NewXylem (Vein layer) and Cavitools. Boxes: median, IQR and 1.5×IQR whiskers; dots: plant-runs (circles 2025 batch, triangles 2026 batch); thin grey lines link paired runs. Annotated statistics: Wilcoxon signed-rank test (pooled p < 0.001; 2025 batch p < 0.001; 2026 batch p = 0.042); medians 0.197 (NewXylem) vs 0.032 (Cavitools). (b) Daily paired difference in early-segment vulnerability, Δ*Ψ*_*PEP*,12_ (NewXylem − Cavitools; positive = earlier detection by NewXylem), in chronological order. Circles: 2025 batch; triangles: 2026 batch; heavy horizontal lines mark batch medians (+0.40 and +0.24 MPa; both p < 0.001); the dotted vertical line separates the batches.

While the absolute 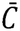 values differed between batches, the within-batch ranking remained strictly consistent (NewXylem > Cavitools). Notably, NewXylem showed a significant batch effect (exact Mann–Whitney p = 0.02), whereas Cavitools did not (p = 0.11; Fig. S2). This apparent paradox is fully explained by their distinct variance structures and Cavitools’ early-embolism detection blindness (see Notes S1, Section 10.6 for detailed analysis).

### 3.4 Robustness analysis: flux-artefact exclusion

In the post-plateau segment where *E*_Ω_ fell to residual levels (t > window end point), we linearly detrended Φ(*t*) and *E*_Ω_ (*t*) and computed the Pearson correlation of the residual series (Section 2.4.4). Four runs were excluded because of insufficient post-plateau data points, leaving 25 valid samples (15 in 2025, 10 in 2026). The residual correlations were weak overall (median r = 0.147, IQR −0.429–0.413) and batch-dependent: in the 2025 main-analysis batch (5-min sampling) eight of 15 samples were decoupled (median r = −0.09; Table S5), whereas in the 2026 batch (1-min sampling, far larger post-plateau n) nine of ten samples reached significance (median r = 0.341, two negative, seven positive). Pooling both batches, nine of 25 samples (36%) were decoupled (p ≥ 0.05) and the 16 significant cases were directionally mixed (seven negative, nine positive), with no systematic positive coupling. Among the eight samples that satisfied the E-plateau stability criterion (CV < 10%), five were decoupled, and the three significant cases were directionally mixed (one negative, two positive). This absence of systematic positive residual coupling does not support the artefact interpretation that “the optical signal follows flux”; the significant cases, confined to mixed directions and mostly to the high-resolution 2026 records, are equally consistent with weak genuine hydraulic coupling that this test cannot fully distinguish from artefact (see limitation iv). Per-run residual statistics are tabulated in Notes S1, Section 10.5 (Table S5).

### 3.5 Time-lag analysis

Time-lag analysis serves as an auxiliary diagnostic of algorithm response timing; we report results for the 18 samples of the main batch (2025) below (refined estimates from the supplementary 2026 batch, 1-min sampling, are given in Notes S1, Section 10.7); the pooled distribution of time lags across batches is shown in Fig. S3.

On a unified time, grid within the validation window, the cross-correlation between *E*_Ω_ and (100 − Φ ) was computed (Section 2.4.5; Δ*t* > 0 defined as the decline in optically patent proportion lagging behind *E*_Ω_). For the 18 samples, the median Δ*t* was −10.0 min (IQR −24.3–38.0 min), with peak correlation *r*_max_ median of 0.988. Δ*t* was predominantly negative: the decline in optically patent tissue proportion preceded the decline in transpiration by about 10 min—the response of air-seeding to water-potential decline is dominated by threshold accumulation (Section 2.4.5, level ii), and embolism occurs before or simultaneously with the decline in transpiration, rather than lagging behind it (the pressure-wave propagation lag is negligible, not inconsistent with this). This timing is consistent with the inferential-closure observation from the supplementary 2026 batch (Notes S1, Section 10.4): at the *g*_s_-determined closure point, NewXylem had already detected substantial embolism. Note that the 5-min sampling of the 2025 batch limits Δ*t* resolution (10 min corresponds to only 2 sampling intervals). This time-lag analysis is an auxiliary diagnostic of signal source, not a formal test of temporal coupling.

### 3.6 Vulnerability curves: NewXylem advances embolism detection by about 0.40 MPa

Weibull fitting based on synchronized water potentials from the 2025 main-analysis batch (n = 18) showed that the difference between the two algorithms was concentrated in the early segment of the curve: *Ψ*_*PEP*,12_ was −0.82 MPa (NewXylem median) vs. −1.33 MPa (Cavitools), with a median paired per-run difference of +0.40 MPa (IQR 0.18 to 0.57; exact p = 1.5 × 10□ □, 17/18 runs; Fig. 3a); *Ψ*_*PEP*,50_ was −1.19 vs. −1.48 MPa (exact p = 7.6 × 10□ □, 18/18 runs; Fig. 3b); *Ψ*_*PEP*,88_ was −1.56 vs. −1.71 MPa (exact p = 7.6 × 10□ □, 18/18 runs; Fig. 3c), the late-segment difference remaining small. Vulnerability-curve parameters of the supplementary 2026 batch, including the Weibull-extrapolation caveat for low-k samples (20260611 and 20260615), are reported in Notes S1, Section 10.3. The paired cross-algorithm comparison of the four fitted parameters across all 29 plant-runs is shown in Fig. 3.

**Fig. 3.**
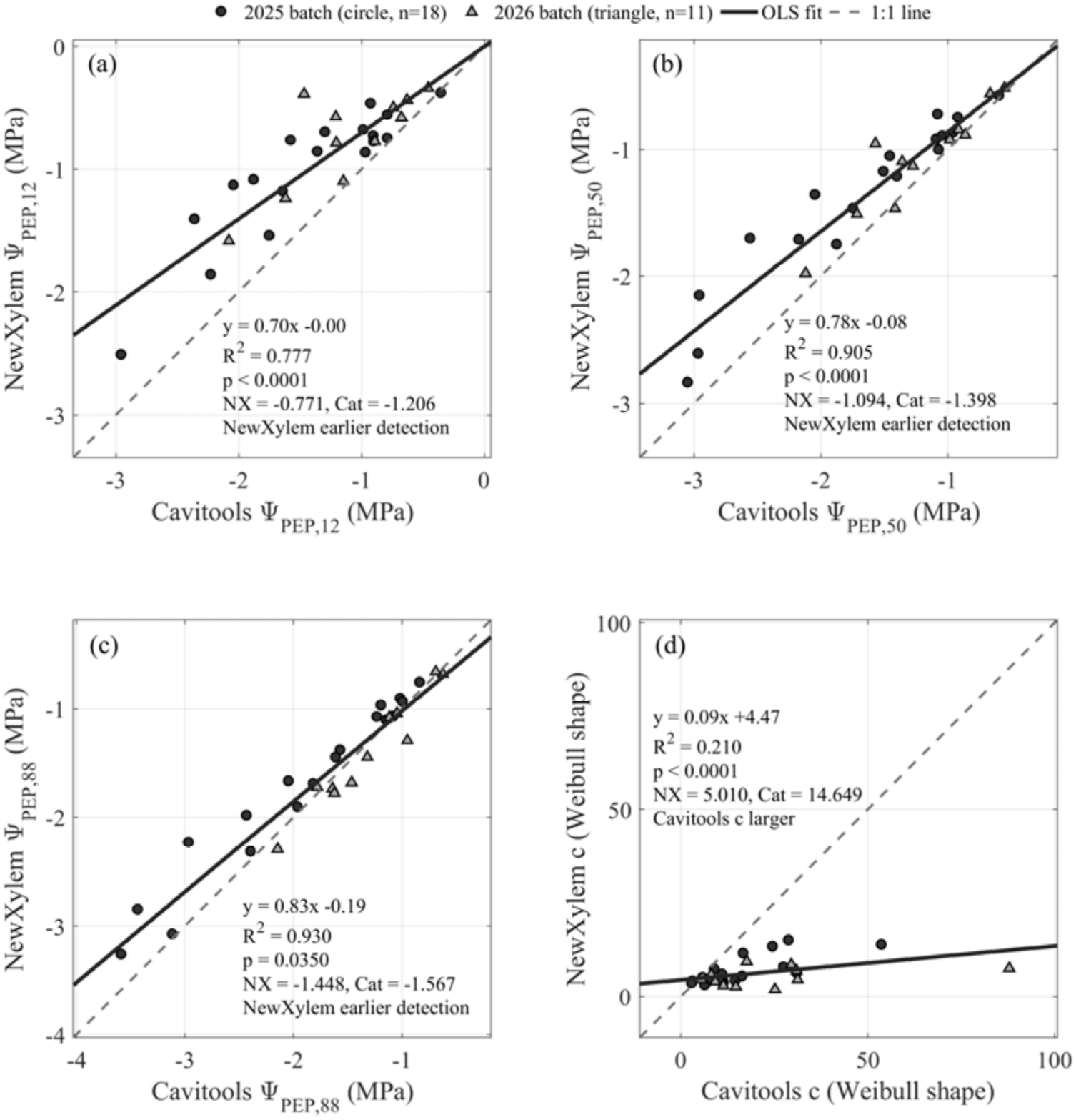
Cross-algorithm comparison of Weibull vulnerability parameters fitted to the same 29 daily datasets (NewXylem Vein layer). (a) *Ψ*_*PEP*,12_; (b) *Ψ*_*PEP*,50_; (c) *Ψ*_*PEP*,88_; (d) Weibull shape parameter c. The dashed line marks the 1:1 relationship; the solid line is the ordinary least-squares fit constrained through the plotted domain. Statistics in each panel give the median paired difference, the Wilcoxon signed-rank P value, and the number of runs falling on the same side of the 1:1 line. Points below the 1:1 line in (a–c) indicate more negative embolism-onset potentials for Cavitools (i.e., later apparent onset); points above the line in (d) reflect artefactually steep Cavitools vulnerability curves caused by missed early embolism. All four comparisons are also tabulated in Table S3.

Two supplementary analyses based on the 2026 batch—inferential closure (embolism level at the *g*_s_-determined stomatal-closure point) and energy-balance diagnostics of the Δ*W*_Ω_ estimation (Fig. S4)—are reported in Notes S1, Sections 10.4 and 10.5, respectively; they serve the supplementary roles defined in Section 2.1 and are not included in the main-text statistics.

### 3.7 Leaf water potential declined non-uniformly, and stem-axis remapping inflates vulnerability parameters

Because water potential declines at different rates across organs, we remapped the same PEP record onto two synthetic stem-*Ψ* constructs to quantify the resulting ambiguity. Leaf water potential declined non-uniformly over time in all 29 plant-runs (fastest at the beginning of each run and progressively slower; the two stem-*Ψ* constructs declined linearly by design). Remapping the same PEP record onto the stem axes shifted the vulnerability curves relative to the measured leaf axis (Fig. 4d–f). Under Scheme A, *Ψ* _*PEP*,50_ shifted toward zero in all 29 plant-runs (median +0.16 MPa, range +0.03 to +0.52) and *Ψ* _*PEP*,12_ shifted toward zero in 27 of 29 (median +0.18 MPa, range −0.21 to +0.52; Fig. 4g, h). Under Scheme B, *Ψ* _*PEP*,12_ shifted in the opposite direction (median −0.11 MPa), whereas *Ψ* _PEP,50_ was directionally split (16 of 29 toward zero, median +0.00 MPa; range −0.08 to +0.31; Fig. 4i). The direction of the shifts was consistent between the 2025 and 2026 batches; the remaining 26 plant-runs are shown in Fig. S31–S35 and Table S6.

**Fig. 4.**
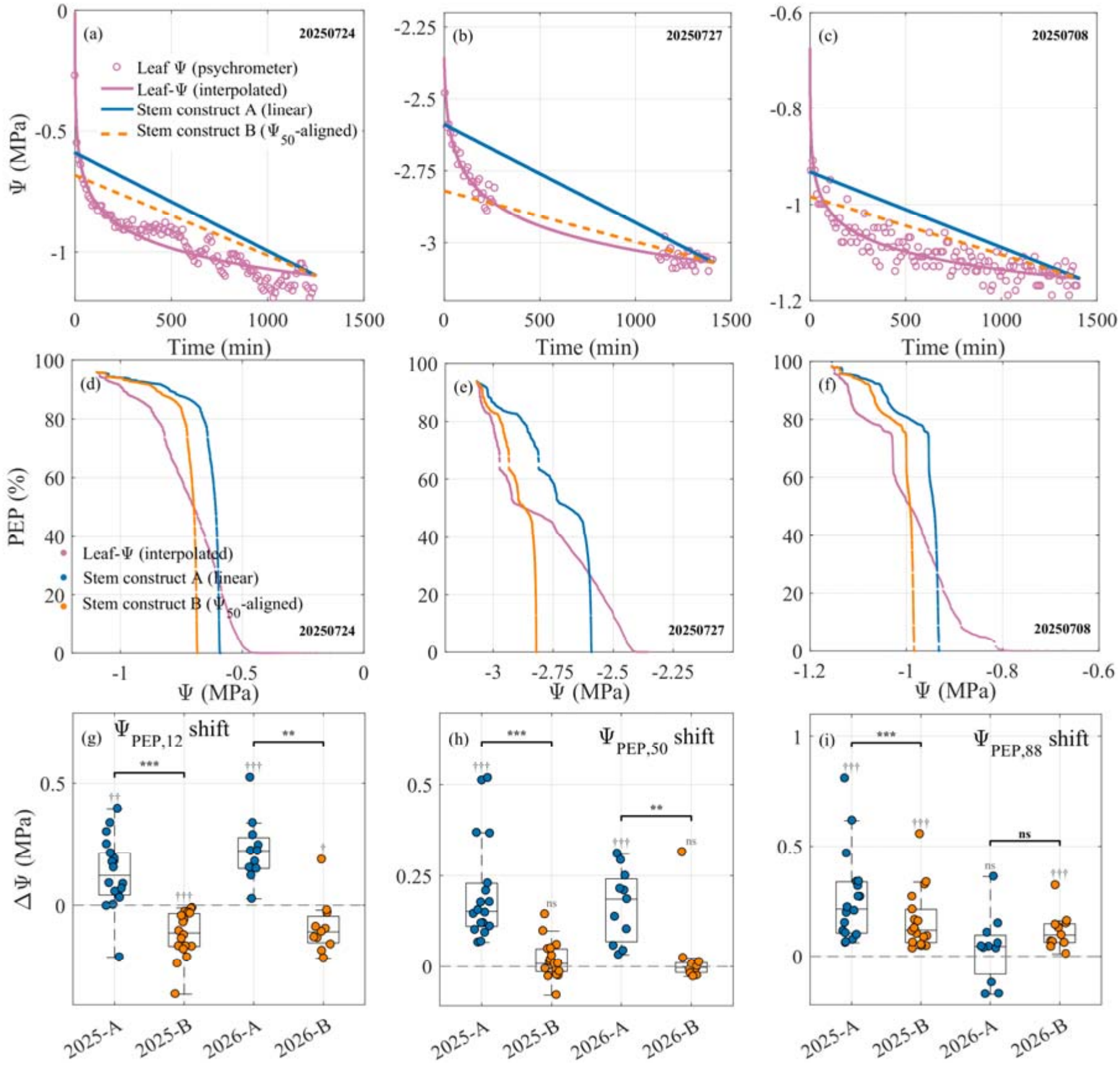
Organ-mismatch simulation: remapping leaf-axis vulnerability curves onto linear stem-*Ψ* constructs. (a–c) Time courses of measured leaf water potential (pink dots; exponential fit, solid line) and the two stem-*Ψ* constructs for three representative plant-runs, ordered by decreasing coupling strength as in Fig. 1 (2025-07-24; 2025-07-27; 2025-07-08): Scheme A (blue solid, linear decline from initial to final *Ψ*) and Scheme B (orange dashed, linear through the PEP = 50% point and the tail). (d–f) The same PEP(t) plotted against the measured leaf-*Ψ* axis and against the two stem axes; curves shift toward zero (less negative) under Scheme A and flatten under Scheme B. (g–i) Distribution of the organ-mismatch shifts 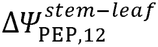 (g), 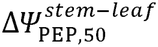 (h) and 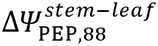 (i) shifts across all 29 plant-runs (2025 batch, Scheme A; 2025 batch, Scheme B; 2026 batch, Scheme A; 2026 batch, Scheme B; boxes, medians and IQR; single dots, plant-runs). Stars on brackets: paired Wilcoxon signed-rank, Scheme A vs B within batch; daggers above boxes: one-sample Wilcoxon of each group vs 0; ns P ≥ 0.05, one to four symbols denote P < 0.05/0.01/0.001/0.0001. All *Ψ* axes carry negative values with 0 at the right. The three-representative plant-runs are shown here; the remaining 26 plant-runs are given in Supplementary Fig. S31–S35.

## 4 Discussion

This study makes three contributions. First, it provides physical conservation as a method-internal validation step for OV algorithms that is independent of any external reference method. Second, it shows that both pipelines pass this screen yet differ sharply in coupling strength—in the 2025 batch, NewXylem’s 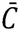 is 5.0 times that of Cavitools, with *Ψ* _*PEP*,12_ advanced by ∼0.40 MPa; the 2026 batch shows a 16-fold difference and +0.24 MPa—a contrast of response efficiency, not pass versus fail. Third, its re-positions OV from a “PLC surrogate” to a direct live-observation window on xylem hydraulic dynamics.

### 4.1. From pixel darkness to physical conservation: a paradigm supplement for optical-vulnerability validation

Optical vulnerability (OV) has been repeatedly compared with excised hydraulic, centrifuge and pneumatic methods, with seemingly contradictory results: OV curves are steeper than centrifuge curves (Venturas *et al*., 2019; Gauthey *et al*., 2020; Feng *et al*., 2023) and μCT and hydraulic estimates of embolism are quantitatively incommensurable (Pratt *et al*., 2020). These contradictions have usually been attributed to technical unreliability or anatomy-dependent biases, leaving bench-dehydration PLC as the implicit “reference method”. The geometric framework removes that anchor (Box 1; full boundary-condition matrix in Xie *et al*., 2026): When two methods satisfy the stated boundary conditions and impose opposite-sign biases on a shared latent function, their fitted curves are expected to intersect; a near-midpoint intersection additionally requires approximately balanced opposing bias contributions and is not an algebraic necessity. Such an intersection therefore does not establish convergence on biological truth.

Traditional validation strategies fare no better: numerical fitting against excised hydraulic methods silently assumes zero bias in the reference (Brodribb *et al*., 2016; Brodribb *et al*., 2017)—the very assumption the geometric framework withdraws—or rests on the visual plausibility of the images themselves (Giese *et al*., 2024). Guan *et al*. (2021) showed that the pneumatic method detects early gas release systematically before the OV pixel response, and the increment-gated detection architecture of Cavitools (Giese *et al*., 2024) supplies a mechanistic basis for this blind spot. This paper implements a third class of evidence: physical-conservation screening. In a closed system with root supply cut off, the rate of leaf water change strictly equals negative transpiration (Nobel, 2009), so cumulative water loss becomes an observable driver independent of physiological assumptions. Combined with air seeding (Sperry & Tyree, 1988) and the saturating kinetics of vulnerability curves (Pammenter & Van der Willigen, 1998). For the cumulative first-event optical metrics analyzed here, PEP is non-decreasing by construction; the discriminating test is its positive coupling with cumulative water loss. The screen requires neither simultaneity with instantaneous transpiration (the Weibull inflection and time-lag effects make them inherently asynchronous) nor numerical equivalence with PLC; it tests whether the reported cumulative optical record is physically consistent with cumulative water loss.

Across all 29 samples, Φ was non-decreasing throughout the validation windows; because first-occurrence accounting makes monotonicity structural (Section 2.2), this check is not by itself evidential—the discriminating evidence is 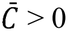. The framework’s value is falsifiability: an algorithm uncoupled from, or anticorrelated with, Δ*W*_Ω_ is screened out. Box 1 deconstructs cross-method inter-calibration at the level of inference and Box 2 supplies the empirical self-consistency threshold; together they form a two-layer validation system.

Xie *et al*. (2026) identifies a second, coexisting algorithmic limitation: traditional pipelines are unidirectional—they record darkening (embolism formation) but not brightening—and therefore measure cumulative embolism events rather than net embolism state. NewXylem implements bidirectional detection: re-brightening events are recorded in a separate diagnostic channel, while Φ itself is a cumulative first-event measure that is non-decreasing by construction (Section 2.2); Cavitools, by contrast, accumulates darkening events only. The two limitations coexist throughout dehydration, and their balance shifts with stage: increment-gate exclusion dominates at low Δ*W*_Ω_ (net underestimation, PEP artificially ≈0), whereas ignored brightening dominates at high Δ*W*_Ω_ (net overestimation relative to net state);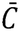, as an apparent slope, integrates both effects. In the present experiments we cannot independently quantify the contribution of brightening to Cavitools’ trajectory: the unidirectional dehydration protocol (uprooted plants, monotonic dehydration) does not favour large-scale conduit refilling (Knipfer *et al*., 2016; Knipfer *et al*., 2017), and a near-zero net lateral flux does not imply zero local refilling, because refilling is a local process that can occur even when net water exchange is zero (Xie *et al*., 2026; Notes S1, Eq. S3). The late-stage convergence between the pipelines (*Ψ* _*PEP*,88_ difference = +0.05 MPa) is consistent with refilling remaining small, though it does not prove it.

Our data supply the first direct observational content for this second limitation. Frame-by-frame records registered brightening events in all samples of both batches (18/18 in 2025; 11/11 in 2026), with per-frame peaks of 1.66% (median; IQR 1.52–2.24%) and 1.11% (IQR 0.75–1.61%) of vein pixels, respectively (Table S4); full reversal above the hydrated reference frame remained rare (median 0.14%; Section 2.2). These events are optically expected: the darkening signal carries a reversible, turgor-related component that recovers upon local rehydration, while darkening remains permanent in regions close to cavitation events (Brodribb *et al*., 2016, 2021; Xie *et al*., 2026, Sections 2.5.4–2.5.5). The brightening events in our records therefore represent, at minimum, recovery of this reversible component, and possibly conduit refilling where the local water balance permits. A unidirectional pipeline is blind to this entire class of dynamics by construction.

Crucially, the frequent occurrence of brightening events does not weaken the attribution of Cavitools’ early deficit to the first limitation. The directional bound is unaffected: because a unidirectional pipeline outputs the cumulative maximum of the net trajectory, ignored brightening can only bias it toward higher, never lower, PEP—and can therefore only inflate, never deflate, its apparent 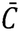. The observed gap places Cavitools far below NewXylem and cannot be generated by any re-brightening process; it must reflect missed detection events. What the bidirectional records add is the demonstration that the second limitation is not hypothetical in PLCM data: the reversible optical component is present, quantifiable, and entirely invisible to traditional pipelines. In experiments with rewatering or fluctuating water potential, where conduit refilling becomes physiologically significant (Gleason *et al*., 2017; Schenk *et al*., 2021), NewXylem’s bidirectional detection would provide a critical advantage that Cavitools lacks.

The validation framework is a four-rung ladder of increasing discriminating power (Box 2). Monotonic non-decrease is a shared property of all cumulative embolism measures—bench-top dehydration, centrifugation, air-injection, micro-computed tomography (μCT), the pneumatic method, and optical pipelines alike accumulate embolism over progressive dehydration and are non-decreasing by construction—so monotonicity alone cannot discriminate among methods; it is the weakest rung (rung ii), excluding directional errors only. The discriminating rungs are geometric and quantitative: (i) spatial-temporal matching of the embolism measurement and gas exchange within one control volume, which no excised or slow method can achieve with in vivo function at the same site; (iii) a positive coupling 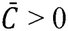 to cumulative water loss, which excludes signals not driven by dehydration; and (iv) the magnitude of C□, which quantifies response efficiency and exposes detection blind spots. The pipeline comparison in this study is bookkeeping-matched, so their divergence isolates the detection front-end rather than any difference in metric convention. Within this ladder, Cavitools couples significantly but weakly to cumulative water loss (median 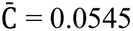 in 2025 and 0.007 in 2026; one-sample Wilcoxon signed-rank test, exact: 2025 n = 18, p = 7.63 × 10^-6^; 2026 n = 11, p = 9.77 × 10^-4^; all daily values positive in both pipelines), 5.0-fold (2025) and 16-fold (2026) below NewXylem (median 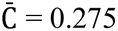 and 0.112): a deficit at rung (iv), response efficiency, not at rung (iii), coupling presence, confirming that this divergence reflects a fundamental difference in detection sensitivity rather than a statistical artifact.

### 4.2 Quantitative confirmation of the detection blind spot

As detailed in Wang *et al*. (2026), the fixed increment gate of traditional OV software (Cavitools; Giese et al., 2024) systematically delays the registration of early small-area embolism events in fine veins. This delay has a physical basis: air entry begins at nanoscale pore constrictions in intervessel pit membranes (Kaack et al., 2021), so the earliest embolism events initially occupy minute conduit volumes and darken slowly— precisely the events whose per-interval increment falls below a fixed gate. The earlier gas discharge detected by the pneumatic method (Guan et al., 2021; Section 4.1) provides independent evidence that early embolism events escape detection by traditional OV pipelines—that is, direct physical evidence for the detection blind spot. Based on the 2025 main-analysis batch (n = 18), this paper provides a quantitative measure of the functional consequences of this blind spot: under the same field of view and same time series, Cavitools 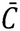 is only about 1/5 that of NewXylem (0.0545 vs. 0.275), and *Ψ* _*PEP*,12_ is delayed by +0.40 MPa (median paired per-run difference). Two prerequisites of this framework are verified in Wang *et al*. (2026): early-embolism visibility in adjacent-frame pipelines depends on the sampling interval (up to ×295.6 in per-frame detected area, median ×18.1, across 20–120 s re-extraction), and the near-stationary vein network required by fixed-initial-frame state measurement holds under the PLCM clamping (sustained displacement ≤ 0.2 px).

The blind spot is not just “missing pixels”; it causes the apparent strength of embolism–water-loss coupling to be underestimated by about 80%—shifting the early segment of the vulnerability curve toward more negative water potentials. This finding is consistent with the report of Feng *et al*. (2023): the OV curve slope (−60.32 %/MPa) was about 2–3 times that of the centrifuge method (−18.83 %/MPa), and the steep morphology of OV is consistent with the systematic difference between the concentrated compression of early events (Cavitools-type) and the gradual release of early events (NewXylem-type). The difference at *Ψ*_PEP,88_ is an order of magnitude smaller (median paired +0.14 MPa, p < 0.001, carried by the 2025 batch; non-significant and directionally mixed in 2026), and the impact of the blind spot narrows as embolism develops—”early-segment sensitive, late-segment near-convergent” is self-consistent with the increment-gate origin: events past the gate are no longer size-limited.

Together, the two limitations expose traditional OV pipelines to a false chronology: embolism appears to begin only after stomatal closure (Hochberg *et al*., 2017; Cardoso *et al*., 2019; Creek *et al*., 2019; Corso *et al*., 2020; Allen *et al*., 2025), because increment-gated detection suppresses early signals while unidirectional recording distorts the late segment (Xie *et al*., 2026). Our data provide a direct empirical instance: at the *g*_s_-determined stomatal-closure point of the supplementary 2026 batch, Cavitools still read 0% embolism in individual samples, whereas NewXylem had already recorded substantial embolism (median 63.0% vs. 22.0%; Notes S1, Section 10.4). Bidirectional detection is therefore not an incremental software refinement but a prerequisite for any chronology claim.

An alternative interpretation of early optical darkening must nevertheless be acknowledged: optical changes in the vein–bundle sheath complex caused by reversible pore or cell-scale constriction, rather than true embolism. The conservation screen cannot by itself exclude this possibility, because any monotonic optical change coupled to water loss would satisfy the monotonicity criterion. Two considerations, however, bound its plausibility here. First, the NewXylem–Cavitools comparison is performed on identical images, so the 5.0-fold contrast in 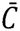 isolates detection logic rather than optical physics. Second, pore constriction is rapidly reversible upon rehydration whereas embolised conduits persist; bidirectional validation during rehydration—now feasible with the PLCM same-site design—offers a direct discriminator, and is pursued in Wang *et al*. (2026).

It is worth emphasizing that a low 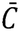 does not mean the algorithm cannot detect embolism by the end of dehydration—for example, on the typical 2025 date 20250703, Cavitools had a local 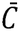 value of 0.1775 and PEP of approximately 28% at the end of the validation window (*E*_Ω_ plateau) with Δ*W*_Ω_ ≈ 160 mmol·m^−2^, consistent with the relationship 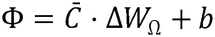. The real problem is not “whether it can measure the final value”, but “the cumulative water loss required to reach that final value”: NewXylem reaches 25–30% at Δ*W*_Ω_ ≈ 100, while Cavitools under the same Δ*W*_Ω_ is typically only 5–10%. The 5.0-fold difference in 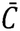 reflects that Cavitools is extremely sluggish in responding to cumulative water loss early in dehydration (small Δ*W*_Ω_), with its embolism signal concentrated and compressed into the late dehydration stage (a few large events). This is the quantitative essence of the “detection blind spot”—not “failure to detect by the end of dehydration”, but “failure to detect early”. Likewise, the lack of a significant batch effect in Cavitools is not evidence of robustness—the same insensitivity plateau flattens its response across batches as it does within a run (Notes S1, Section 10.6).

### 4.3 Organ mismatch: a physical source of early-segment divergence

The detection blind spot identified above is algorithmic in origin; an independent physical source of early-segment divergence lies in how the water-potential axis is constructed. Sustained water flux requires a water-potential gradient, so a transpiring leaf cannot generally be assumed to be in water-potential equilibrium with the stem that supplies it. Published OV studies have sometimes constructed the *Ψ* axis from a tissue other than the imaged one—for example, by using stem psychrometry while imaging other organs, or by estimating stem xylem pressure from bagged leaves (Rodriguez-Dominguez *et al*., 2018; Venturas *et al*., 2019). This cross-organ approximation is most defensible when transpiration is strongly suppressed and sufficient equilibration time has been allowed, rather than on the basis of stomatal closure alone (Rodriguez-Dominguez *et al*., 2022). Moreover, the relative timing of embolism and stomatal closure is species- and context-dependent: embolism activity preceded complete stomatal closure in the present study, whereas the opposite sequence has been reported in grapevine (Hochberg et al., 2017). Direct comparisons have also shown that pressure-chamber and stem-psychrometer values can diverge after stem cavitation has begun, consistent with developing hydraulic disconnection (Brodribb et al., 2017).

Optical dendrometry provides a continuous proxy for water potential, but it does not eliminate the need for independent calibration. The mapping from tissue dimensions to water potential can depend on tissue type, growth and hydration state (Bourbia & Brodribb, 2023; Bourbia *et al*., 2023; Bourbia *et al*., 2025). Under controlled laboratory drying of *Eucalyptus crebra*, branch diameter closely tracked stem-psychrometer water potential once the growth signal had disappeared, illustrating both the utility and the conditionality of this approach (Harrison Day *et al*., 2026). High-frequency proxy sampling therefore does not, by itself, provide equally well-constrained high-frequency water-potential measurements. The present conservation test requires no such proxy-to-potential mapping, because both PEP and Δ*W*_Ω_ are derived from the imaged leaf’s own water-mass balance.

Three implications follow. First, part of the optical–hydraulic divergence in the early segment could have a non-algorithmic source. The median Scheme-A shift of *Ψ*_PEP,12_ was approximately two fifths of the NewXylem–Cavitools difference observed here, indicating that a plausible leaf–stem mismatch could mimic delayed early-embolism detection even if the detection algorithms themselves were identical. Second, cross-method agreement at *Ψ*_PEP,50_ is not, by itself, sufficient evidence of equivalence. In these simulations, organ mismatch shifted apparent *Ψ*_PEP,50_ by up to approximately 0.5 MPa; when the mismatch varies with hydration state, midpoint alignment can also redistribute the discrepancy into the curve slope. Third, the different *Ψ*-axis designs are not equivalent. Our opposite-leaf, same-chamber design avoids leaf–stem mismatch but retains an unquantified leaf-to-leaf residual. Same-leaf measurements, where technically feasible, would further reduce this uncertainty. The stem-*Ψ* constructs presented here are therefore bracketing simulations, not direct measurements; simultaneous stem- and leaf-water-potential recording would directly constrain the leaf–stem gradient rather than relying solely on these simulations.

### 4.4 Limitations

Three limitations qualify these conclusions. (i) Bidirectional detection was exercised: all 18 samples of the main batch registered brightening events (Fig. S1; Table S4), but monotonic dehydration confined brightening to sub-window scales; dedicated dehydration–rehydration experiments are required to quantify brightening dynamics and discriminate conduit refilling from turgor recovery. (ii) The main statistics derive from a single species and a single PLCM field of view; given that method-to-method bias varies with anatomy (Li *et al*., 2008), systematic quantification across species is beyond the scope of this paper and constitutes a direct extension of the framework. (iii) Normalization uses the NewXylem vein-layer end-of-sequence PEP as the full-embolism benchmark, which may underestimate Cavitools’ 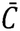 in incompletely dehydrated samples (all decisions were unchanged before and after normalization; Wang *et al*., 2026); low-k samples were excluded from late-segment parameter reporting (Notes S1, Section 10.3); and in the residual-correlation test (Section 3.4) the significant cases are directionally mixed and cannot be unambiguously attributed to weak genuine hydraulic coupling versus flux artefact.

## 5 Conclusion

Physical conservation provides a falsifiable, method-internal validation screen for OV that does not require an excised reference method. All 29 samples showed positive coupling with cumulative water loss; NewXylem’s coupling coefficient exceeded Cavitools’ by about fivefold in 2025 and sixteen-fold in 2026, and its Ψ_PEP,12_ was less negative by 0.40 MPa (2025) and 0.24 MPa (2026). Together, these results provide a reference-free test that separates algorithmic fidelity from artefact, not another curve comparison. Passing this screen is necessary, not sufficient: predictive skill and bidirectional dehydration–rehydration testing remain to be established, the latter now feasible with the PLCM same-site design.

## Acknowledgements

This research was funded by the National Natural Science Foundation of China (Nos. 32371662 and 42330503).

## Competing interests

None declared.

## Author contributions

JX conceived the study, designed the hardware and developed NewXylem; ZW analyzed the data and drafted the manuscript; HQ, LY, QW and SH conducted the experiments and collected the data; YL and JX revised the manuscript.

## Data and code availability

The curated datasets, MATLAB analysis code, processed image-derived caches, and documentation required to reproduce the figures, tables, and numerical results reported in the main text and Supplementary Information are archived on Figshare at https://doi.org/10.6084/m9.figshare.35306776. The reproduction package accompanying this preprint contains the processed image-derived measurements, gas-exchange and leaf-water-potential records, and Cavitools outputs for all 29 dehydration runs (18 in 2025 and 11 in 2026), together with the MATLAB R2016b analysis code. These materials are sufficient to reproduce Figs 1-4, Figs S1-S35, Table 1, and Tables S3-S6 without de novo pixel-level image processing. The NewXylem software releases comprise a compiled MATLAB Runtime executable, GNU Octave-compatible source code, and a Python implementation. All three implementations are available from the NewXylem website (https://newxylem.com/). The complete raw JPG image sequences (approximately 580 GB) are not deposited. De novo pixel-level reanalysis requires these image sequences, which are available from the corresponding author upon reasonable request.

## AI-use disclosure

The conceptual framework, core hypotheses, and experimental platform of this work originated from the authors’ own research program and predate any AI involvement. The NewXylem image-analysis platform continues the authors’ own software lineage, originally developed as GetPLC in 2021; its MATLAB implementation was completed in November 2024, together with the PLCM hardware, and a GNU Octave port followed in February 2025. The key hypotheses of this series—including the Ψ_50_-convergence / Ψ_12_-Ψ_88_-and-slope-divergence pattern across embolism-measurement methods, the spatial and physiological-state decoupling critique of optical-vulnerability studies, and the proposal that embolism estimates should be validated by their coupling with measured water flux and their predictive performance—were first formulated in the authors’ own Chinese-language research documents and manuscript drafts of 2025, which predate any AI involvement. AI assistance entered only at the stage of manuscript development, mathematical formalization, and code implementation. In preparing this manuscript, the authors used the AI assistant Kimi (Moonshot AI) for language polishing and for drafting descriptive text, mathematical derivations, and analysis code under the authors’ direction and repeated verification — including abstract wording, figure captions, and the supplementary topological proof. AI-assisted code work comprised data-processing and statistical-check scripts and figure-pipeline maintenance (including the sampling-rate sensitivity analysis), all independently re-run and verified by the authors against the archived raw data. For software, a Python implementation of the open-source image-analysis platform NewXylem was generated by the AI under the authors’ direction and verified against the authors’ own MATLAB and Octave reference implementations. All research ideas, experimental design, the design and fabrication of the portable leaf-chamber microscope (PLCM) hardware, data collection, figures, statistical decisions, and interpretations are the authors’ own work. All AI-assisted text and code were reviewed, substantially edited, and verified by the authors, who take full responsibility for the content, including every cited reference. No AI tool was used to generate the experimental data or images, and no AI tool was listed as an author.

## Boxes

### Box 1

**Geometric interpretation of *Ψ*_50_ convergence: sigmoidal intersection and information compression**

The field of hydraulic vulnerability has long relied on cross-method *Ψ*_50_ “convergence” as the anchor for technical validation. However, this expectation overlooks a structural feature of the fitting framework. The derivation below shows that, under the most relaxed conditions—even if two methods are applied to the same organ and the same tissue, differing only by known systematic biases—the intersection of their vulnerability curves is an algebraic necessity of the parameterization, not by itself evidence of biological correspondence.

Vulnerability curves (VCs) are typically described by sigmoidal functions (Weibull, Logistic, Gompertz, etc.) that represent the increase in percentage loss of conductivity (PLC) with decreasing leaf water potential (*Ψ)*. Let Φ denote the measured percentage loss (0–100%) at a given *Ψ*; Φ_*A*_(*Ψ*) and Φ_*B*_(*Ψ)* are the outputs of methods A and B. These represent measured percentage loss on a common scale for mathematical comparison; they do not assert biological equivalence between OV’s native output (PEP) and cavitron’s output (PLC). Since the sigmoidal mother function *S*(·) is strictly monotonic, its inverse *S*^−1^(·) exists. Applying S^−1^ to Φ (e.g., the log-log transformation *ln*[−*ln*(1 − Φ/100)] for Weibull) linearises the sigmoidal relationship.

For unified expression, we adopt an abstract form:

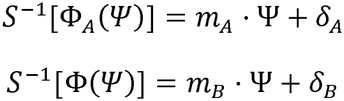

where *m*_*A*_ and *m*_*B*_ are relative slopes (shape parameters) and *δ*_*A*_ and *δ*_B_ are systematic bias terms.

In this parameterized space, the relationship between the two curves reduces to that between two lines. If *m*_*A*_≠ *m*_*B*_, the two lines are non-parallel in S^−1^ space and must have a unique intersection *Ψ* ^*^. At the intersection, the function values are equal, giving:

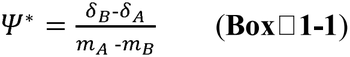

Under this parameterization, formula (Box 1-1) precisely describes the intersection position, showing that the location is determined entirely by the relative slopes and intercept biases between methods, independent of any underlying biological truth. The full physical interpretation of bias functions, the mid-point attraction corollary, the circularity of the practice, and the information compression effect are provided in Xie *et al*. (2026).

### Box 2

**Physical-conservation validation framework**

**Signal source: two observables, one hydraulic state**. The optical signal and the gas-exchange signal observe different phases of the same dehydration process. OV detects the optical signature of air–water interfaces as gas enters water-filled conduits (air-seeding); the chamber simultaneously records transpiration E_Ω_, the vapour-phase water loss that feeds back on xylem tension. Neither quantity measures the other, and neither is a proxy for the other: they are coupled indirectly through the shared hidden variable, xylem tension Ψ, which drives both air-seeding thresholds and transpiration rate. That observables of different phases need not be synchronous is not a theoretical nicety but an empirical fact: pneumatic detection of gas discharge from the petiole systematically precedes the OV pixel response (Guan *et al*., 2021). Instantaneous correspondence between *d*Φ/*d*t and E_Ω_ is therefore not expected; the physically defensible link is the cumulative one—transpiration loss integrates into tension history, and tension history accumulates into embolised area. This is why the screen couples Φ to cumulative water loss Δ*W*_Ω_ rather than to instantaneous flux.

**(1)Water-balance equation at the window scale**

PEP is measured within an optical observation window Ω that covers only a portion of the leaf. The water balance of this window is:

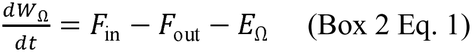

where *W*_Ω_ is the water content within the window, F_in_ and F_out_ are lateral water fluxes from and to the surrounding tissue, and E_Ω_ is transpiration from the window surface. The PLCM ensures spatial matching between the gas-exchange chamber and the optical window (Wang *et al*., 2026). See Notes S1, Section 1.2.

**(2)Cumulative water loss within the window**

For a small window with well-hydrated surrounding tissue, *F*_in_ — *F*_out_ ≈ 0, so

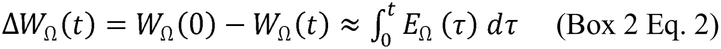

This approximation concerns the net lateral flux only; it does not imply that local refilling is absent.See Notes S1, Section 1.2.

**(3)Embolism-dynamics equation**

The cumulative embolism percentage Φ(t) (or the percentage of embolized pixels, PEP) output by NewXylem follows cavitation kinetics (Sperry & Tyree, 1988; Pammenter & Van der Willigen, 1998):

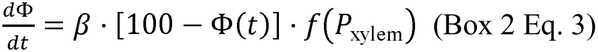

where *β* is the cavitation rate constant, and *f*(*P*_xylem_) is the tension-driving term. See Notes S1, Section 3. **(4) Empirical model**

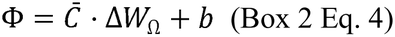

where Δ*W*Ω = ∫ *E*Ω d*t*, and 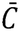 is the slope of the linear regression of *Φ* against Δ*W*Ω, and *b* is the intercept. See Notes S1, Section 4.2.

**Core physical picture:** The causal chain is *E*Ω → Δ*W*Ω → *Φ*. The differential form d*Φ*/d*t* = 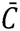 · *E*Ω is mathematically equivalent but should not be interpreted as a causal statement at the same time point. See Notes S1, Sections 4.2–4.3.

**Epistemological statement:** Eq. (4) is an empirical model; its validity is tested by experimental data. If the data do not support a positive linear relationship between *Φ* and Δ*W*Ω, the algorithm output is disconnected from the physical expectation. See Notes S1, Section 4.2.

**From strong expectation to minimum threshold:** The minimum threshold is monotonic non-decrease of *Φ* with respect to Δ*W*Ω. See Notes S1, Section 4.5.

The minimum threshold is deliberately weak. Monotonic non-decrease is a shared property of all cumulative embolism measures—bench-top dehydration, centrifugation, air-injection, micro-computed tomography (μCT), the pneumatic method, and optical pipelines alike are non-decreasing by construction—so it excludes directional errors only and cannot discriminate among methods. The framework is a four-rung ladder of increasing discriminating power: (i) spatial-temporal matching within one control volume; (ii) monotonic non-decrease (this box); (iii) positive coupling 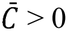 to cumulative water loss; and (iv) the magnitude of 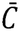as the measure of response efficiency. Discrimination resides in rungs (i), (iii) and (iv).

**(5) Screening criteria: physical conservation**

The monotonic non-decrease constraint is defined in *Φ*–Δ*W*Ω space. Within the validation window, whenever Δ*W*Ω increases and *Φ* simultaneously decreases, count one violation. Zero violations indicate passing the physical-conservation screen. See Methods 2.4.3 and Notes S1, Section 4.5.

**(6) Two clarifications**

First, no necessary positive coupling between *dΦ*/*dt* and *E*_Ω_ at the same time point. Second, the initial zero plateau and continued increase after stomatal closure are normal physiological patterns. See Notes S1, Sections 4.2–4.3 and 7.

**(7) Robustness analysis**

In the post-plateau segment, test whether residual fluctuations in *Φ*(*t*) are decoupled from residual fluctuations in *E*_Ω_. See Notes S1, Section 7.

## Notes

https://doi.org/10.6084/m9.figshare.35306776

### Competing Interest Statement

The authors have declared no competing interest.

### Summary of Updates

This version of the manuscript has been revised to update the following: The author list has been corrected: one co-author who was inadvertently omitted during the original submission has been added, and author names have been corrected. The author list now matches the manuscript. The Abstract has been revised to clarify the conceptual contribution of the study. The final sentence now states that, once control-volume assumptions are met, mass conservation provides a reference-free and falsifiable validation test: monotonicity alone is structural and non-discriminating, whereas coupling strength distinguishes pipelines and shifts validation from cross-method agreement to consistency with the plant's own water balance. No changes were made to the data, analyses, figures, tables, or overall conclusions.

