## Supplementary material for "Testing optical embolism tracking against cumulative water loss using mass conservation": Notes S1 and Supplementary Figures (from another version of this preprint: version 1, 2026-12-15)

The following Supporting Information is available for this article:

**Notes S1** **Physical‑conservation validation framework**

**Table S1 Symbol definitions and dimensions**

**Table S2 Potential pitfalls in the physical-conservation screen: causes and countermeasures**

**Table S3. Per-run dual-algorithm statistics for all 29 dehydration runs (2025 batch, n = 18; 2026 batch, n = 11).**

**Table S4. Re-brightening statistics across the 29 dehydration runs.**

**Table S5. Per-run flux-artefact residual statistics (post-plateau Pearson correlation between detrended residual series of** $E_{\Omega}$ **and PEP).**

**Table S6. Per-run organ-mismatch shift statistics (leaf-axis remapping onto stem-**$\Psi$ **constructs).**

**Fig. S1. First-occurrence accounting in three representative dehydration runs.**

**Fig. S2. Distribution of daily coupling coefficients** $\bar{C}$ **for NewXylem and Cavitools across all 29 paired measurement runs, grouped by algorithm, with the between-batch test annotated.**

**Fig. S3. Cross-correlation time lag between embolism onset and transpiration decline.**

**Fig. S4. Energy-balance diagnostics of the 2026 batch (second-generation PLCM configuration).**

**Fig. S5. Dual-algorithm optical embolism analysis for *Triadica sebifera* on 2025-07-02.**

**Fig. S6. Dual-algorithm optical embolism analysis for *Triadica sebifera* on 2025-07-03.**

**Fig. S7. Dual-algorithm optical embolism analysis for *Triadica sebifera* on 2025-07-04.**

**Fig. S8. Dual-algorithm optical embolism analysis for *Triadica sebifera* on 2025-07-06.**

**Fig. S9. Dual-algorithm optical embolism analysis for *Triadica sebifera* on 2025-07-07.**

**Fig. S10.** **Dual-algorithm optical embolism analysis for *Triadica sebifera* on 2025-07-11.**

**Fig. S11. Dual-algorithm optical embolism analysis for *Triadica sebifera* on 2025-07-12.**

**Fig. S12. Dual-algorithm optical embolism analysis for *Triadica sebifera* on 2025-07-16.**

**Fig. S13. Dual-algorithm optical embolism analysis for *Triadica sebifera* on 2025-07-17.**

**Fig. S14. Dual-algorithm optical embolism analysis for *Triadica sebifera* on 2025-07-20.**

**Fig. S15. Dual-algorithm optical embolism analysis for *Triadica sebifera* on 2025-07-21.**

**Fig. S16. Dual-algorithm optical embolism analysis for *Triadica sebifera* on 2025-07-22.**

**Fig. S17. Dual-algorithm optical embolism analysis for *Triadica sebifera* on 2025-07-28.**

**Fig. S18. Dual-algorithm optical embolism analysis for *Triadica sebifera* on 2025-07-29.**

**Fig. S19. Dual-algorithm optical embolism analysis for *Triadica sebifera* on 2025-07-31.**

**Fig. S20. Dual-algorithm optical embolism analysis for *Triadica sebifera* on 2026-05-27.**

**Fig. S21. Dual-algorithm optical embolism analysis for *Triadica sebifera* on 2026-05-29.**

**Fig. S22. Dual-algorithm optical embolism analysis for *Triadica sebifera* on 2026-06-02.**

**Fig. S23. Dual-algorithm optical embolism analysis for *Triadica sebifera* on 2026-06-06.**

**Fig. S24. Dual-algorithm optical embolism analysis for *Triadica sebifera* on 2026-06-08.**

**Fig. S25. Dual-algorithm optical embolism analysis for *Triadica sebifera* on 2026-06-09.**

**Fig. S26. Dual-algorithm optical embolism analysis for *Triadica sebifera* on 2026-06-11.**

**Fig. S27. Dual-algorithm optical embolism analysis for *Triadica sebifera* on 2026-06-15.**

**Fig. S28. Dual-algorithm optical embolism analysis for *Triadica sebifera* on 2026-06-17.**

**Fig. S29. Dual-algorithm optical embolism analysis for *Triadica sebifera* on 2026-06-22.**

**Fig. S30. Dual-algorithm optical embolism analysis for *Triadica sebifera* on 2026-06-29.**

**Fig. S31. Organ-mismatch simulation for six plant-runs of *Triadica sebifera*: 2025-07-02, 2025-07-03, 2025-07-04, 2025-07-06, 2025-07-07, and 2025-07-11.**

**Fig. S32. Organ-mismatch simulation for six plant-runs of *Triadica sebifera*: 2025-07-12, 2025-07-16, 2025-07-17, 2025-07-20, 2025-07-21, and 2025-07-22.**

**Fig. S33.** **Organ-mismatch simulation for six plant-runs of *Triadica sebifera*: 2025-07-28, 2025-07-29, 2025-07-31, 2026-05-27, 2026-05-29, and 2026-06-02.**

**Fig. S34.** **Organ-mismatch simulation for six plant-runs of *Triadica sebifera*: 2026-06-06, 2026-06-08, 2026-06-09, 2026-06-11, 2026-06-15, and 2026-06-17.**

**Fig. S35.** **Organ-mismatch simulation for two plant-runs of *Triadica sebifera*: 2026-06-22 and 2026-06-29.**

**Notes S1: Physical‑conservation validation framework**

This supplementary material provides a complete derivation of the water-balance equation and the embolism-dynamics equation presented in Box 2 of the main text. The derivation proceeds from the general conservation equation to the window-scale control volume that matches the actual measurement configuration, and then to the empirical model tested in this study.

Establishment of the general water-balance equation and its non-verifiability problem; Strict conservation equation under controlled progressive dehydration (Nobel, 2009); Physical definition of the percent embolized pixels, PEP and its imaging implementation (Brodribb *et al.*, 2016; Brodribb *et al.*, 2017); for convenience of derivation, we write $\Phi$ for the embolism percentage as measured by any method (PEP optically, PLC hydraulically) as a mathematical convention. Derivation of the cavitation-kinetics equation—the air-seeding mechanism (Sperry & Tyree, 1988) and first-order saturation kinetics (Pammenter & Van der Willigen, 1998); Establishment of the empirical model $\Phi= \bar{C}\cdot\Delta W_{\Omega}+ b$: from water-balance integration, the cumulative water loss $\Delta W_{\Omega}= \int E_{\Omega} dt$, and linear regression of $\Phi$ against $\Delta W_{\Omega}$ yields the empirical model $\bar{C}$ is the window-averaged efficiency; its differential form ${d\Phi}/{dt=\bar{C}\cdot E_{\Omega}}$ holds only when $\bar{C}$ is constant and should not be interpreted as a causal statement (see Sections 5.2–5.3); Methodological comparison for measuring plant vulnerability to cavitation (Cochard *et al.*, 2013).

Symbols and their definitions used in the main text and this Supplementary Information are listed in Table S1.

### 1. Water-Balance Equation: From Whole-Leaf to Window Scale

### 1.1 General form

Consider a leaf enclosed in a LI-6800 leaf chamber under constant light, temperature, and VPD. The water balance of this system is described by the general conservation equation (Nobel, 2009):

$$\begin{matrix} & \frac{dW}{dt}=U-E & & \text{(Eq. S1)} \end{matrix}$$

where $W$ is leaf water content per unit area (mmol m⁻²), $t$ is time (s), $U$ is root water supply rate (mmol m⁻² s⁻¹), and $E$ is transpiration rate (mmol m⁻² s⁻¹).

Because $U$ is unknown and time-varying in a living plant, Eq. S1 cannot be directly verified. Moreover, PEP is not measured over the whole leaf, but within an optical observation window that covers only a portion of the leaf. The relevant control volume is therefore the window, not the whole leaf.

### 1.2 Window-scale water balance

The water balance of the optical window Ω is:

$$\begin{matrix} & \frac{dW_{\Omega}}{dt}=F_{\text{in}}-F_{\text{out}}-E_{\Omega} & & \text{(Eq. S2)} \end{matrix}$$

where $W_{\Omega}$ is the water content within the window, $F_{\text{in}}$ and $F_{\text{out}}$ are lateral water fluxes from and to the surrounding tissue, and $E_{\Omega}$ is transpiration from the window surface.

To ensure that $E_{\Omega}$ and PEP refer to the same control volume, the gas-exchange chamber and the optical window must be spatially matched. In this study, this is achieved by the portable leaf-chamber microscope (PLCM), which serially connects to the LI-6800 gas-exchange system via a 6800-19 adapter, enabling same-leaf, same-site, same-microenvironment, same-timeframe (“four-same”) monitoring (Xie et al., 2026, concurrently posted on bioRxiv). The PLCM therefore provides the physical basis for the window-scale water balance developed below.

Within the same PLCM optical window, different algorithms (NewXylem, Cavitools, OSOV) extract PEP from the same image sequence. They differ in detection strategy—NewXylem uses adaptive percentile thresholds and bidirectional detection, whereas Cavitools gates on the adjacent-frame increment (a fixed grayscale increment threshold with median smoothing; Giese et al., 2024) and OSOV relies on operator-subjective global thresholds (OpenSourceOV)—but all operate on the same control volume and the same time series.

For a small window with well-hydrated surrounding tissue, the net lateral flux is negligible relative to transpiration:

$$\begin{matrix} & F_{\text{in}}-F_{\text{out}}\approx0 & & \text{(Eq. S3)} \end{matrix}$$

This approximation is justified by three physical considerations: (i) the optical window of PLCM is small (~2.27 cm) and, being illuminated and dehydrating under the same regime as the surrounding tissue, loses water at a similar rate; no sustained water-potential gradient therefore develops across the window boundary; (ii) lateral water movement within the leaf is limited by tissue hydraulic conductance, which is much lower than the axial conductance of the transpiration pathway—the radial (extravascular) pathway dominates leaf hydraulic resistance and is far more resistive than the axial pathway (Sack & Scoffoni, 2013; Scoffoni *et al.*, 2016; Scoffoni *et al.*, 2017); and (iii) because the plant is detached from the substrate, stored water is finite and depleting: any lateral inflow into the window is bounded by the dehydration of the adjacent tissue, is transient rather than sustained, and cannot offset the window's cumulative transpiration over the full run. This approximation concerns the net lateral flux only; it does not imply that local refilling is absent, because refilling is a local process that can occur even when net water exchange is zero.

Under this condition, Eq. S2 simplifies to $dW_{\Omega}/dt\approx-E_{\Omega}$, and integrating gives:

$$\begin{matrix} & \Delta W_{\Omega}(t)=W_{\Omega}(0)-W_{\Omega}(t)\approx\int_{0}^{t} E_{\Omega}(\tau)\text{ }d\tau& & \text{(Eq. S4)} \end{matrix}$$

This $\Delta W_{\Omega}$ is the time-integrated driver of embolism accumulation within the same control volume where $\Phi(t)$ is measured. The full derivation of the window-scale water balance, including the physical mechanism of refilling and its implications for unidirectional detection, is provided in the companion review (Xie *et al*., 2026).

### 2. Physical Definition of $\Phi(t)$ (Embolism Percentage)

### 2.1 Image-based definition

The cumulative embolism percentage (PEP) from the OV method is defined as (Brodribb *et al.*, 2016; Brodribb *et al.*, 2017):

$$\begin{matrix} & \Phi(t)=\frac{A_{\text{dark}}(t)}{A_{\text{total}}}\times100\% & & \text{(Eq. S5)} \end{matrix}$$

where $A_{\text{dark}}(t)$ is the darkened area (transmitted-light attenuation due to air–water interfaces causing scattering), $A_{\text{total}}$ is the total vein area, and the baseline is $\Phi(0)=0$.

The bookkeeping behavior of $\Phi$ relative to the transient optical state is illustrated in Fig. S1 for three representative runs.

### 2.2 Physical meaning

$\Phi(t)$ is not the vein water content, but an optical indicator of the degree of embolism:

- $\Phi=0\%$: all conduits are water-filled, no air–water interfaces;
- $0\%<\Phi<100\%$: some conduits are air-filled, forming air–water interfaces;
- $\Phi=100\%$: all embolisable conduits are air-filled, and light scattering is saturated.

Important distinction: $\Phi(t)$ is the “optical embolism percentage” (PEP), whereas PLC is the “percentage loss of hydraulic conductivity”. The two are physically incommensurable, see the inferential framework in the main text and Cochard *et al.* (2013). In this derivation, $\Phi(t)$ is treated solely as an imaging output, without presupposing its equivalence to PLC.

Additional history-aware net optical-state and candidate post-embolism optical-refilling outputs are defined in Wang et al. (2026, concurrently posted on bioRxiv), Method S2, but were not analyzed in the present study.

### 3. Cavitation Kinetics Equation

### 3.1 Basic assumptions

1. Air-seeding mechanism: Embolism is triggered by air-seeding, i.e., gas entering a conduit through a pit membrane, forming an air–water interface (Sperry & Tyree, 1988).

2.Tension driving: The risk of air-seeding increases with increasing xylem tension $P_{\text{xylem}}$ (Sperry & Tyree, 1988); the relation between pit-membrane pore diameter and the critical pressure difference is described by the capillary equation $\Delta P=4\sigma\cos\theta/d$ (Sperry & Tyree, 1988, Eq. 1).

3. Saturation effect: already-embolized conduits no longer contribute to further increments in $\Phi$; we therefore assume the rate of new embolism formation to be proportional to the remaining functional conduit area $\left( 100 - \Phi\right)$, which yields a sigmoidal saturation shape consistent with the standard vulnerability-curve form (Pammenter & Van der Willigen, 1998).

### 3.2 Strict definition of xylem tension

$$\begin{matrix} & P_{\text{xylem}}=-\Psi_{\text{xylem}}\approx-\Psi_{\text{leaf}} & & \text{(Eq. S6)} \end{matrix}$$

This approximation holds under steady-state conditions.

### 3.2 Equation derivation

*Population kinetics.* The conduit population is treated as a survival process in which each conduit is embolized independently once its cavitation threshold is exceeded—i.e., the vulnerability curve is the cumulative distribution of individual conduit cavitation thresholds (Tyree & Sperry, 1989). Let $N_{\text{total}}$ be the total number of conduits and $N_{\text{embolized}}(t)$ the number already embolised at time *t*. Under the assumption that each embolized conduit produces the same greyscale reduction:

$$\begin{matrix} & \Phi(t)=\frac{N_{\text{embolized}}(t)}{N_{\text{total}}}\times100 & & \text{(Eq. S7)} \end{matrix}$$

Assume all conduits are independent and identically distributed. The probability that a single conduit becomes embolized during $dt$ follows the air-seeding mechanism:

$$\begin{matrix} & p(t)=\beta\cdot f(P_{\text{xylem}}(t)) & & \text{(Eq. S8)} \end{matrix}$$

where $\beta$ is the species-specific cavitation rate constant, and $f(\cdot)$ is monotonically increasing with $f^{'}>0$. The number of newly embolised conduits during $dt$ is:

$$\begin{matrix} & dN_{\text{embolized}}=p(t)\cdot[N_{\text{total}}-N_{\text{embolized}}(t)]\cdot dt & & \text{(Eq. S9)} \end{matrix}$$

Substituting the definition of $\Phi$ gives the population embolism-kinetics equation:

$$\begin{matrix} & \frac{d\Phi}{dt}=\beta\cdot[100-\Phi(t)]\cdot f(P_{\text{xylem}}) & & \text{(Eq. S10)} \end{matrix}$$

This is a first-order saturation kinetics equation, the survival-process form of the standard interpretation of vulnerability curves as cumulative distributions of conduit cavitation thresholds (Tyree & Sperry, 1989). It holds only during early dehydration ($\Phi<80\%$) and under monotonically changing tension; the independence assumption neglects inter-conduit air spreading through pit membranes, and embolized conduits are not allowed to refill, consistent with the unidirectional dehydration protocol.

### 4. Empirical Model Establishment

### 4.1 Window-scale water conservation

From Eq. S4, the cumulative water loss within the window is:

$$\Delta W_{\Omega}(t)\approx\int_{0}^{t} E_{\Omega}(\tau)\text{ }d\tau$$

Water conservation at the window scale is valid under the assumption $F_{\text{in}}-F_{\text{out}}\approx0$.

### 4.2 Empirical model: Linear regression of $\Phi$ against $\Delta W_{\Omega}$

Within the net-dehydration window, experimental observations show that $\Phi$ and $\Delta W_{\Omega}$ exhibit an approximately linear relationship. This relationship can be written as the empirical model:

$$\begin{matrix} & \Phi=\bar{C}\cdot\Delta W_{\Omega}+b(\bar{C}>0) & & \text{(Eq. S11)} \end{matrix}$$

where $\bar{C}$ is the slope of the linear regression of $\Phi$ against $\Delta W_{\Omega}$ within the window, i.e., the weighted average of $C(t)$ (see below) over the analysis window; $b$ is the intercept.

Why not use $d\Phi/dt=\bar{C}\cdot E_{\Omega}$? The differential form of Eq. S11 is mathematically equivalent, but because the $\Phi$–water-potential relationship is sigmoidal (Weibull) (Pammenter & Van der Willigen, 1998), the maximum of $d\Phi/dt$ occurs at the inflection point, whereas $E_{\Omega}$ peaks early in dehydration—the two are not synchronised in time. For the cumulative first-event optical metrics analyzed here, the recorded embolism percentage is non-decreasing by construction and depends on the history of cumulative water loss rather than on the instantaneous flux at the current moment. This bookkeeping property does not exclude local brightening or conduit refilling. Therefore, $d\Phi/dt=\bar{C}\cdot E_{\Omega}$ should not be used as a causal statement at the same time point. The correct physical picture is: $E_{\Omega}\to\Delta W_{\Omega}\to\Phi$ (mass balance, Nobel, 2009), not $d\Phi/dt=\bar{C}\cdot E_{\Omega}$ at the same time point.

**Instantaneous coupling is not required.** A necessary clarification follows: the empirical model does not require a positive correlation between the instantaneous rate $d\Phi/dt$ and the instantaneous transpiration rate $E_{\Omega}$ at the same time point. The two are inherently asynchronous: $d\Phi/dt$ peaks at the Weibull inflection point (approximately $\Phi\approx63\%$), whereas $E_{\Omega}$ typically peaks early in dehydration and declines thereafter. The correct causal chain is $E_{\Omega}\to\Delta W_{\Omega}\to\Phi$: cumulative water loss, not instantaneous flux, drives embolism accumulation. This is why the empirical model uses the integral form $\Phi=\bar{C}\cdot\Delta W_{\Omega}+b$ rather than the differential form $d\Phi/dt=\bar{C}\cdot E_{\Omega}$. The integral form is naturally robust to the time lag between $E_{\Omega}$ and $\Phi$.

### 4.3 Time-varying coupling coefficient $\boldsymbol{C}(\boldsymbol{t})$

In Section 4.2 we described the window-averaged coupling efficiency using the constant $\bar{C}$. More generally, if the coupling coefficient is allowed to vary with dehydration progression, the empirical model can be generalised to the integral form:

$$\begin{matrix} & \Phi(t)=\int_{0}^{t} C(\tau)\cdot E_{\Omega}(\tau)\text{ }d\tau+b & & \text{(Eq. S12)} \end{matrix}$$

where $C(t)$ is the time-varying coupling coefficient. Differentiating Eq. S12 gives:

$$\begin{matrix} & \frac{d\Phi}{dt}=C(t)\cdot E_{\Omega}(t) & & \text{(Eq. S13)} \end{matrix}$$

which holds exactly, with no approximation. By contrast, differentiating the naive product form $\Phi=C(t)\cdot\Delta W_{\Omega}(t)+b$ would introduce an additional term $\left( \frac{dC}{dt} \right)\cdot\Delta W_{\Omega}(t)$ that a constant-$\bar{C}$ differential equation silently drops. Within a window where $dC/dt\approx0$, Eq. S13 reduces to $d\Phi/dt=\bar{C}\cdot E_{\Omega}$. The integral form is therefore the more general statement: it accommodates time-varying $C$ exactly, and Eq. S11 is its window-averaged special case.

### 4.4 Window-scale water balance and refilling

The empirical model in Eq. S11 relates $\Phi$ (PEP) to the window-scale cumulative water loss $\Delta W_{\Omega}=\int E_{\Omega}\text{ }dt$. The window is not a closed system:

$$\begin{matrix} & \frac{dW_{\Omega}}{dt}=F_{\text{in}}-F_{\text{out}}-E_{\Omega} & & \text{(Eq. S14)} \end{matrix}$$

Because $F_{\text{in}}-F_{\text{out}}$ is generally non-zero, the window-scale water content does not follow the strict conservation form $dW_{\Omega}/dt=-E_{\Omega}$. The term $F_{\text{in}}-F_{\text{out}}$ represents lateral water exchange with the surrounding tissue. When conduits within the window embolize, local water potential and pressure balance change, and surrounding water may enter embolized conduits—refilling. If refilling occurs, the optical embolism signal decreases ($d\Phi/dt<0$).

Refilling potential generally declines as dehydration progresses: in the early and middle stages, the surrounding tissue remains relatively hydrated and local water-potential gradients may still drive water into embolized conduits, although the absolute magnitude is limited by the small embolism area; in the late stage, the leaf is severely dehydrated, the surrounding tissue can no longer supply water, and refilling becomes negligible. However, the requirement for bidirectional detection does not depend on dehydration stage, as long as refilling occurs at any stage.

If the OV algorithm detects only unidirectional embolism accumulation (i.e., it records only increases in $\Phi$ and ignores decreases), refilling events will be missed. As a result, the measured $\Phi(t)$ trajectory will deviate from the true dynamics of xylem water content within the window. In the linear regression $\Phi=\bar{C}\cdot\Delta W_{\Omega}+b$, this omission leads to a systematic bias in the slope $\bar{C}$. The geometric mechanism of this bias can be stated precisely.

Let $\Phi_{\text{true}}(t)$ denote the true embolism percentage within the window, and let $\Phi_{\text{alg}}(t)$ denote the algorithm output. Under the assumption that $\Phi_{\text{true}}$ is monotonically non-decreasing in $\Delta W_{\Omega}$ (greater cumulative water loss leads to greater embolism), and that the algorithm records only increase, the algorithm output is the cumulative maximum of the true trajectory:

$$\begin{matrix} & \Phi_{\text{alg}}(t)=\max_{\tau\leq t}\Phi_{\text{true}}(\tau) & & \text{(Eq. S15)} \end{matrix}$$

When a refilling event occurs, $\Phi_{\text{true}}$ decreases while $\Delta W_{\Omega}$ continues to increase. Because $\Phi_{\text{alg}}$ retains the historical maximum, it remains at the pre-refilling value, whereas $\Phi_{\text{true}}$ has already declined. The scatter plot of $\Phi_{\text{alg}}$ against $\Delta W_{\Omega}$ therefore develops horizontal segments wherever refilling is followed by recovery within the window, and the fitted slope is biased accordingly—downward in the typical case where such episodes occur in the mid-to-late window, with the direction and magnitude depending on the timing, frequency and extent of refilling events, which in turn depend on species anatomy, dehydration rate, and the spatial scale of the observation window.

It should be emphasized that the water-conservation framework itself remains valid; Eq. S14 does not invalidate the use of $\Delta W_{\Omega}$ as a driving variable. Rather, it clarifies that $\Phi$ and $\Delta W_{\Omega}$ are measured at the same spatial scale (the window), and that a unidirectional algorithm introduces a systematic bias in the slope $\bar{C}$. The correct physical picture is: $E_{\Omega}\to\Delta W_{\Omega}\to\Phi$.

### 4.5 From linear expectation to minimum threshold: the monotonic non-decrease criterion

The empirical model $\Phi=\bar{C}\cdot\Delta W_{\Omega}+b$ ($\bar{C}>0$) represents the strongest form of the physical-conservation expectation. However, the minimum threshold for the physical-conservation screen is its weakest form: monotonic non-decrease of $\Phi$ with respect to $\Delta W_{\Omega}$. Even if the data are insufficient to support linearity, as long as monotonicity holds, the algorithm output is compatible with the physical expectation driven by cumulative water loss.

**Operational criterion.** The monotonic non-decrease constraint is defined in $\Phi$–$\Delta W_{\Omega}$ space, not in $\Phi$–$t$ space. Within the validation window, align $\Phi$ with cumulative transpiration $\Delta W_{\Omega}$ at the gas-exchange time points, and traverse adjacent time points: whenever $\Delta W_{\Omega}$ increases and $\Phi$ simultaneously decreases, count one violation. Zero violations indicate passing the physical-conservation screen. The coupling coefficient $\bar{C}$ is estimated by OLS regression, with its sign and magnitude reported separately as a quantitative indicator of coupling strength.

**Two clarifications.** First, there is no necessary positive coupling between the instantaneous rate $d\Phi/dt$ and $E_{\Omega}$ at the same time point; the correct causal chain is $E_{\Omega}\to\Delta W_{\Omega}\to\Phi$ (see Section 4.2). Second, the initial zero plateau and continued increase after $E_{\Omega}$ has declined to its residual plateau (the validation-window end) are normal physiological patterns and do not constitute grounds for rejection (see Section 7).

### 5. Meaning of the overall proportionality constant $\bar{\boldsymbol{C}}$

The empirical model $\Phi=\bar{C}\cdot\Delta W_{\Omega}+b(\bar{C}>0)$ (Eq. S11, Section 4.2) is fit to the data as a whole: $\bar{C}$ is the slope of the linear regression of $\Phi$ against $\Delta W_{\Omega}$ within the validation window, i.e., the $E_{\Omega}$-weighted average of any underlying time-varying coupling over that window. It should not—and cannot—be independently measured through its putative kinetic components (Eq. S10); the regression slope is the only operationally defined quantity, and it is reported with its sign and magnitude as a quantitative indicator of coupling strength (Section 4.5).

**Scope of inference.** The main analysis (2025 batch) does not presuppose any temporal order between stomatal closure and embolism; the 2026 supplementary dataset, with synchronous *g*_s_ measurements, provides direct internal evidence that embolism is already far above zero at stomatal closure, but this evidence does not enter the main analysis’s window definition or $\bar{C}$ estimation; it serves only for inferential closure (see Section 10.4).

### 6. Time-Lag Analysis

### 6.1 Physical mechanism

The air-seeding mechanism is based on Sperry & Tyree (1988); the leaf hydraulic pathway and evaporating-surface concept follow Nobel (2009); the optical embolism detection method is based on Brodribb et al. (2016, 2017).

- Transpiration occurs at the mesophyll cell intercellular spaces (evaporating surfaces); water transport from the vein conduits to the evaporating surfaces through non-xylem (outside-xylem) pathways encounters hydraulic resistance;
- The propagation of water-potential decline from the evaporating surfaces to the vein conduits is limited by leaf hydraulic conductance ($K_{\text{leaf}}$), resulting in a hydraulic time lag;
- Air-seeding occurs in the vein conduits and can be visualized via changes in transmitted light using the OV method.

### 6.2 Time-lag equation

The lagged relationship is:

$$\begin{matrix} & \frac{d\Phi}{dt}\mid_{t+\Delta t}=\bar{C}\cdot E_{\Omega}(t) & & \text{(Eq. S16)} \end{matrix}$$

The physical estimation of $\Delta t$ must distinguish two levels:

1. Hydraulic signal propagation lag: water-potential changes propagate as pressure waves in the xylem at velocities close to the speed of sound; the propagation lag is negligible;
2. Threshold accumulation lag: air-seeding requires waiting until the water potential drops to the pit-membrane bubble-pressure threshold before triggering (Sperry & Tyree, 1988). This waiting time depends on the leaf dehydration rate.

Using bulk flow velocity, the water-particle transit time is estimated as $\Delta t\approx L_{\text{path}}/v_{\text{hydraulic}}\approx0.1\text{–}3$ s, which is insufficient to explain the minute-scale lags observed experimentally. Therefore, the dominant lag is the physiological accumulation time required for the water potential to drop to the pit-membrane bubble-pressure threshold.

### 6.3 Experimental determination of the time lag

The time lag $\Delta t$ is determined by cross-correlation analysis (Brockwell & Davis, 2016):

$$\begin{matrix} & \Delta t=\arg\max_{\tau}\text{Corr}[E_{\Omega}(t),(100-\Phi)(t+\tau)] & & \text{(Eq. S17)} \end{matrix}$$

where $\text{Corr}[\cdot,\cdot]$ denotes the Pearson correlation coefficient and $\tau$ is the scanned lag. Here we use $\left( 100 - \Phi\right)$ rather than $\Phi$ itself: within the dehydration window, $E_{\Omega}$ declines monotonically while $\Phi$ increases monotonically, so their direct correlation would be negative and the peak would lack physical meaning; $\left( 100 - \Phi\right)$ declines in the same direction as $E_{\Omega}$, so a positive correlation peak corresponds to the lag of functional loss behind transpiration decline.

This time-lag analysis is an auxiliary diagnostic of signal source, not a formal test of temporal coupling. A full temporal-coupling validation would require simultaneous E, A, and gₛ measurements and would test whether the lag pattern is repeatable within a species (Xie *et al*., 2026).

### 7. Segmented Analysis for Living Plants

The water balance of a living plant follows the general equation Eq. S1 (Nobel, 2009). Based on the relative magnitudes of $F_{\text{in}}-F_{\text{out}}$ and $E_{\Omega}$, three phases are distinguished:

**Phase A: Water-balance equilibrium (**$F_{\text{in}}-F_{\text{out}}\approx E_{\Omega}$**)**

$dW_{\Omega}/dt\approx0$, water potential stable; $E_{\Omega}$ can be high, but $\Phi$ remains near zero. The “uncoupling” between $E_{\Omega}$ and $\Phi$ is physically allowed—lateral water influx fully compensates for transpiration loss, cumulative water loss $\Delta W_{\Omega}$ does not increase, so $\Phi$ does not increase.

**Phase B: Net dehydration (**$F_{\text{in}}-F_{\text{out}}<E_{\Omega}$**)**

$dW_{\Omega}/dt<0$, water potential declines; cumulative water loss $\Delta W_{\Omega}$ increases monotonically. Within this window, the cavitation kinetics (Eq. S10) applies, and the empirical model $\Phi=\bar{C}\cdot\Delta W_{\Omega}+b$ is expected to show positive linear coupling ($\bar{C}>0$).

**Phase C: Residual low-flux plateau**

When $E_{\Omega}$ declines to a low plateau, if $F_{\text{in}}-F_{\text{out}}<E_{\Omega}$ still holds, $\Delta W_{\Omega}$ continues to increase slowly, and $\Phi$ may continue to rise. In this phase, if $E_{\Omega}$ is approximately constant while $\Phi$ changes continuously, it suggests that $\Phi$ tracks the tissue hydraulic state rather than the instantaneous flux $E_{\Omega}$.

**Flux-artefact exclusion (robustness analysis)**

To exclude the possibility that the optical signal originates from flux artefacts inside the leaf chamber rather than from xylem hydraulic status, we perform the following robustness analysis. In the post-plateau segment where $E_{\Omega}$ falls to a residual low-flux plateau (coefficient of variation, CV < 5%), we linearly detrend $\Phi(t)$ and $E_{\Omega}(t)$ separately and compute the Pearson correlation between the two residual series. If the residual fluctuations of $\Phi$ are not significantly correlated with those of $E_{\Omega}$ (i.e., decoupled), it indicates that the optical signal is not an oversensitive response to flux signals, supporting that it reflects the dynamic evolution of xylem hydraulic status.

This analysis does not presuppose the post-plateau direction of $\Phi$ evolution. According to the differential form of the empirical model $\Phi=\bar{C}\cdot\Delta W_{\Omega}+b$ ($d\Phi/dt=\bar{C}\cdot E_{\Omega}$), after the window end, $E_{\Omega}$ drops to residual levels, $\bar{C}\cdot E_{\Omega}$ approaches zero, and $\Phi$ is expected to enter a plateau or evolve slowly with residual dehydration; both are physically acceptable outcomes. The key test is whether $\Phi$ fluctuates synchronously with residual random fluctuations in $E_{\Omega}$. If not, the flux-artefact interpretation is not supported.

Empirically, the post-plateau behavior expected under Phase C was observed in the great majority of samples. In the 2025 batch, leaf water potential continued to decline significantly after the window end in all 18 samples, and PEP continued to accumulate significantly in all 18; residual $E_{\Omega}$ met the CV < 10% stability criterion in 6 of the 15 samples with sufficient post-plateau gas-exchange data (the remaining 9 showed a median CV of 0.45). In the 2026 batch, water potential continued to decline after the window end in all 11 samples; PEP accumulation remained testable in only 3 of 11 (on the other 8 runs the gas-exchange record ended near the closure point, leaving fewer than 5 post-plateau points), and was significant in all 3. Thus, where the post-plateau record was long enough to test, PEP continued to track declining tissue water status rather than stabilizing with E—consistent with the Phase C expectation and reinforcing the flux-artefact exclusion.

### 8. Potential Pitfalls and Countermeasures

### 8.1 Known pitfalls and countermeasures

Table S2 lists the potential pitfalls of the physical-conservation screen, their physical causes, and the corresponding countermeasures adopted in this study. Two classes can be distinguished: measurement-side pitfalls (temperature, light, non-stomatal water loss, initial water supply after uprooting), which are controlled by chamber protocol design, and interpretation-side pitfalls (S-curve saturation, root-supply interference, lag-estimation bias, flux artefacts), which are handled analytically as described in the referenced sections.

### 8.2 Circularity avoidance in window delineation

The validation window (Section 9.2) is delineated exclusively from gas-exchange variables (E plateau, A ≤ 0, and the fallback chain); the embolism percentage $\Phi$ is not used in window delineation. This avoids circularity: if $\Phi$ were used to define the window within which $\Phi$ is then tested against $\Delta W_{\Omega}$, the physical-conservation screen would be partially self-fulfilling. Because the window end point is defined independently of the optical signal, the $\bar{C}$ estimation within the window is free of circularity. Because both pipelines’ $\Phi$ are cumulative measures that are non-decreasing by construction, passing the monotonicity test is a consistency self-test rather than independent evidence; the discriminating evidence is the coupling of $\Phi$ to $\Delta W_{\Omega}$, quantified by $\bar{C}$ (Sections 4.2 and 10.2)

### 9. Dataset Composition, Batch Heterogeneity, and Numerical Estimation of $\bar{\boldsymbol{C}}$

### 9.1 Dataset composition: two batches, two roles

The analyses are based on two dehydration-experiment batches carried out on the same PLCM system under identical chamber conditions, using a single species (*Triadica sebifera*). The 2025 batch (n = 18, 4-year-old saplings cultivated in nutrient soil mixed with perlite, 3:1 v/v) is the main analysis dataset and carries all statistical estimates of the coupling coefficient $\bar{C}$. From the cultivated cohort, 18 independent plants were randomly selected as replicates. The 2026 batch (n = 11, 2-year-old seedlings from a different cohort, randomly selected in the same manner) used a second-generation instrument configuration (new leaf-temperature probe enabling synchronous $g_{s}$ acquisition) and serves two pre-specified supplementary roles:

(i)  Inferential closure: independent synchronous $g_{s}$ measurements directly confirm that “embolism is already far above zero at stomatal closure”.

(ii) Energy-balance diagnostics: quantifying why the system cannot use energy-balance estimates as a substitute for measured leaf temperature.

The two batches used different plant cohorts and differed in ontogenetic stage and instrument generation (fully confounded); therefore, the 2025 batch constitutes the sole statistical population of this paper, and all 2026 results are reported separately in Section 10 as a sensitivity analysis, not pooled into the main statistics.

### 9.2 Validation window and numerical estimation of $\bar{\boldsymbol{C}}$

The $\bar{C}$ in Eq. S11 is estimated per run following the unified procedure below:

1. **Window start** (unified across batches): the first time point after the daily peak of $E_{\Omega}$ where $E_{\Omega}$ enters a continuous decline;
2. **Window end**: for the 2025 batch, the point where $E_{\Omega}$ reaches a low plateau (stability criterion: CV < 5% and mean < 30% of peak, with forward-looking validation; fallback chain: $E_{\Omega}<20\%$ of peak and $A\leq0\to A\leq0\to$ end of data); for the 2026 batch, the same $E_{\Omega}$-plateau criterion as the 2025 batch (stomatal conductance was not used to define the validation window; the $g_{s}$-determined closure point is used only for the inferential closure reading in Section 10.4).
3. **Regression**: at the original gas-exchange time points within the window, linear regression of PEP against cumulative $\int E_{\Omega}\text{ }dt$; the slope is $\bar{C}$. Runs with fewer than 5 valid points within the window are excluded as QC failures;
4. **Response of OLS to non-uniform data distributions**: The $\bar{C}$ values are estimated by OLS regression, which weights all valid data points within the window equally. For data distributions with near-zero early responses followed by a jump in a few late points, the OLS slope may be systematically suppressed by the large number of early near-zero points;
5. **Cavitools normalization**: RelArea is forced to 100% at the end of the sequence, which is not on the same physical scale as NewXylem PEP (Mask absolute proportion). To satisfy the absolute-proportion requirement of the $\Phi=\bar{C}\cdot\Delta W_{\Omega}+b$ model, Cavitools PEP is multiplied day-by-day by $k=\text{NX}_{\text{PEP, final}}/100$ before regression.

### 9.3 Batch heterogeneity tests and handling

Because the two batches differ in ontogenetic stage, plant cohort, and instrument generation (fully confounded), batch heterogeneity of the coupling coefficient $\bar{C}$ was assessed by Mann–Whitney test (per algorithm layer) before any pooling. The test results (NewXylem $\bar{C}$: significant batch effect; Cavitools $\bar{C}$: no batch effect) and the full numerical results are reported in Section 10.2, and their mechanistic interpretation in Section 10.6. On the basis of these tests, the 2025 batch (n = 18) was designated the main statistical population and the 2026 batch (n = 11) a sensitivity analysis.

### 9.4 Quality control

- **Incomplete dehydration runs**: Runs where dehydration did not complete were retained and flagged with QC; $\bar{C}$ values are reported but interpreted cautiously.
- **Window fallback flag**: Runs where the window endpoint was determined by the fallback chain are flagged in the results table.
- **Regression QC**: Runs with fewer than 5 valid regression points within the window are excluded from all statistics.

### 10. Supplementary analyses of the 2026 batch

### 10.1 Framework and validation window

The 2026 batch (n = 11) was analyzed with two pre-specified supplementary analyses. Inferential closure: at the gₛ-determined closure point, the PEP levels of both algorithms are read to test that “embolism at stomatal closure is already far above zero”. Energy-balance diagnostics: using measured leaf temperature (thermocouple) as reference, the equivalent leaf temperature T_leaf,EB_ is estimated from leaf-chamber micro-meteorology and gas-exchange measurements according to the leaf energy-balance equation (net radiation vs. sensible, latent, and storage heat fluxes); the bias (T_leaf,Cnd_ − T_leaf,EB_ ) and the energy-balance residual |EB_Sum_| quantitatively assess the infeasibility of using energy balance as a substitute for measured leaf temperature in this system. The validation window of the 2026 batch was delineated as in Section 9.2, with the window end determined by the same $E_{\Omega}$-plateau criterion; $\Phi$ was not used in window delineation (Section 8.2).

### 10.2 Monotonicity, coupling coefficient, and batch heterogeneity

All 11 samples of the 2026 batch passed the physical-conservation screen with zero violations (both NewXylem and Cavitools), consistent with the 2025 main batch ($\Phi$ is non-decreasing by construction for both pipelines; see Section 8.2). Using the E-plateau as the common window end point (Section 9.2), the median $\bar{C}$ for NewXylem (Vein layer) was 0.112 (IQR 0.044–0.242) and for Cavitools 0.0070 (IQR 0.0036–0.0403); the paired Wilcoxon test was significant (exact p = 0.042), with 9 of 11 samples in the same direction (NewXylem > Cavitools). Two samples showed the opposite ranking (20260609 and 20260611). Batch-heterogeneity testing (Mann–Whitney, 2025 vs. 2026): NewXylem $\bar{C}$ showed a significant batch effect (exact p = 0.02), whereas Cavitools $\bar{C}$ showed no significant batch effect (exact p = 0.11). Absolute $\bar{C}$ values are therefore not comparable across batches (fully confounded ontogenetic stage, cohort, and instrument generation; Section 9.1); only method ranking within batch is informative.

In both batches, $\bar{C}$ was significantly greater than zero for both pipelines (one-sample Wilcoxon signed-rank test; 2025: n = 18, both p = 7.63 × 10^-6^; 2026: n = 11, both p = 9.77 × 10^-4^; all daily values positive), indicating that Cavitools does respond detectably to cumulative water loss—its deficit relative to NewXylem is one of response efficiency (a 5.0-fold / 16-fold difference in median $\bar{C}$ in 2025 / 2026), not of presence versus absence of coupling.

### 10.3 Vulnerability-curve parameters of the 2026 batch

Weibull fitting for the 2026 batch followed Section 2.4.6 of the main text. $\Psi_{PEP,88}$ of this batch is not reported, because for the low-k samples (0611, 0615) the normalised curves were truncated at about 55% and $\Psi_{PEP,88}$ would rely on Weibull extrapolation, which is unreliable. The corresponding $\Psi_{PEP,12}$ and $\Psi_{PEP,50}$ values are reported in Table S3.

The same diagnostic applies to the 2025 batch: the normalization coefficient *k* doubles as a completeness check (median 0.985, IQR 0.940–0.995), and the single notably low sample (20250712, *k* = 0.912) was flagged as incompletely dehydrated. More generally, the step-shaped Cavitools curves make Weibull fitting sensitive to end-behavior, so late-segment parameter stability is intrinsically weaker than for NewXylem’s fine-grained curves.

### 10.4 Inferential closure: embolism at stomatal closure

At the $g_{s}$-determined stomatal-closure point, the median PEP detected by NewXylem reached 63.0% (range 27.4–86.6%), while Cavitools was 22.0% (range 0.0–62.41%): embolism was already far above zero at stomatal closure. The lower bound of the Cavitools range was 0.0%—individual samples still showed zero detection at stomatal closure, while NewXylem had already recorded significant embolism. These data provide internal evidence, independent of the main analysis’s E-plateau window definition, that embolism precedes complete stomatal closure.

This timing contrasts with the prevailing sequence reported in the literature—complete stomatal closure preceding embolism by days in dehydrating grapevine (Hochberg *et al.*, 2017), and stomatal closure triggered by declining belowground hydraulic conductance before significant cavitation in olive (Carminati & Javaux, 2020; Rodriguez-Dominguez & Brodribb, 2020)—and identifies the OV detection algorithm, rather than plant physiology, as a possible source of the discrepancy: pipelines with early-detection blindness will read ≈0% at the closure point even when substantial embolism is present. Note also that stomatal closure does not imply the cessation of internal water redistribution: closure prevents the drop in soil water potential around roots (Carminati *et al.*, 2020) without precluding embolism that has already accumulated. Detailed *g*_s_–embolism temporal analysis is provided in the companion study (Wang *et al*., 2026).

### 10.5 Energy-balance diagnostics and 2026 flux-artefact exclusion

Using measured leaf temperature as reference, the median bias of the energy-balance-estimated leaf temperature was 4.04 °C (IQR 3.59–5.65, maximum run-median 11.39 °C), with energy-balance residual |EB_Sum_| of 131–751 W m^-2^: substituting energy balance for measured leaf temperature is infeasible in this system (Fig. S4). This result explains why the first-generation configuration (2025 batch) could not support stomatal–embolism temporal studies, and provides a basis for the configuration choices in subsequent PLCM systems. The flux-artefact exclusion analysis (main text Sections 2.4.4 and 3.4) was performed for all runs with sufficient post-plateau records (25 of 29: 15 in 2025, 10 in 2026); per-run residual statistics are reported in Table S5, and the pooled interpretation in the main text.

In the 2026 batch, nine of eleven samples showed significant residual correlations, but this significance is driven by the large sample size of 1-min sampling (n = 275–1518 per run); the seven significant positive correlations ranged from r = 0.218 to 0.710, and two significant correlations were negative, giving no systematic positive coupling.

### **10.6 Re-evaluating the between-batch heterogeneity: variance structure and detection limits**

To assess the reproducibility of our method-internal standard, we compared the $\bar{C}$ coefficients between the two batches. At the data level, NewXylem exhibited a significant batch effect (median C = 0.275, IQR 0.161–0.364, n = 18 in 2025 vs. 0.112, IQR 0.044–0.242, n = 11 in 2026; exact Mann–Whitney p = 0.02). Cavitools showed a larger absolute difference (0.0545 vs. 0.007, ~7.8-fold) but did not reach statistical significance (exact p = 0.11).

This apparent statistical paradox—where the pipeline with the smaller absolute difference (NewXylem) is significant, while the one with the larger absolute difference (Cavitools) is not—is entirely explained by their distinct variance structures. The NewXylem distributions are cleanly separated (with minimal IQR overlap). In contrast, the Cavitools distributions are wide and heavy-tailed, with the 2026 upper IQR bound (0.0403) still heavily overlapping the 2025 lower IQR bound (0.0102).

Crucially, the near-zero $\bar{C}$ of Cavitools in the 2026 batch is not a sign of robustness, but rather a mathematical artifact of its early-embolism detection blindness. Under rapid drying, Cavitools failed to capture the early embolism, resulting in a residual signal that is insensitive to both the window placement and batch-specific conditions. Therefore, the "flatness" in Cavitools is a reflection of its insensitivity plateau. Conversely, the significant batch effect in NewXylem arises precisely because it is genuinely capturing the physiological signals. Consequently, the $\bar{C}$ ratio between NewXylem and Cavitools expanding from 5.04× in 2025 to ~16× in 2026 is a mathematical illusion driven by the denominator approaching the noise floor (Cavitools 2026 median $\bar{C}$ = 0.0070).

Given this, we emphasize that the absolute values of $\bar{C}$and the between-batch ratios are not comparable. The only strictly comparable metric across batches is the within-batch ranking (NewXylem > Cavitools in both 2025 and 2026; 0.275 > 0.054 and 0.112 > 0.007), which strongly supports the reproducibility of the main methodological conclusion (the sharp divergence between the two pipelines).

### **10.7 Time-lag refinement (1-min sampling)**

With 1-min LI-6800 sampling in the 2026 batch, the cross-correlation between $E_{\Omega}$ and$\left( 100 - \Phi\right)$ was re-estimated over longer windows than the 2025 batch permitted (n = 11). The median $\Delta t$ was −18.0 min (IQR −98.5–19.5 min; range −120 to +119 min), with median peak correlation rmax = 0.970. The median is thus consistent with the 2025 estimate (−10.0 min, Section 3.5 of the main text): the decline in optically patent tissue precedes, or is synchronous with, the decline in transpiration. Notably, finer sampling did not narrow the dispersion of $\Delta t$ (the 2026 interquartile span exceeds that of 2025), indicating that inter-sample variability in lag reflects genuine heterogeneity in dehydration dynamics rather than sampling-resolution artefacts. Three samples (20260617, 20260529 and 20260615) showed weak peak correlations (*r*_max_ = 0.665, 0.689 and 0.872, respectively) and correspondingly unreliable lag estimates (−120, +9 and −120 min); the remaining eight samples all yielded *r*_max_ ≥ 0.94.

### **10.8 Per-run dual-algorithm optical embolism analyses**

Complete per-run six-panel analyses (window delineation, PEP time courses, coupling fits, vulnerability curves and summary statistics) for the 26 plant-runs not shown in main-text Fig. 1 are provided in Fig. S5–S19 (2025 batch) and Fig. S20–S30 (2026 batch); full per-run statistics are tabulated in Table S3.

### **10.9 Organ-mismatch simulation: all plant-runs**

The organ-mismatch simulation of main-text Section 3.7 (remapping leaf-axis vulnerability curves onto two bracketing linear stem-$\Psi$ constructs, Schemes A and B) was performed for all 29 plant-runs; the three representative runs are shown in main-text Fig. 4 and the remaining 26 runs in Fig. S31–S35 (six plant-runs per figure for S31–S34; two for S35). Per-run shift statistics are tabulated in Table S6; the full 20-column source dataset is included in the M3 reproduction package as organ_mismatch_summary_matlab.csv and can be regenerated by running the package.

### 11. Conclusion

Under controlled progressive dehydration, the embolism percentage $\Phi$ and the cumulative water loss within the optical window $\Delta W_{\Omega}$ satisfy the empirical relationship:

$$\Phi=\bar{C}\cdot\Delta W_{\Omega}+b$$

where $\bar{C}$ is determined as the slope of the linear regression of $\Phi$ against $\Delta W_{\Omega}$, with units % per mmol m^-2^.

This relationship serves as a consistency test: if $\Phi$ increases monotonically with $\Delta W_{\Omega}$, the algorithm output is compatible with the physical expectation driven by water conservation. The derivation itself does not depend on any segmentation strategy, threshold choice, morphological filtering, or other algorithm-specific assumptions, nor does it depend on comparisons with Cavitools, OSOV, or any other method. The supplementary 2026 batch (Section 10) is directionally consistent with the main 2025 batch on every test (monotonicity, method ranking, and embolism level at stomatal closure), supporting the robustness of the physical-conservation screen, while remaining outside the main statistics because of fully confounded ontogenetic stage, cohort, and instrument generation.

Supplementary tables：

**Table S1 Symbol definitions and dimensions**

| Symbol | Physical Meaning | Dimension | Measurement |
| --- | --- | --- | --- |
| $W$ | Leaf water content per unit area | mmol m⁻² | Gravimetric or physiological |
| $W_{\Omega}$ | Water content within the optical window | mmol m⁻² | Indirect |
| $t$ | Time | s | Experimental record |
| $U$ | Root water supply rate | mmol m⁻² s⁻¹ | Not applicable at window scale |
| $E$ | Whole-leaf transpiration rate | mmol m⁻² s⁻¹ | LI-6800 (whole-leaf) |
| $E_{\Omega}$ | Transpiration from the optical window | mmol m⁻² s⁻¹ | LI-6800 (spatially matched) |
| $F_{\text{in}},F_{\text{out}}$ | Lateral water fluxes into/out of the window | mmol m⁻² s⁻¹ | Not directly measurable |
| $\Phi(t)$ | Embolism percentage (PEP) | % | NewXylem, Cavitools, OSOV |
| $\Phi_{true}(t)$, $\Phi_{\text{alg}}(t)$ | True vs. algorithm-reported embolism percentage; $\Phi_{\text{alg}}$ is the running maximum of $\Phi_{\mathrm{true}}$ for unidirectional pipelines (Eq. S15) | % | $\Phi_{\mathrm{true}}$ unobservable; $\Phi_{\text{alg}}$ algorithm output |
| $\Delta W_{\Omega}$ | Cumulative water loss within the window | mmol m⁻² | $\int E_{\Omega}\text{ }dt$ |
| $\Psi_{\text{leaf}}$ | Leaf water potential | MPa | Pressure chamber / psychrometer |
| $\bar{C}$ | Window-averaged coupling coefficient; slope of the linear regression of Φ against cumulative water loss $\Delta W_{\Omega}$ within the validation window. | % per mmol m^-2^ | OLS regression (determined as a whole by fitting; not independently measurable for its components, Section 4.2) |
| *b* | Intercept of the empirical model $\Phi= \bar{C}\cdot\Delta W_{\Omega}+ b$ (Eq. S11) | % | OLS regression |
| $P_{\text{xylem}}$ | Xylem tension | MPa | $P_{\text{xylem}}\approx-\Psi_{\text{leaf}}$ |
| $N_{\text{total}}$ | Total number of conduits within the window | count | NewXylem segmentation |
| $N_{\text{embolized}}(t)$ | Number of conduits already embolized at time *t* | count | NewXylem segmentation |
| $p(t)$ | Per-unit-time embolization probability of a single conduit (Eq. S8) | s^-1^ | Model quantity (Eq. S8) |
| $\beta$ | Species-specific cavitation rate constant (Eq. S8) | s^-1^ | Not independently measurable; absorbed into $\bar{C}$ (Section 5) |
| $f(\cdot)$ | Tension response function, monotonically increasing ($f'$ > 0) (Eq. S8) | dimensionless | Model quantity |
| $C(t)$ | Time-varying coupling coefficient (Eqs. S12–S13) | % per mmol m^-2^ | Not estimated separately; $\bar{C}$ is its window average |
| $g_{\text{cuticular}}$ | Cuticular conductance | mol m⁻² s⁻¹ | Residual transpiration during $E_{\Omega}$ plateau |
| $\Delta t$ | Time lag | s | Cross-correlation analysis |
| $\tau$ | Integration dummy variable | — | Mathematical symbol |
| $\Psi_{PEP,12}$  $\Psi_{PEP,50}$  $\Psi_{PEP,88}$ | Leaf water potential at 12%, 50%, 88% embolism (Weibull-fitted) | MPa | Exponential time-constant fit to the $\Psi_{\text{leaf}}$ time series + Weibull fit to PEP–$\Psi$. |
| ${\Delta\Psi}_{PEP,12}$ | Paired per-run difference of $\Psi_{PEP,12}$ between NewXylem and Cavitools (NX − Cat); positive = NewXylem less negative = earlier detection. Used in main-text Table 1 and Fig. 2b | MPa | Per-run paired difference; exact Wilcoxon signed-rank across runs |
| *c* | Weibull shape parameter | dimensionless | Weibull fit to PEP–$\Psi.$ |
| $\Delta\Psi_{PEP,12}^{stem-leaf}$  $\Delta\Psi_{PEP,50}^{stem-leaf}$  $\Delta\Psi_{PEP,88}^{stem-leaf}$ | Organ-mismatch shift of vulnerability parameters under linear stem-$\Psi$ constructs (Scheme A: initial-to-final; Scheme B: through PEP = 50%); positive = shift toward zero. Used in main-text Fig. 4 and Table S6 | MPa | Organ-mismatch simulation (main text §3.7 and SI 1, Section 10.9) |
| EB_Su_  T_leaf,EB_  T_leaf,Cnd_  dT | Energy-balance residual; energy-balance-estimated / chamber-measured leaf temperature; their bias | W m^-2^; °C; °C | Energy-balance diagnostics (Section 10.5) |
| *k* | Cavitools day-scale normalization coefficient  NX_PEP, final_/100 | dimensionless | Computed per day (median of last 5 frames, capped at 1). |
| r, r_max_ | Pearson correlation coefficient; peak cross-correlation | dimensionless (−1 to 1) | Cross-correlation analysis (Section 6.3) |
| n_post_ | Number of paired post-plateau points | count | QC of flux-artefact exclusion |
| $L_{\text{path}}$, $v_{\text{hydraulic}}$ | Effective hydraulic path length; bulk-flow velocity (order-of-magnitude estimate) | m; m s^-1^ | Theoretical estimate (Section 6.2) |

Note: The main analysis dataset (2025 batch, n = 18) did not measure stomatal conductance ($g_{s}$); the 2026 batch (n = 11) measured $g_{s}$ synchronously and serves two pre-specified supplementary roles—inferential closure and energy-balance diagnostics—which are reported in Section 10 of this supplement.

**Table S2	Potential pitfalls in the physical-conservation screen: causes and countermeasures**

| Pitfall | Cause and Reference | Countermeasure |
| --- | --- | --- |
| Temperature effects | $\Psi$ and $\beta$ may both be affected by leaf temperature (Sperry & Tyree, 1988) | Keep chamber temperature constant; record temperature synchronously |
| Light effects | Light-induced chloroplast movement may interfere with greyscale (Brodribb et al., 2016) | Use constant light; or analyze only during the $E_{\Omega}$ plateau |
| S-curve saturation | $d\Phi/dt$ naturally decreases as $\Phi\to100\%$ (Pammenter & Vander Willigen, 1998) | Restrict analysis to $\Phi<80\%$; fit Weibull model |
| Non-stomatal water loss | Cuticle, lenticels, etc. (Sack & Holbrook, 2006) | The $E_{\Omega}$ low plateau itself represents cuticular transpiration |
| Root-supply interference | $U$ unknown; strict conservation fails (Nobel, 2009) | Analyze $E_{\Omega}$ decline phase vs. plateau phase |
| Lag-estimation bias | Transit times differ among species / leaf ages (Brodribb et al., 2017) | Perform cross-correlation individually for each sample |
| Initial water supply after uprooting | Stem and petiole water storage, and residual root-zone water while the wrapping paper towels remain wet, can transiently supply water to the leaf during early dehydration | The validation window begins only after $E_{\Omega}$ peak decline, by which time the towels have dried (all 29 runs); bidirectional brightening detection further tests for any rehydration events (none reversed the net embolism trajectory) |
| Flux artefacts | Optical signal may follow chamber flux rather than xylem status | See Section 7 (flux-artefact exclusion) |

**Table S3. Per-run dual-algorithm statistics for all 29 dehydration runs (2025 batch, n = 18; 2026 batch, n = 11).** $\bar{C}$, coupling coefficient (% per mmol m⁻²) from the regression of $\Phi$ against cumulative water loss $\Delta W_{\Omega}$ within the validation window; $\Psi_{PEP,12}$/$\Psi_{PEP,50}$/$\Psi_{PEP,88}$, leaf water potential (MPa, negative values) at PEP = 12/50/88% from Weibull fitting; *k*, normalisation coefficient (NewXylem end-of-sequence PEP/100) applied to Cavitools. The full 19-column dataset is included in the M3 reproduction package as TableS3_PerDay_Full_20261102_29days.xlsx and can be regenerated by running the package.

| Date | Batch | $NX \bar{C}$ | $\mathrm{Cat}\bar{C}$ | ${\mathrm{NX}\Psi}_{PEP,12}$ | ${\mathrm{Cat}\Psi}_{PEP,12}$ | ${\mathrm{NX}\Psi}_{PEP,50}$ | ${\mathrm{Cat}\Psi}_{PEP,50}$ | ${\mathrm{NX}\Psi}_{PEP,88}$ | ${\mathrm{Cat}\Psi}_{PEP,88}$ | *k* |
| --- | --- | --- | --- | --- | --- | --- | --- | --- | --- | --- |
| 20250702 | 2025 | 0.3095 | 0.0256 | -1.41 | -2.36 | -2.16 | -2.96 | -2.85 | -3.43 | 0.997 |
| 20250703 | 2025 | 0.9982 | 0.1775 | -1.13 | -2.04 | -1.71 | -2.55 | -2.23 | -2.96 | 0.998 |
| 20250704 | 2025 | 0.3024 | 0.0401 | -0.73 | -0.90 | -0.92 | -1.09 | -1.08 | -1.23 | 0.994 |
| 20250706 | 2025 | 0.1851 | 0.1583 | -0.38 | -0.35 | -0.58 | -0.590 | -0.76 | -0.83 | 0.997 |
| 20250707 | 2025 | 0.1359 | 0.1023 | -0.56 | -0.79 | -0.75 | -0.92 | -0.91 | -1.01 | 0.990 |
| 20250708 | 2025 | 0.1498 | 0.1947 | -0.87 | -0.96 | -1.00 | -1.07 | -1.11 | -1.14 | 0.980 |
| 20250711 | 2025 | 0.1727 | 0.1285 | -1.54 | -1.75 | -1.75 | -1.87 | -1.91 | -1.96 | 0.914 |
| 20250712 | 2025 | 0.2224 | 0.0009 | -0.77 | -1.58 | -1.36 | -2.04 | -1.99 | -2.43 | 0.912 |
| 20250716 | 2025 | 0.1338 | 0.0925 | -1.09 | -1.88 | -1.72 | -2.17 | -2.32 | -2.39 | 0.944 |
| 20250717 | 2025 | 0.0891 | 0.0024 | -0.70 | -1.29 | -1.05 | -1.45 | -1.38 | -1.57 | 0.938 |
| 20250720 | 2025 | 0.2736 | 0.0976 | -1.86 | -2.22 | -2.61 | -2.96 | -3.26 | -3.59 | 0.996 |
| 20250721 | 2025 | 0.3643 | 0.0375 | -0.78 | -0.90 | -0.87 | -0.95 | -0.94 | -0.99 | 0.996 |
| 20250722 | 2025 | 0.1570 | 0.0022 | -0.86 | -1.36 | -1.18 | -1.50 | -1.45 | -1.61 | 0.976 |
| 20250724 | 2025 | 0.6390 | 0.0752 | -0.47 | -0.92 | -0.73 | -1.08 | -0.97 | -1.19 | 0.959 |
| 20250727 | 2025 | 0.2760 | 0.0142 | -2.51 | -2.95 | -2.84 | -3.05 | -3.08 | -3.11 | 0.939 |
| 20250728 | 2025 | 0.5848 | 0.0690 | -1.18 | -1.64 | -1.47 | -1.74 | -1.69 | -1.81 | 0.994 |
| 20250729 | 2025 | 0.3613 | 0.0046 | -0.75 | -0.79 | -1.21 | -1.40 | -1.67 | -2.04 | 0.995 |
| 20250731 | 2025 | 0.9902 | 0.0089 | -0.68 | -0.98 | -0.90 | -1.04 | -1.07 | -1.08 | 0.920 |
| 20260527 | 2026 | 0.1192 | 0.0019 | -1.24 | -1.62 | -1.51 | -1.72 | -1.72 | -1.78 | 0.981 |
| 20260529 | 2026 | 0.1965 | 0.0001 | -1.58 | -2.08 | -1.98 | -2.12 | -2.29 | -2.15 | 0.950 |
| 20260602 | 2026 | 0.0492 | 0.0070 | -0.77 | -0.89 | -0.923 | -0.98 | -1.04 | -1.05 | 0.984 |
| 20260606 | 2026 | 0.3884 | 0.0014 | -0.39 | -1.47 | -0.96 | -1.57 | -1.74 | -1.64 | 0.881 |
| 20260608 | 2026 | 0.1121 | 0.0487 | -1.11 | -1.15 | -1.47 | -1.42 | -1.78 | -1.62 | 0.814 |
| 20260609 | 2026 | 0.5188 | 0.6888 | -0.58 | -0.68 | -0.84 | -0.91 | -1.08 | -1.12 | 0.934 |
| 20260611 | 2026 | 0.0370 | 0.0681 | -0.50 | -0.74 | -0.88 | -0.86 | -1.29 | -0.95 | 0.565 |
| 20260615 | 2026 | 0.2868 | 0.0064 | -0.34 | -0.46 | -0.51 | -0.55 | -0.68 | -0.62 | 0.546 |
| 20260617 | 2026 | 0.0384 | 0.0052 | -0.784 | -1.21 | -1.13 | -1.27 | -1.44 | -1.32 | 0.997 |
| 20260622 | 2026 | 0.0361 | 0.0318 | -0.57 | -1.21 | -1.09 | -1.36 | -1.68 | -1.47 | 0.831 |
| 20260629 | 2026 | 0.0784 | 0.0255 | -0.44 | -0.63 | -0.56 | -0.67 | -0.66 | -0.69 | 0.992 |

**Table S4. Re-brightening statistics across the 29 dehydration runs**

| **Metric (% of vein pixels unless noted)** | **2025 batch (n = 18)** | **2026 batch (n = 11)** |
| --- | --- | --- |
| Samples with re-brightening events, n/N | 18/18 | 11/11 |
| Per-frame peak of newly re-brightened pixels, median (IQR) [range] | 1.66 (1.52–2.24) [0.95–6.53] | 1.11 (0.75–1.61) [0.39–2.19] |
| Per-frame proportion of pixels brighter than the hydrated reference, median (IQR) | 0.15 (0.06–0.28) | 0.09 (0.01–0.36) |
| Same, 95th percentile, median (IQR) | 1.74 (0.67–2.52) | 1.16 (0.59–1.94) |
| Same, final 50 frames, median (IQR) | 6.92 (5.67–7.98) | 4.31 (2.12–6.31) |
| Re-brightened fraction at the end of dehydration (cumulative Φ minus currently dark), percentage points, median (IQR) [range] | 22.04 (16.95–24.67) [12.31–36.91] | 18.87 (13.54–30.79) [5.14–34.46] |
| Maximum of the same difference over the time series, median (IQR) | 38.42 (27.79–44.84) | 28.50 (22.89–32.11) |

Re-brightening events are pixels newly brighter than the fully hydrated reference frame (transition-deduplicated per frame), computed within the fixed vein mask; Φ is the cumulative first-event embolism percentage (never decremented). The large gap between cumulative Φ and the currently dark proportion reflects partial greyscale recovery at the darkening threshold, which first-occurrence accounting deliberately absorbs (see Section 2.1); full reversal above the hydrated reference was rare throughout the runs.

**Table S5. Per-run flux-artefact residual statistics (post-plateau Pearson correlation between detrended residual series of** $E_{\Omega}$ **and PEP).** n_post_, number of paired post-plateau points entering the correlation (runs with fewer than 5 points excluded, 4 of 29; the two batches differ in sampling density, so n_post_ differs by nearly two orders of magnitude). CV E_post_, coefficient of variation of post-plateau $E_{\Omega}$ (values below 0.10 satisfy the $E_{\Omega}$-plateau stability criterion; large values indicate a drifting or near-zero-mean post-plateau segment and require cautious interpretation). r_resid_, Pearson correlation coefficient between the detrended residual series of $E_{\Omega}$ and PEP within the post-plateau segment (sign retained; a large, significant |r_resid_| flags possible flux artefacts). p_resid_, p-value of r_resid_ (because n_post_ differs between batches, p_resid_ must be read together with the effect size r_resid_).

| Date | Batch | n_post_ | CV E_post_ | r_resid_ | p_resid_ |
| --- | --- | --- | --- | --- | --- |
| 20250702 | 2025 | 59 | 0.049 | +0.147 | 0.266 |
| 20250703 | 2025 | 11 | 0.032 | -0.538 | 0.0878 |
| 20250704 | 2025 | 12 | 0.030 | -0.533 | 0.0742 |
| 20250706 | 2025 | 10 | 0.027 | +0.167 | 0.644 |
| 20250707 | 2025 | 7 | 0.097 | -0.866 | 0.0118 |
| 20250708 | 2025 | 10 | 0.036 | +0.401 | 0.251 |
| 20250711 | 2025 | 46 | 0.450 | -0.095 | 0.531 |
| 20250712 | 2025 | 46 | 0.471 | -0.429 | 0.00297 |
| 20250716 | 2025 | 35 | 0.346 | -0.355 | 0.0363 |
| 20250717 | 2025 | 16 | 0.256 | +0.177 | 0.513 |
| 20250721 | 2025 | 13 | 1.723 | +0.596 | 0.0314 |
| 20250722 | 2025 | 27 | 0.173 | -0.512 | 0.00634 |
| 20250724 | 2025 | 20 | 0.235 | +0.689 | 0.000777 |
| 20250727 | 2025 | 32 | 76.385 | +0.077 | 0.676 |
| 20250729 | 2025 | 37 | 3.738 | -0.455 | 0.00468 |
| 20260527 | 2026 | 1553 | 0.415 | +0.413 | 6.39e-65 |
| 20260529 | 2026 | 700 | 0.290 | -0.631 | 4.03e-79 |
| 20260602 | 2026 | 952 | 0.193 | +0.652 | 2.05e-116 |
| 20260606 | 2026 | 1568 | 0.360 | +0.218 | 2.49e-18 |
| 20260608 | 2026 | 480 | 0.178 | +0.439 | 5.07e-24 |
| 20260609 | 2026 | 227 | 0.090 | +0.438 | 4.47e-12 |
| 20260611 | 2026 | 770 | 0.195 | +0.710 | 4.46e-119 |
| 20260617 | 2026 | 1329 | 0.241 | -0.340 | 2.61e-37 |
| 20260622 | 2026 | 348 | 0.057 | +0.270 | 3.19e-07 |
| 20260629 | 2026 | 551 | 1.046 | +0.022 | 0.6 |

**Table S6. Per-run organ-mismatch shift statistics (leaf-axis remapping onto stem-**$\Psi$ **constructs).** Positive Δ$\Psi$ = shift toward zero (less negative). Columns: Date, leaf-axis $\Psi_{PEP,50}$ (MPa), and $\Delta\Psi_{PEP,12}^{stem-leaf}/\Delta\Psi_{PEP,50}^{stem-leaf}$ (stem − leaf; positive = shift toward zero) under Scheme A (linear initial-to-final) and Scheme B (linear through the PEP = 50% point). Per-run shift statistics are tabulated in Table S6. The full 20-column source dataset is included in the M3 reproduction package as organ_mismatch_summary_matlab.csv and can be regenerated by running the package.

| Date | leaf-axis $\Psi_{PEP,50}$ (MPa) | $\Delta\Psi_{PEP,12}^{stem-leaf}$ Scheme A (MPa) | $\Delta\Psi_{PEP,50}^{stem-leaf}$Scheme A (MPa) | $\Delta\Psi_{PEP,12}^{stem-leaf}$ Scheme B (MPa) | $\Delta\Psi_{PEP,50}^{stem-leaf}$ Scheme B (MPa) |
| --- | --- | --- | --- | --- | --- |
| 20250702 | -2.041 | +0.250 | +0.512 | -0.169 | +0.144 |
| 20250703 | -1.746 | -0.213 | +0.149 | -0.371 | +0.000 |
| 20250704 | -0.902 | +0.002 | +0.111 | -0.168 | -0.029 |
| 20250706 | -0.555 | +0.042 | +0.093 | -0.011 | +0.049 |
| 20250707 | -0.753 | +0.088 | +0.145 | -0.105 | -0.007 |
| 20250708 | -0.991 | +0.055 | +0.067 | -0.026 | +0.014 |
| 20250711 | -1.727 | +0.180 | +0.120 | -0.013 | +0.019 |
| 20250712 | -1.342 | +0.301 | +0.368 | -0.240 | -0.083 |
| 20250716 | -1.706 | +0.338 | +0.366 | -0.059 | +0.060 |
| 20250717 | -1.047 | +0.192 | +0.177 | -0.029 | +0.030 |
| 20250720 | -2.591 | +0.395 | +0.518 | -0.213 | +0.050 |
| 20250721 | -0.864 | +0.031 | +0.069 | -0.070 | -0.010 |
| 20250722 | -1.168 | +0.177 | +0.229 | -0.167 | -0.027 |
| 20250724 | -0.696 | -0.003 | +0.101 | -0.122 | +0.008 |
| 20250727 | -2.849 | +0.213 | +0.155 | -0.137 | -0.025 |
| 20250728 | -1.467 | +0.068 | +0.177 | -0.180 | -0.015 |
| 20250729 | -1.238 | +0.091 | +0.208 | -0.044 | +0.098 |
| 20250731 | -0.885 | +0.155 | +0.119 | -0.034 | +0.009 |
| 20260527 | -1.490 | +0.246 | +0.310 | -0.161 | -0.003 |
| 20260529 | -2.003 | +0.523 | +0.293 | -0.133 | -0.027 |
| 20260602 | -0.944 | +0.180 | +0.103 | -0.031 | -0.007 |
| 20260606 | -0.869 | +0.154 | +0.250 | +0.188 | +0.314 |
| 20260608 | -1.463 | +0.337 | +0.137 | -0.187 | -0.009 |
| 20260609 | -0.836 | +0.222 | +0.209 | -0.096 | -0.020 |
| 20260611 | -0.884 | +0.150 | +0.057 | -0.218 | +0.023 |
| 20260615 | -0.521 | +0.122 | +0.032 | -0.109 | +0.007 |
| 20260617 | -1.170 | +0.287 | +0.185 | -0.132 | -0.029 |
| 20260622 | -1.087 | +0.222 | +0.214 | -0.089 | 0 |
| 20260629 | -0.557 | +0.026 | +0.044 | -0.020 | +0.012 |

Note: $\Delta\Psi_{PEP,12}^{stem-leaf}$in this table denotes the organ-mismatch shift (stem-construct minus leaf-axis); the bare ${\Delta\Psi}_{PEP,12}$ used in main-text Table 1 and Fig. 2b denotes the cross-algorithm difference (NewXylem − Cavitools).

Supplementary figures：

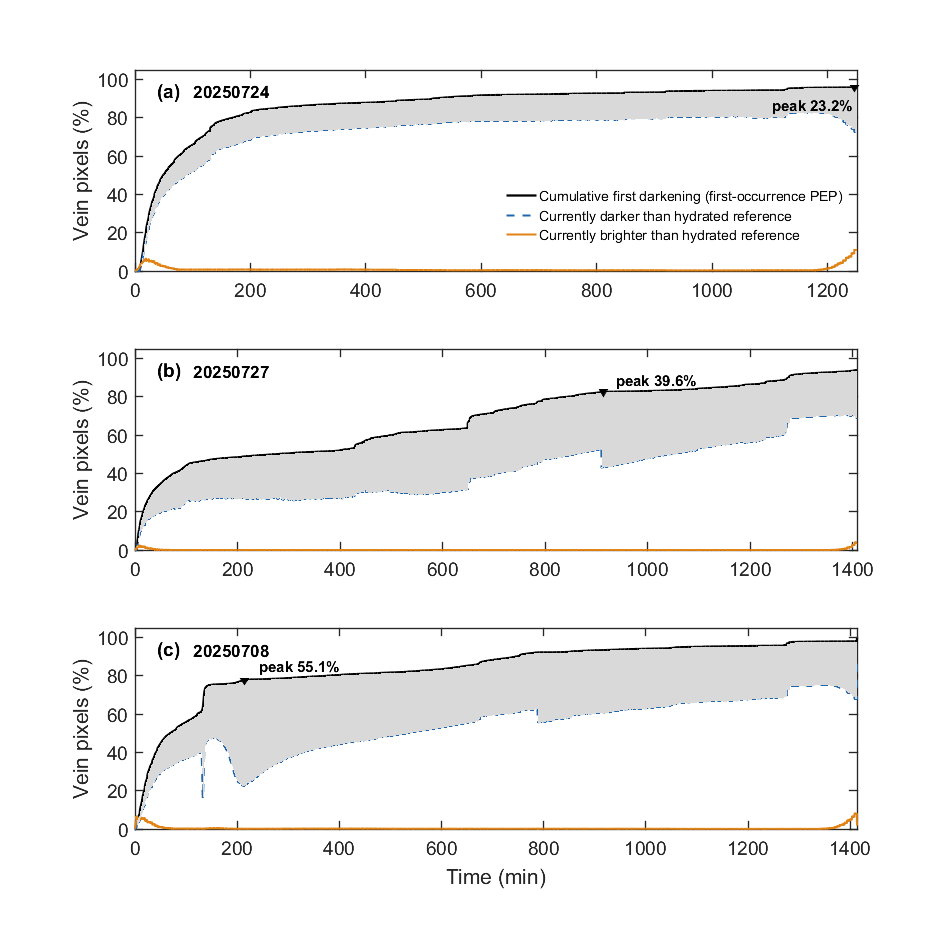

**Fig. S1. First-occurrence accounting in three representative dehydration runs.** (a–c) Line identities are given in the panel legend: the black solid line is the cumulative proportion of vein pixels recorded as darkened at least once since chamber closure (first-occurrence accounting; non-decreasing by construction), the blue dashed line is the proportion of vein pixels currently darker than the hydrated reference frame, and the orange line is the proportion currently brighter than the reference frame. The shaded band between the black and blue lines comprises pixels that were recorded upon their first darkening but are no longer classified as dark, reflecting partial greyscale recovery at the threshold boundary. The annotated peak is the maximum width of this band, i.e. the largest fraction of vein pixels (%) that had crossed the darkening threshold at their first darkening event but are no longer classified as dark at that time, quantifying the maximum extent of threshold-boundary slippage within a run. Three representative runs, same as Fig. 1: 2025-07-24 (a), 2025-07-27 (b), 2025-07-08 plant 1 (c).

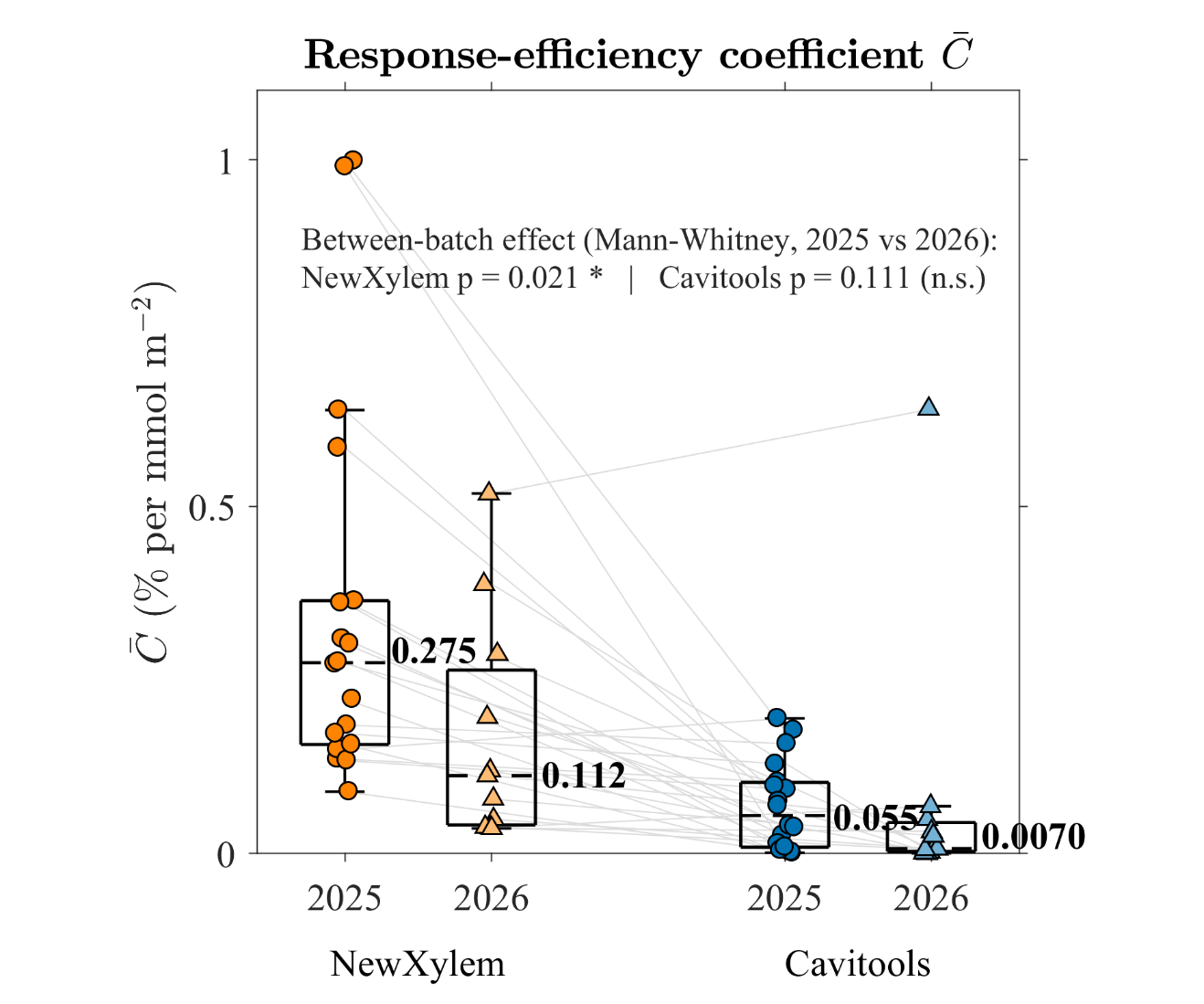

**Fig. S2. Distribution of daily coupling coefficients** $\bar{C}$ **for NewXylem and Cavitools across all 29 paired measurement runs, grouped by algorithm, with the between-batch test annotated.** Box plots (median, interquartile range and 1.5-IQR whiskers) of the daily coupling coefficient $\bar{C}$ — the slope linking optically detected embolism to cumulative water loss (PEP = $\Phi=\bar{C}\cdot\Delta W_{\Omega}+b$) — for NewXylem (orange; left pair) and Cavitools (blue; right pair); within each pair, the left box is the 2025 main batch (n = 18, circles) and the right box is the 2026 supplementary batch (n = 11, triangles, lighter shading). Grey lines connect the two algorithms measured on the same run; bold numeric labels give group medians. The between-batch test (Mann–Whitney on daily $\bar{C}$, 2025 vs 2026: NewXylem p = 0.021, Cavitools p = 0.111, n.s.) is annotated at the top left: because plant age, cohort and instrument generation are confounded between batches, absolute $\bar{C}$ values are not comparable across batches; only the within-batch, cross-pipeline contrast is interpretable (see SI 1 §10.6). The corresponding within-batch, cross-pipeline tests are shown in main-text Fig. 2a.

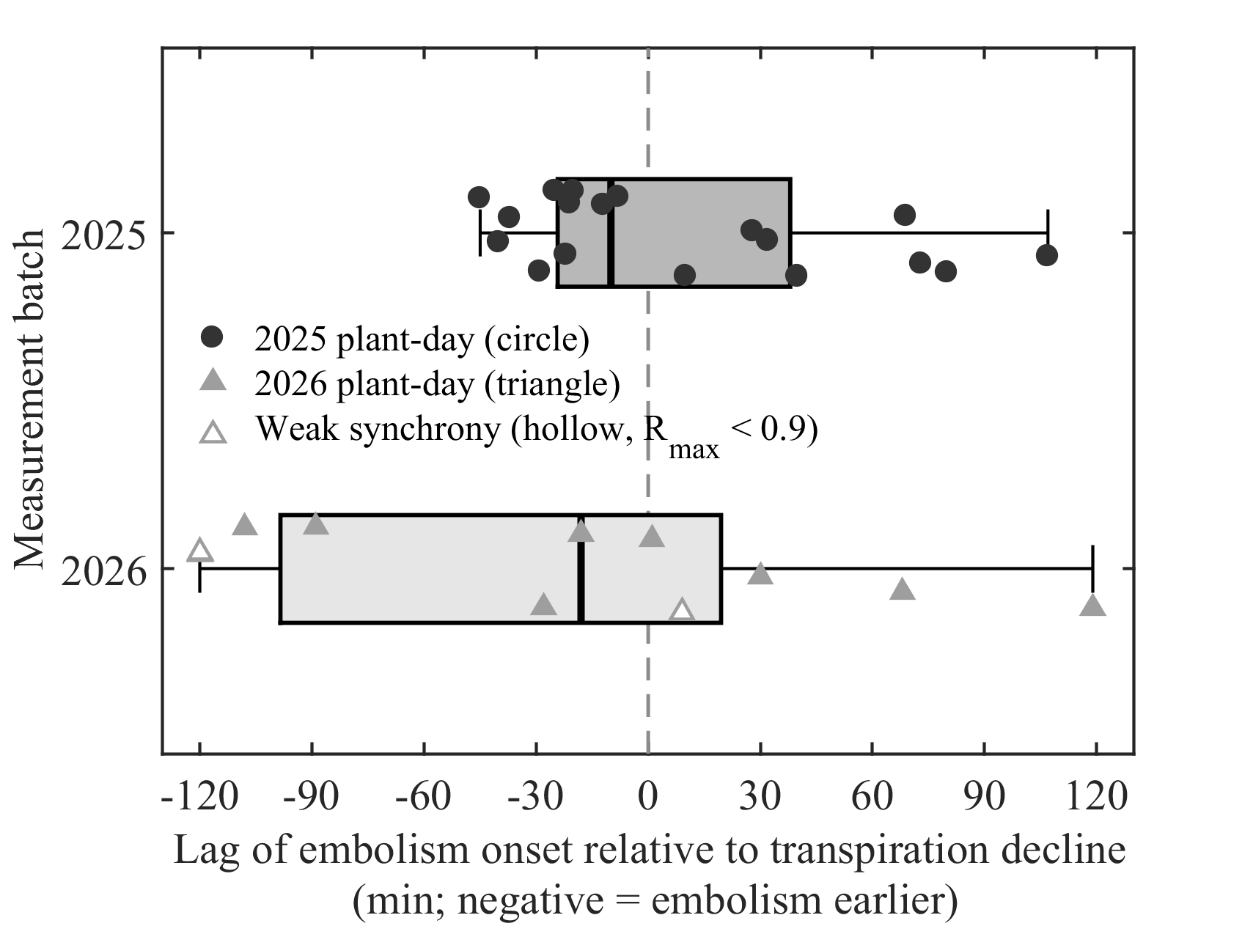

**Fig. S3. Cross-correlation time lag between embolism onset and transpiration decline.** One dot per plant-run in two batch rows: 2025 batch (top, dark grey circles, n = 18, 5-min sampling) and 2026 batch (bottom, light grey triangles, n = 11, 1-min sampling); dots are jittered vertically within each row to avoid overlap. On each row, the horizontal box marks the batch IQR (Q1–Q3) with whiskers extending to 1.5×IQR (adjacent values), and the thick vertical line inside the box marks the batch median; the dashed grey line marks zero lag. The lag $\Delta t$ (min) is defined as $\arg\max_{\tau}\text{Corr}[E_{\Omega}(t),(100-\Phi)(t+\tau)]$, estimated by cross-correlation within the validation window: $\Delta t$ > 0 indicates that the decline of optically patent tissue (embolism onset) lags the decline of transpiration, and negative $\Delta t$ that embolism onset precedes transpiration decline. Hollow markers denote plant-runs with weak synchrony (peak correlation *r*_max_ < 0.9: 20260529, 20260615, 20260617). Median $\Delta t$ = −10.0 min (IQR −24.2–38.0 min) in 2025 and −18.0 min (IQR −98.5–19.5 min, range −120 to +119 min) in 2026; median *r*_max_ = 0.988 (2025) and 0.970 (2026). Negative lags indicate that the decline in optically patent tissue precedes, or is synchronous with, the decline in transpiration. Full statistics: SI 1 §10.7.

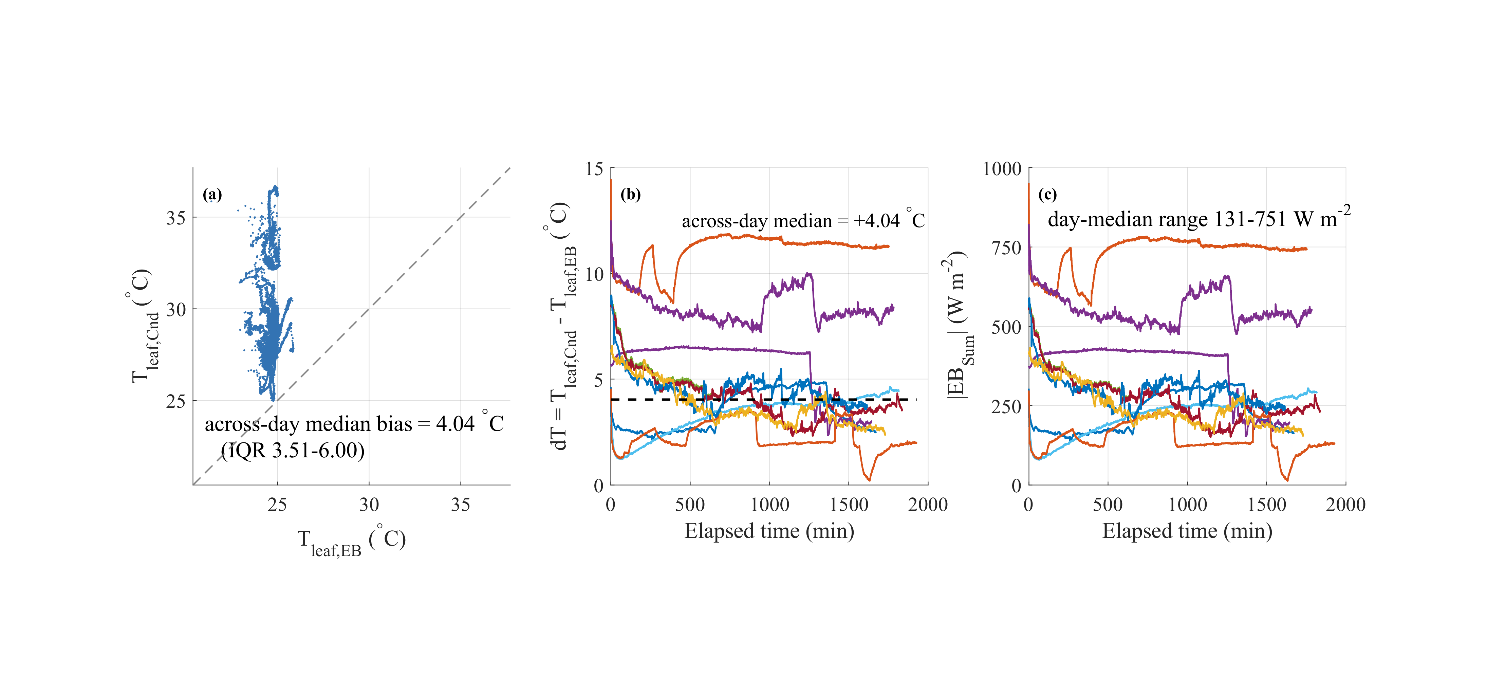

**Fig. S4. Energy-balance diagnostics of the 2026 batch (second-generation PLCM configuration).** (a) Chamber-measured leaf temperature (T_leaf,Cnd_) versus energy-balance-estimated leaf temperature (T_leaf,EB_) across all 1-min records of the 11 plant-runs; dashed line, 1:1. (b) Per-record bias dT = T_leaf,Cnd_ − T_leaf,EB_ versus elapsed time (one line per plant-run); dashed horizontal line, batch median (+4.04 °C). (c) Absolute energy-balance residual |EB_Sum_| versus elapsed time. Batch summary: median dT = 4.04 °C (IQR 3.51–6.00 °C; maximum run-median 11.39 °C); |EB_Sum_| run-median range 131–751 W m⁻². Substituting energy balance for measured leaf temperature is infeasible in this system, which motivated the leaf-temperature probe of the second-generation configuration.

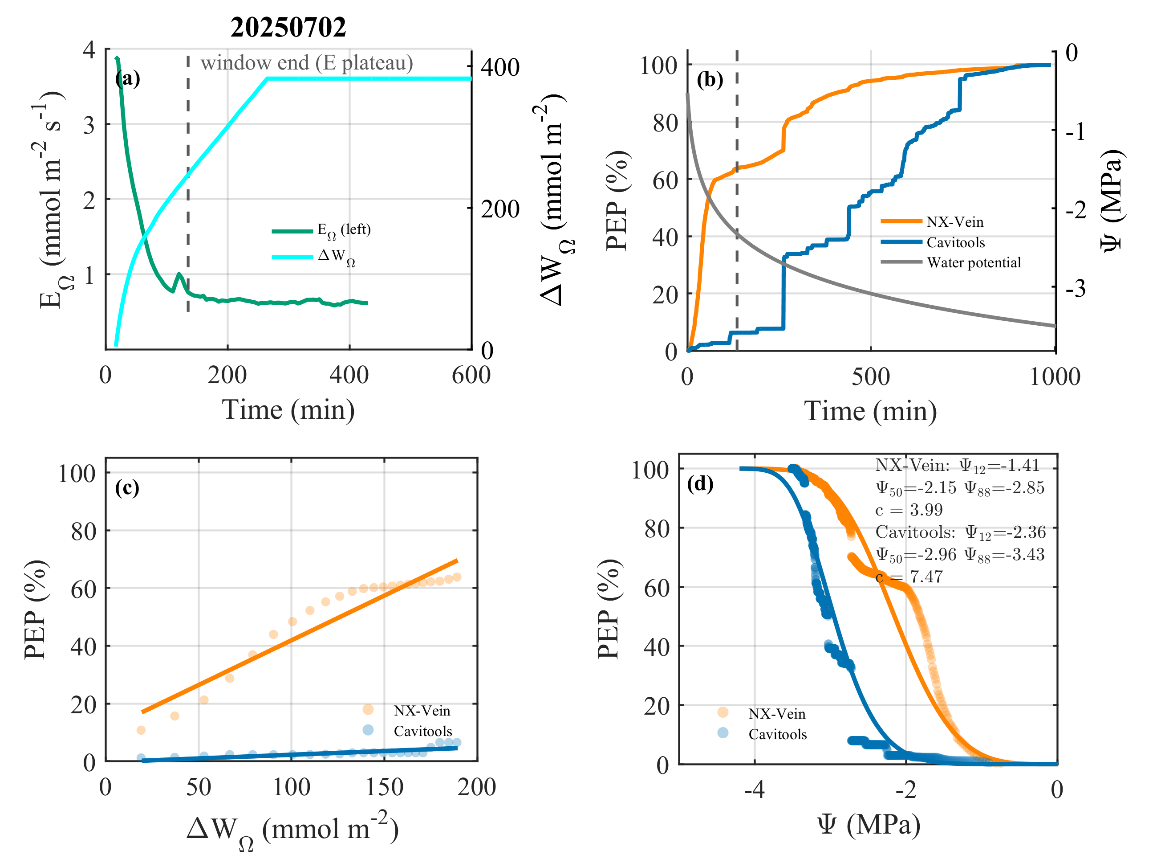

**Fig. S5. Dual-algorithm optical embolism analysis for *Triadica sebifera* on 2025-07-02.** (a) Transpiration rate $E_{\Omega}$ (green, left axis) and cumulative water loss $\Delta W_{\Omega}$ (cyan solid, right axis) versus time since chamber closure; the vertical dashed line marks the end of the analysis window (E plateau). (b) Optically measured embolism percentage (PEP, %) versus time for NewXylem (orange) and Cavitools (blue; *k*-normalized), with synchronous leaf water potential $\Psi$ (grey solid, right axis). (c) PEP versus $\Delta W_{\Omega}$ within the dehydration window, with linear fits; annotated values are the coupling coefficient $\bar{C}$ and R^2^ for each pipeline. (d) Vulnerability curve: PEP against $\Psi$ (MPa; negative values, 0 at right); symbols are 10-s interval measurements, solid lines are Weibull fits; annotated values are $\Psi_{PEP,12}$/$\Psi_{PEP,50}$/$\Psi_{PEP,88}$ and the Weibull shape parameter c.

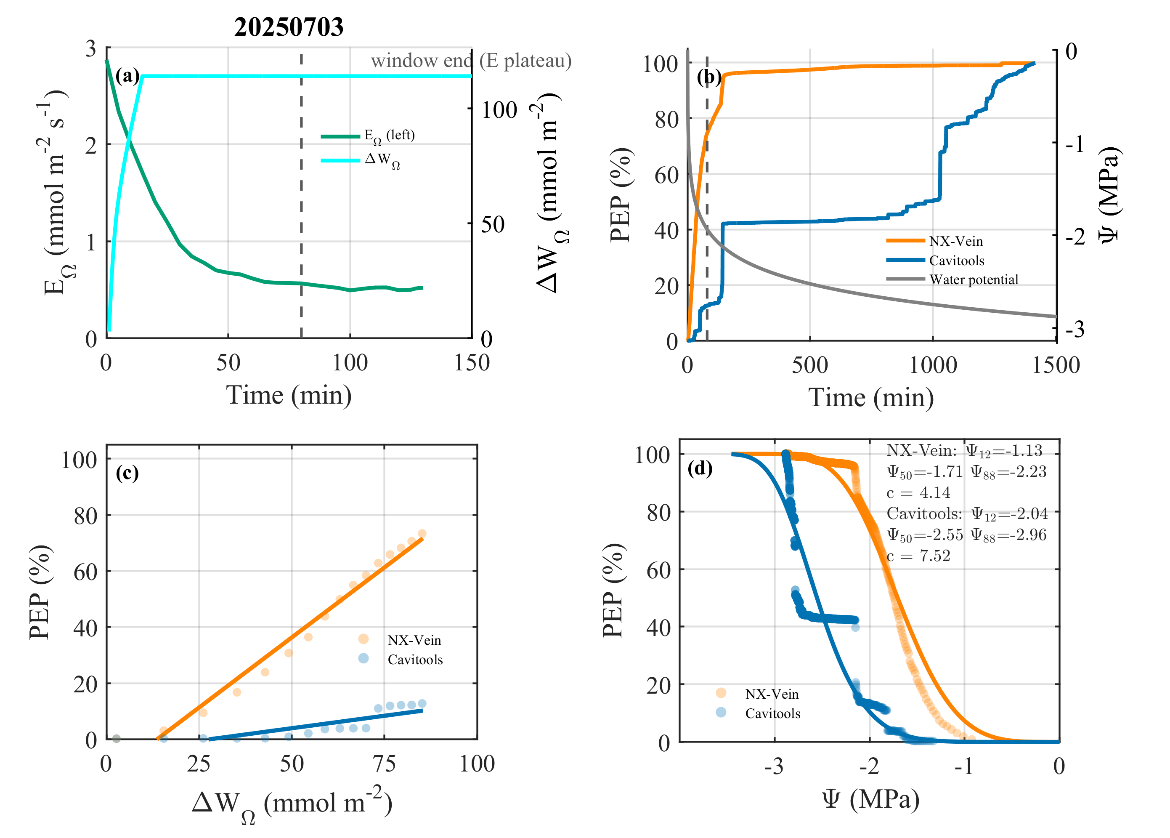

**Fig. S6. Dual-algorithm optical embolism analysis for *Triadica sebifera* on 2025-07-03.** All panels and annotations are as in Fig. S5, differing only in the measurement date (2025-07-03).

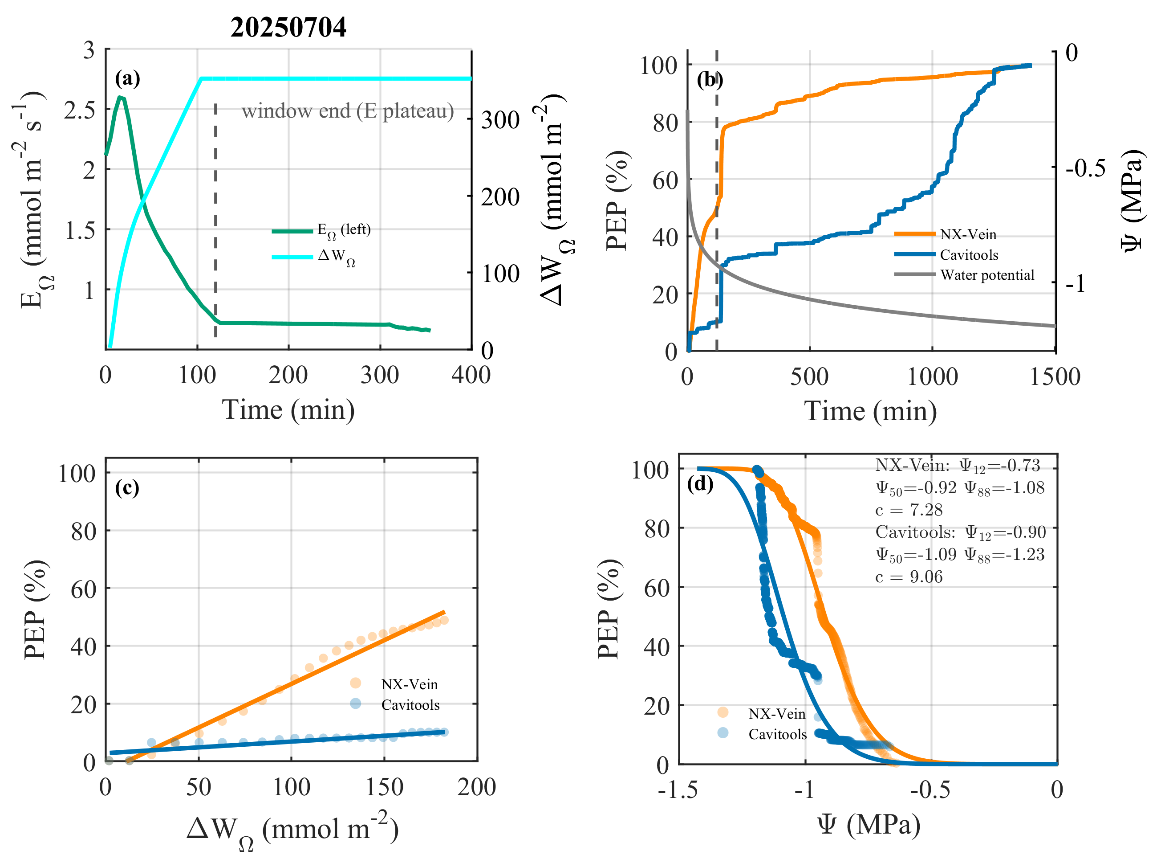

**Fig. S7. Dual-algorithm optical embolism analysis for *Triadica sebifera* on 2025-07-04.** All panels and annotations are as in Fig. S5, differing only in the measurement date (2025-07-04).

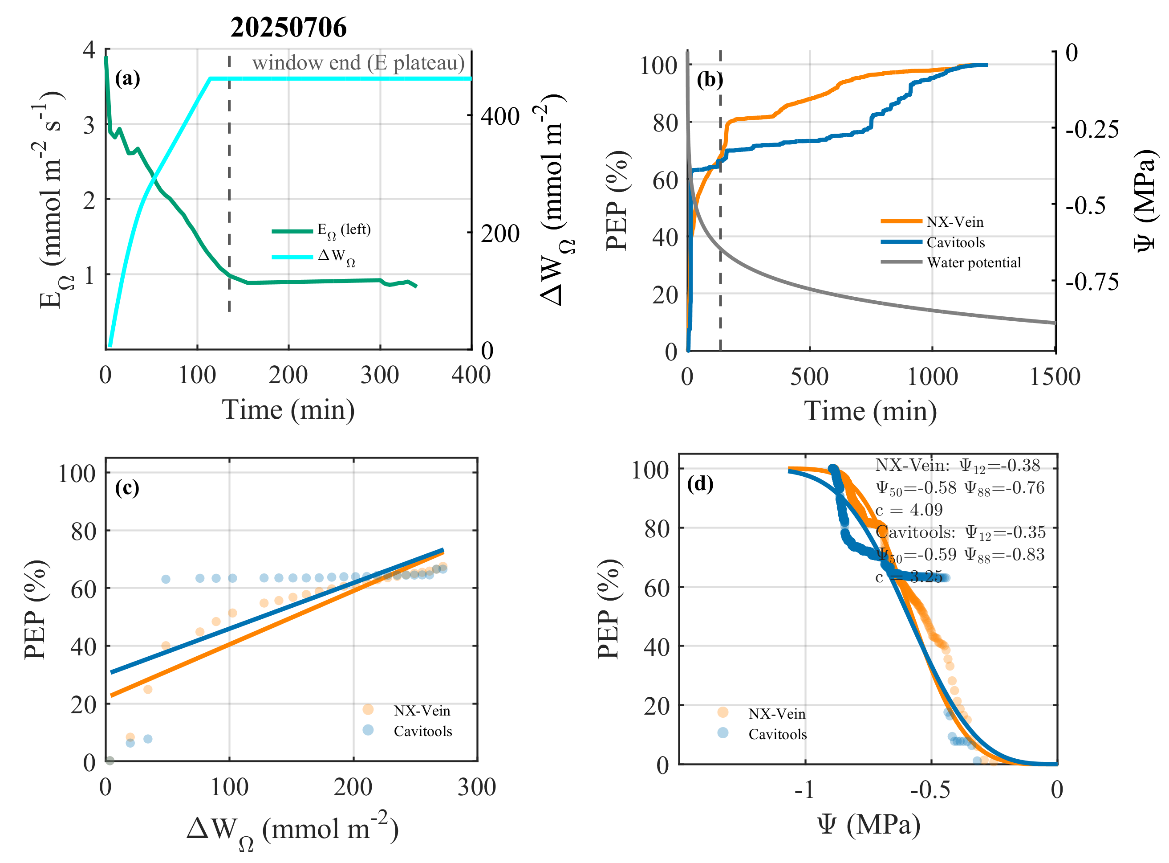

**Fig. S8. Dual-algorithm optical embolism analysis for *Triadica sebifera* on 2025-07-06.** All panels and annotations are as in Fig. S5, differing only in the measurement date (2025-07-06).
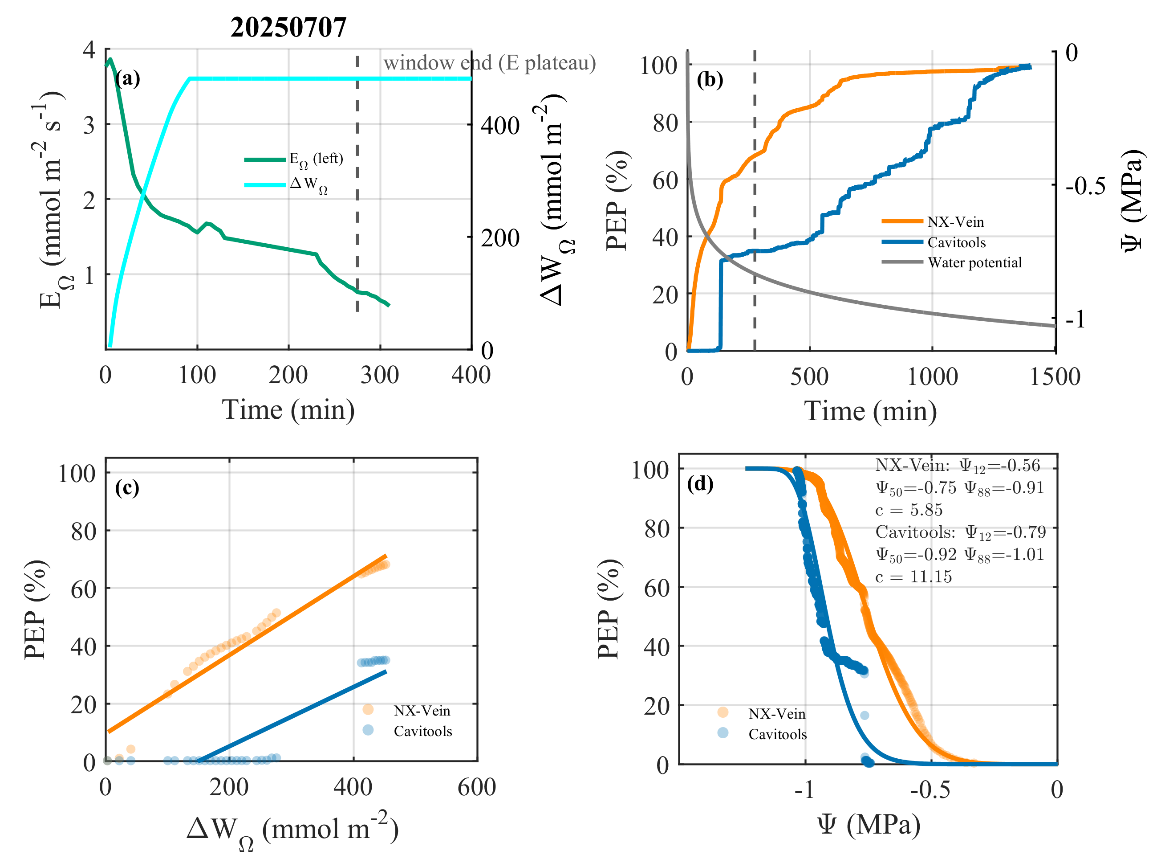

**Fig. S9. Dual-algorithm optical embolism analysis for *Triadica sebifera* on 2025-07-07.** All panels and annotations are as in Fig. S5, differing only in the measurement date (2025-07-07).

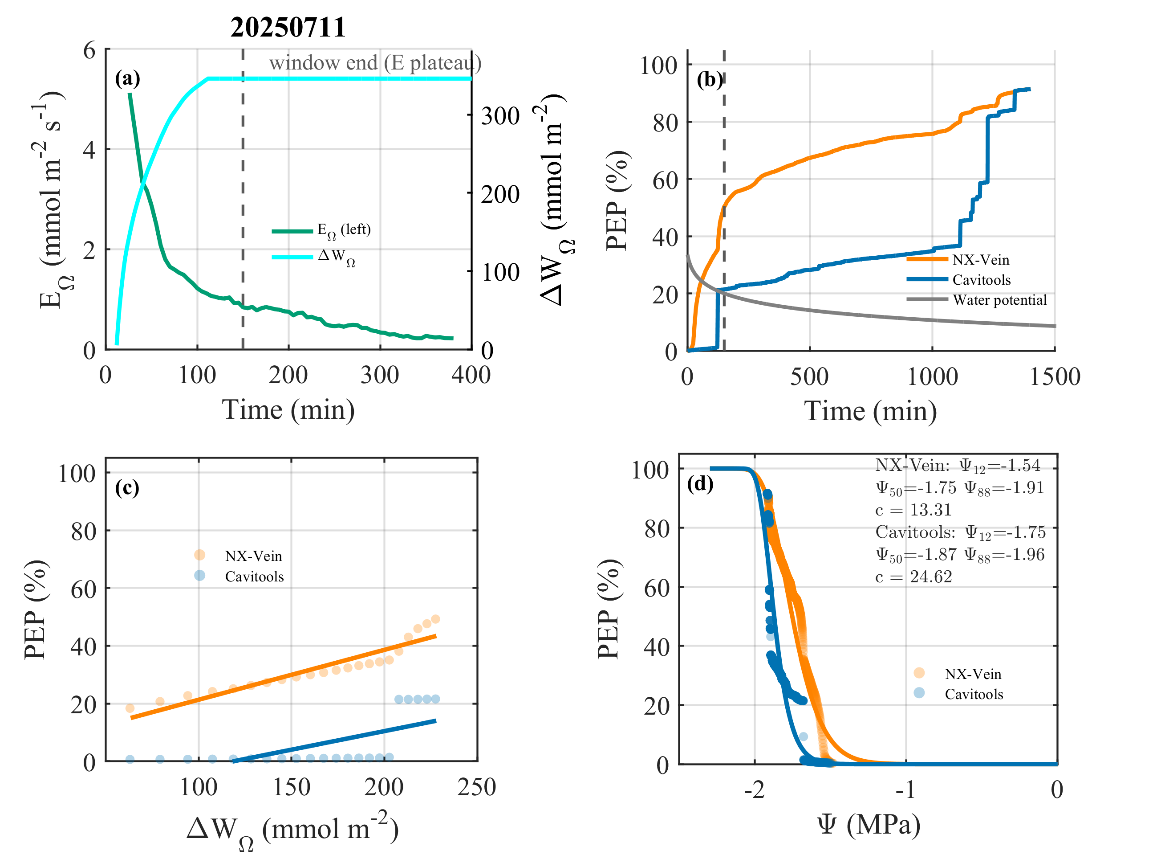

**Fig. S10.** **Dual-algorithm optical embolism analysis for *Triadica sebifera* on 2025-07-11.** All panels and annotations are as in Fig. S5, differing only in the measurement date (2025-07-11).

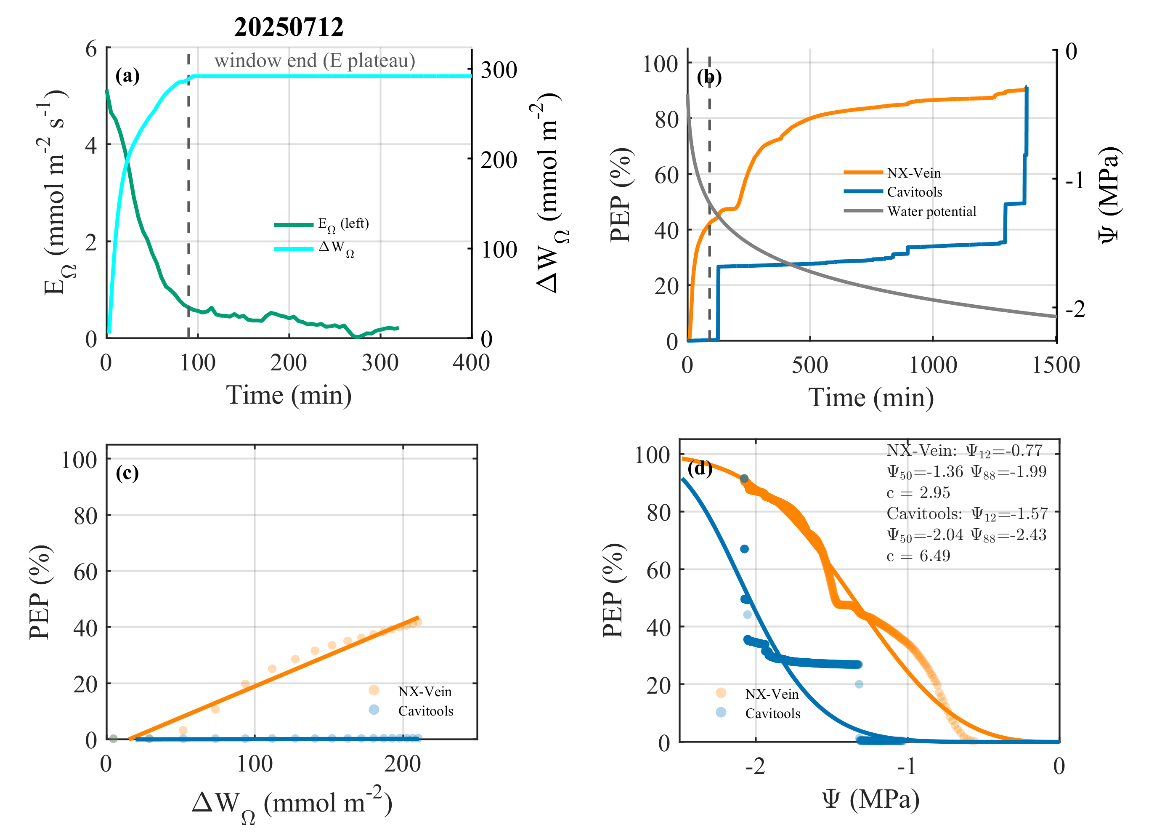

**Fig. S11.** **Dual-algorithm optical embolism analysis for *Triadica sebifera* on 2025-07-12.** All panels and annotations are as in Fig. S5, differing only in the measurement date (2025-07-12).

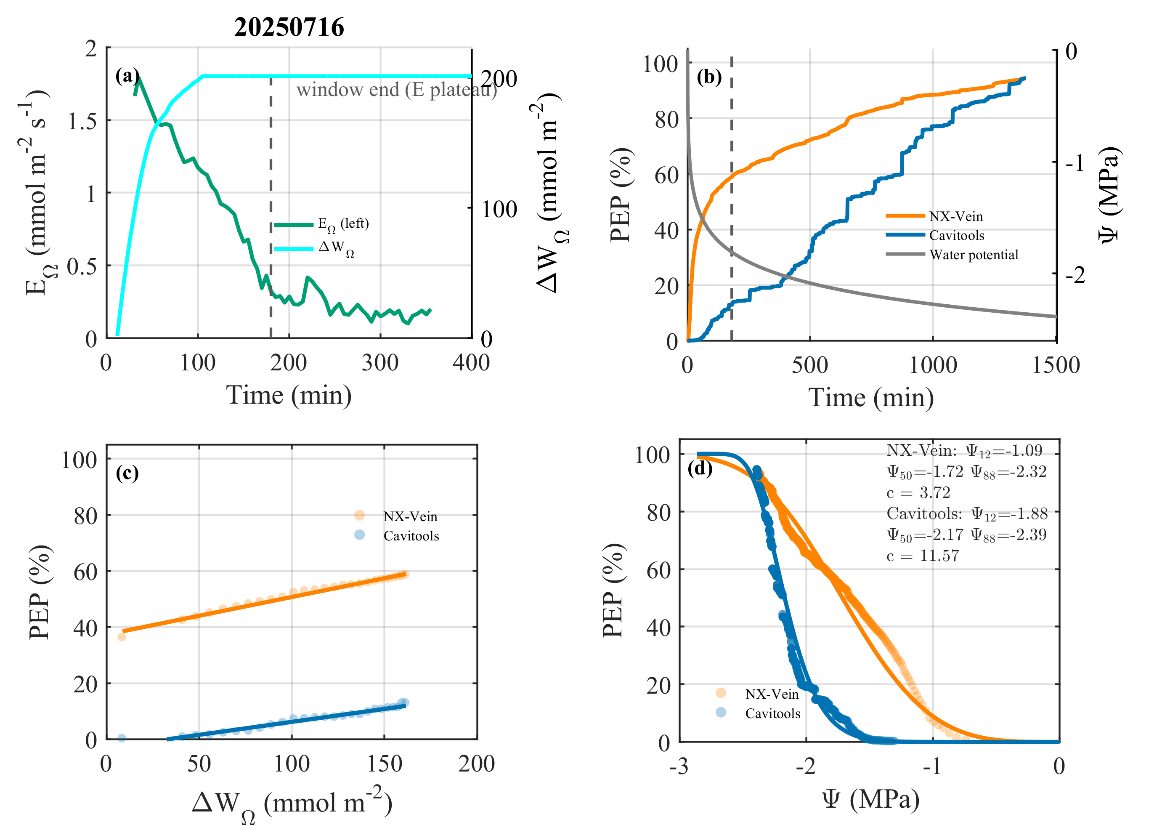

**Fig. S12.** **Dual-algorithm optical embolism analysis for *Triadica sebifera* on 2025-07-16**. All panels and annotations are as in Fig. S5, differing only in the measurement date (2025-07-16).

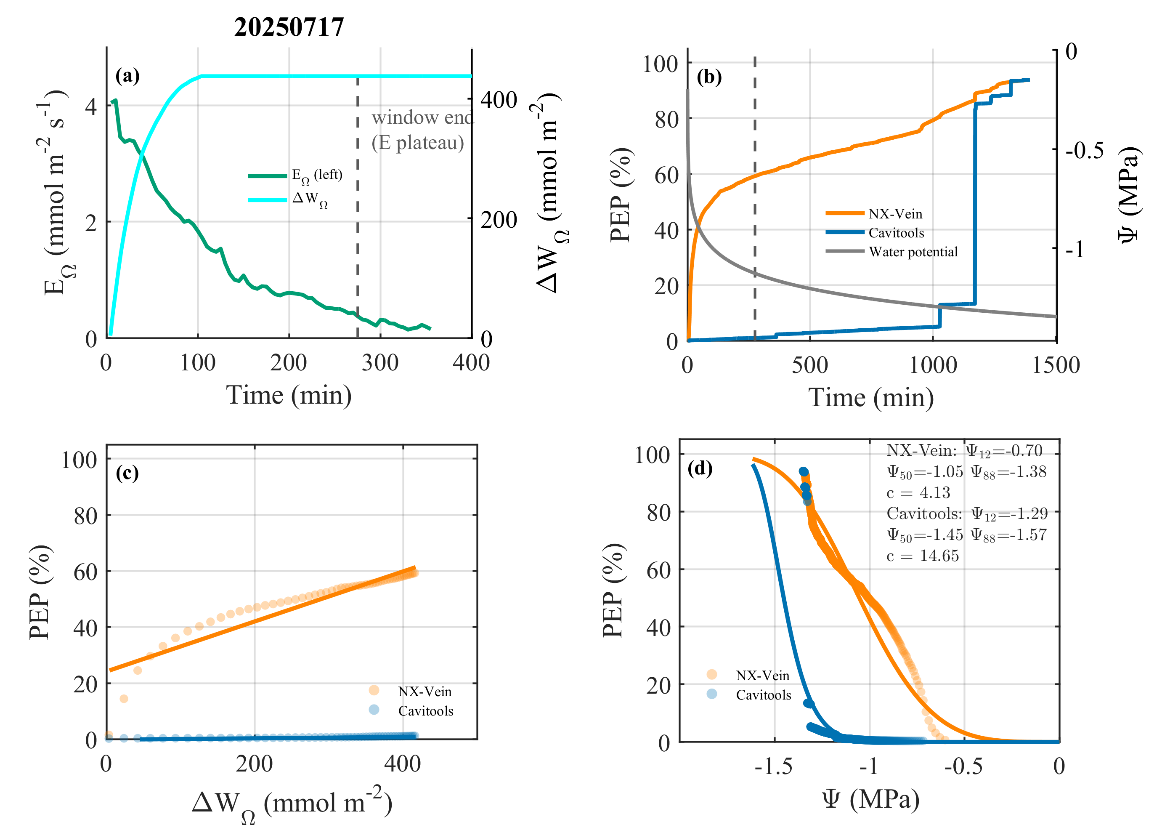

**Fig. S13.** **Dual-algorithm optical embolism analysis for *Triadica sebifera* on 2025-07-17.** All panels and annotations are as in Fig. S5, differing only in the measurement date (2025-07-17).

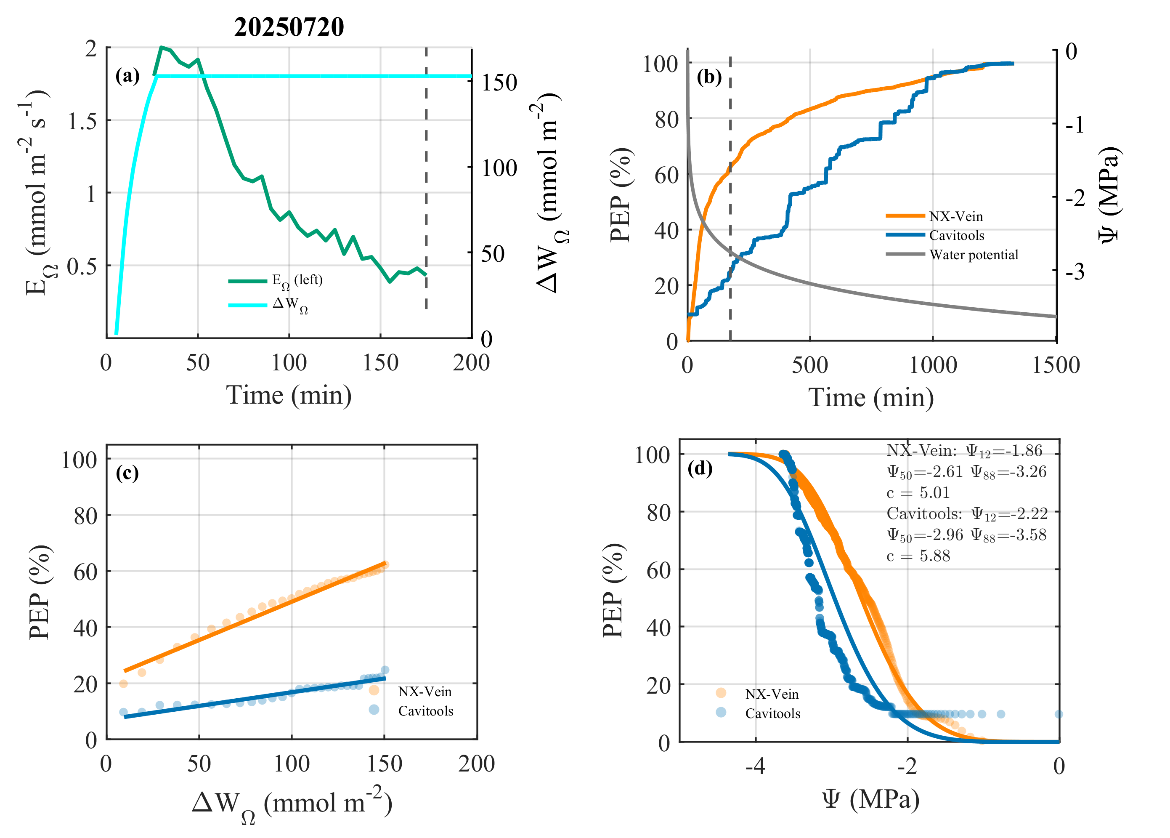

**Fig. S14.** **Dual-algorithm optical embolism analysis for *Triadica sebifera* on 2025-07-20.** All panels and annotations are as in Fig. S5, differing only in the measurement date (2025-07-20).

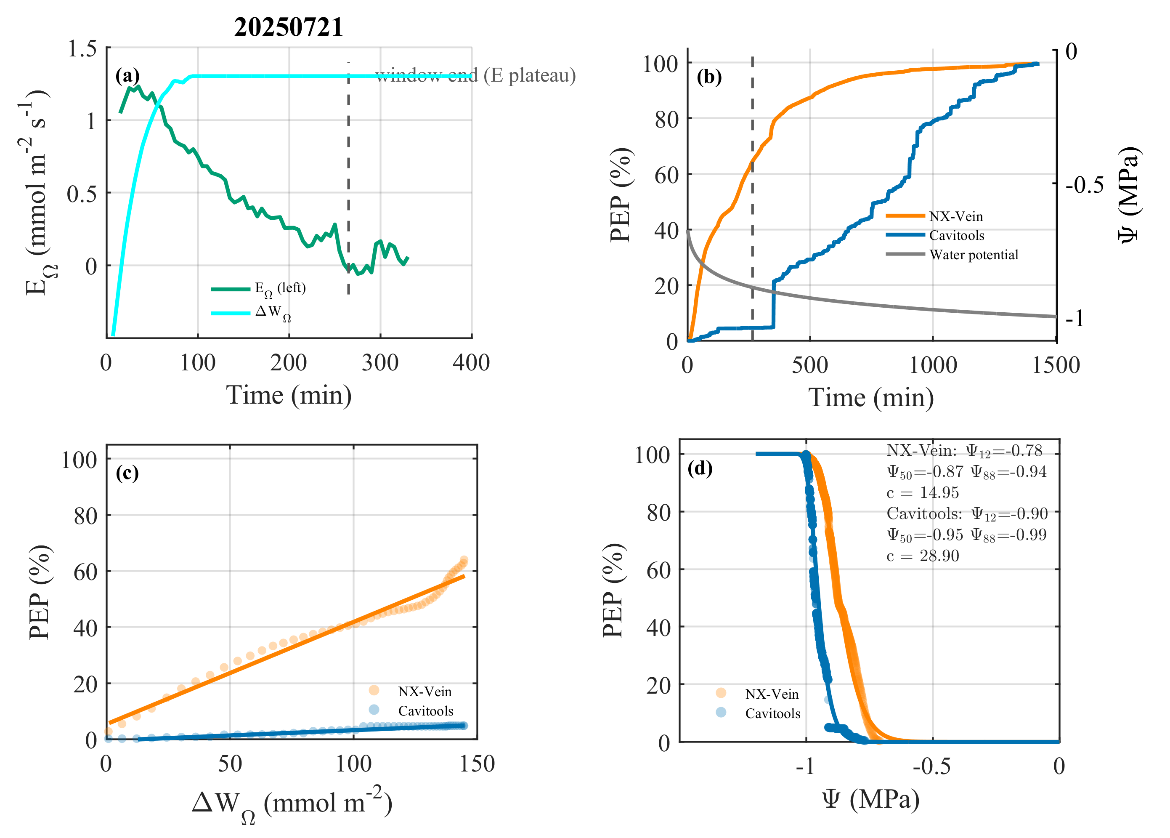

**Fig. S15.** **Dual-algorithm optical embolism analysis for *Triadica sebifera* on 2025-07-21.** All panels and annotations are as in Fig. S5, differing only in the measurement date (2025-07-21).

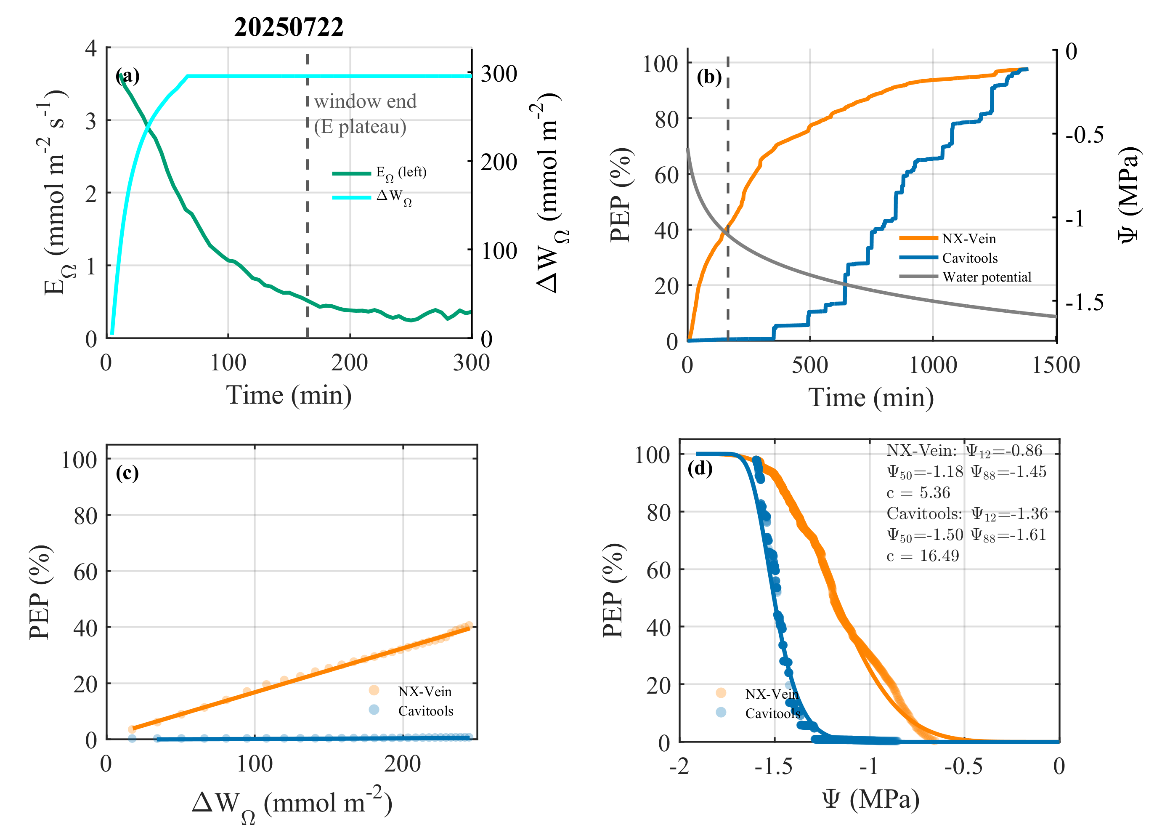

**Fig. S16.** **Dual-algorithm optical embolism analysis for *Triadica sebifera* on 2025-07-22.** All panels and annotations are as in Fig. S5, differing only in the measurement date (2025-07-22).

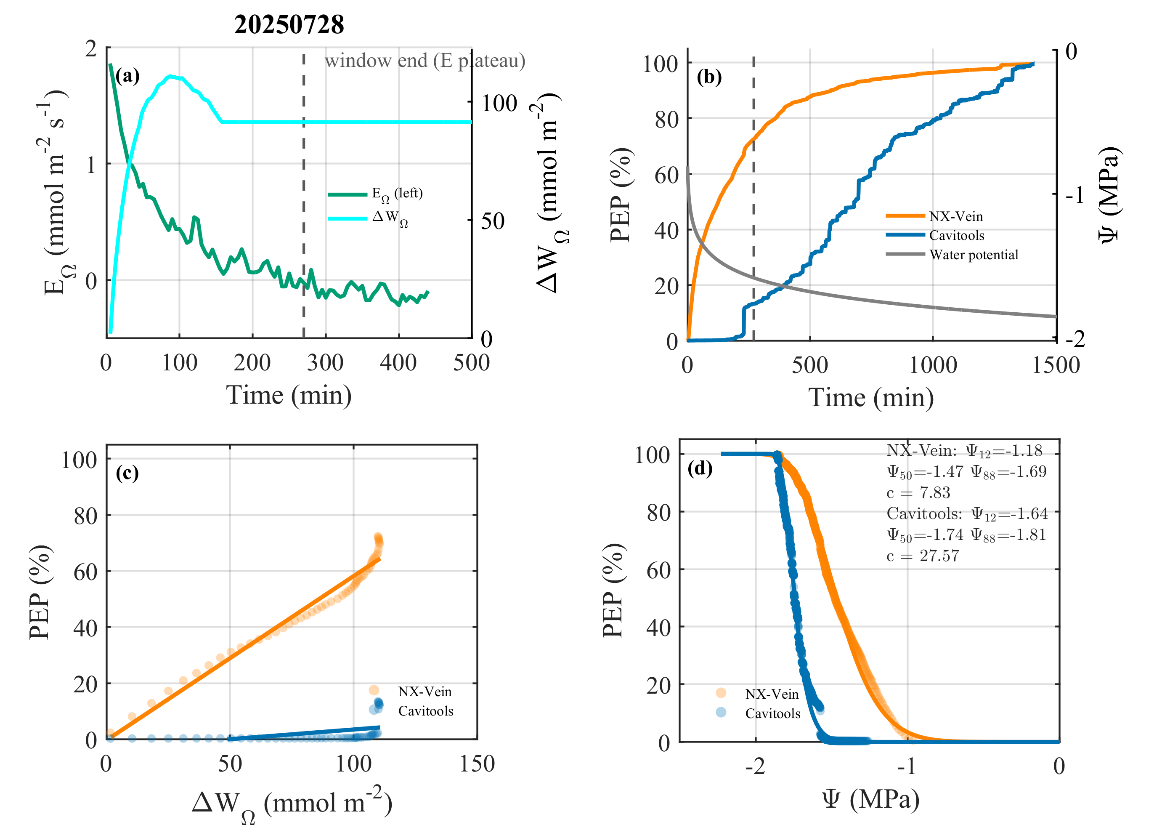

**Fig. S17.** **Dual-algorithm optical embolism analysis for *Triadica sebifera* on 2025-07-28.** All panels and annotations are as in Fig. S5, differing only in the measurement date (2025-07-28).

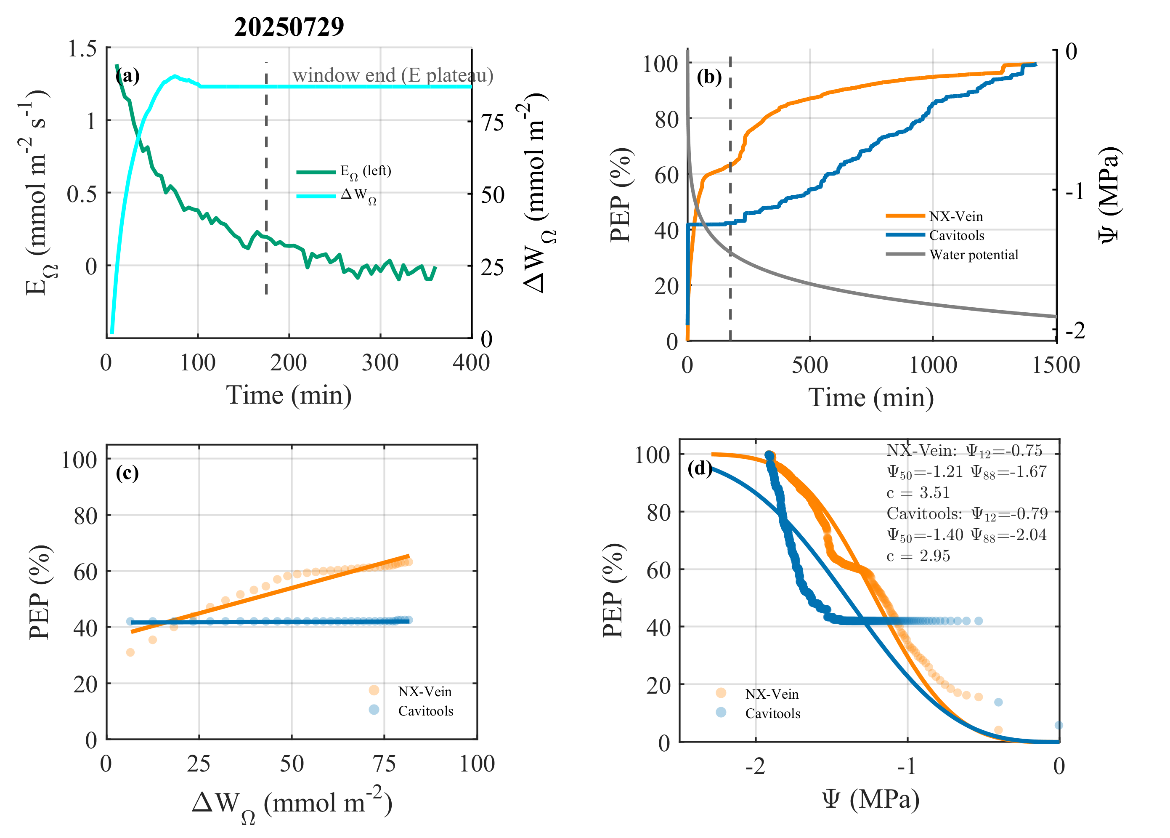

**Fig. S18.** **Dual-algorithm optical embolism analysis for *Triadica sebifera* on 2025-07-29.** All panels and annotations are as in Fig. S5, differing only in the measurement date (2025-07-29).

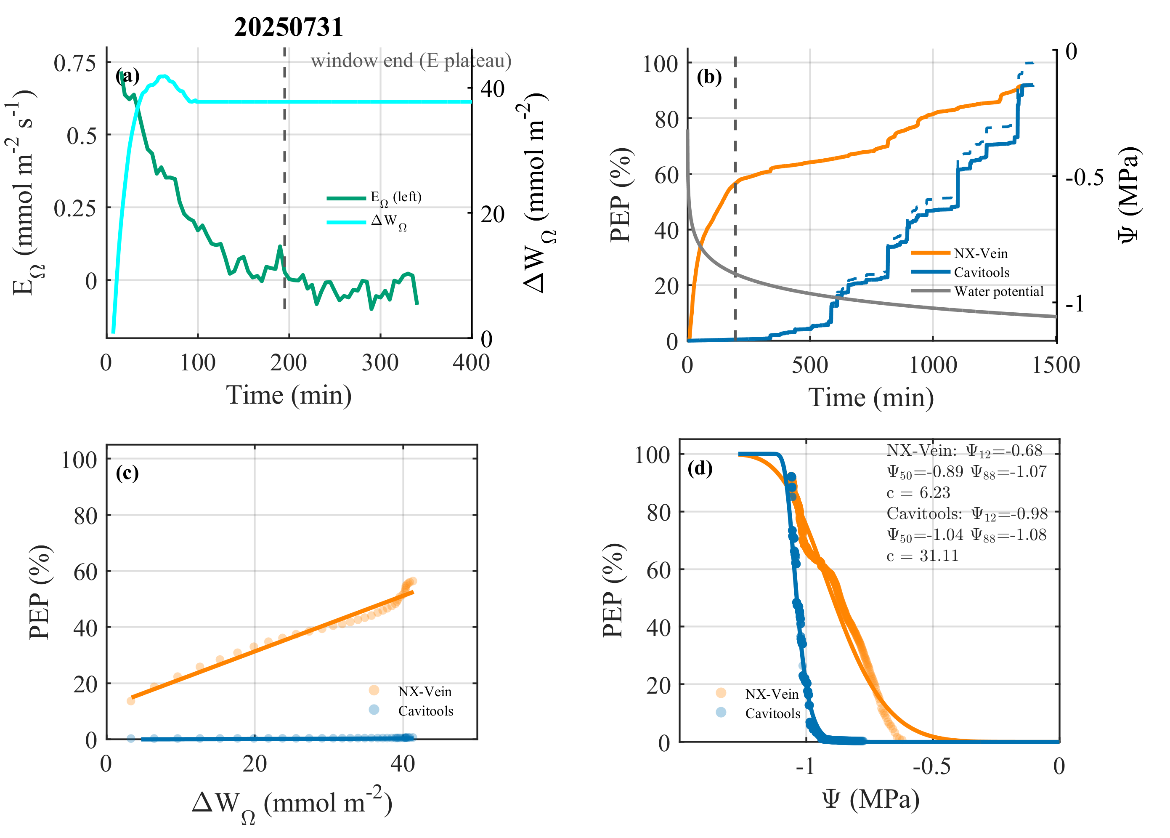

**Fig. S19.** **Dual-algorithm optical embolism analysis for *Triadica sebifera* on 2025-07-31.** All panels and annotations are as in Fig. S5, differing only in the measurement date (2025-07-31).

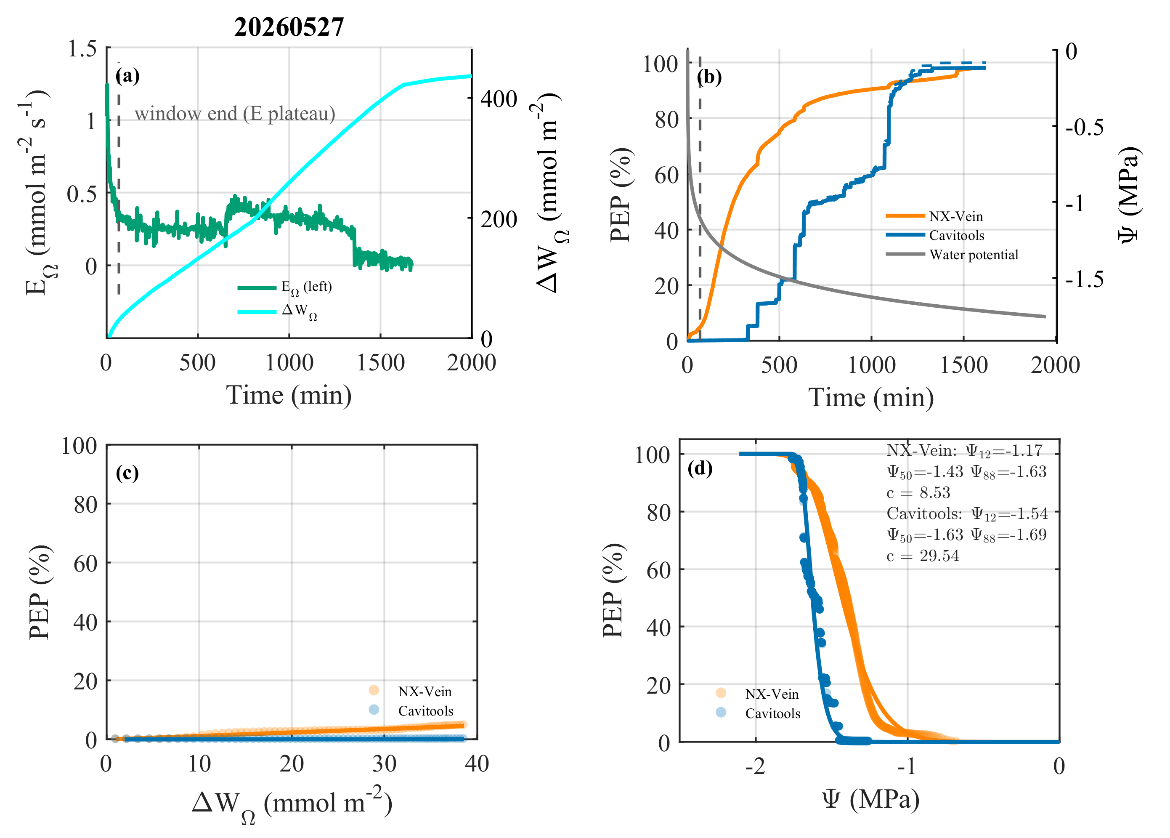

**Fig. S20.** **Dual-algorithm optical embolism analysis for *Triadica sebifera* on 2026-05-27.** All panels and annotations are as in Fig. S5, differing only in the measurement date (2026-05-27).

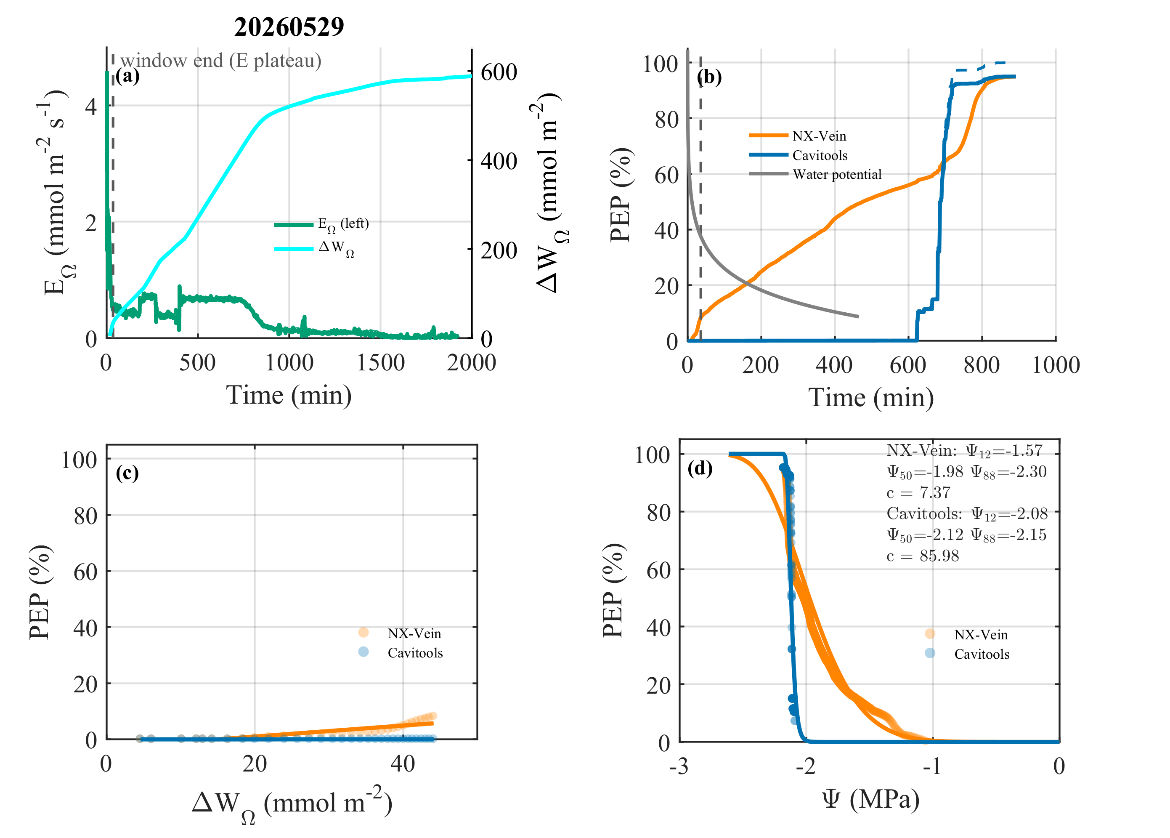

**Fig. S21.** **Dual-algorithm optical embolism analysis for *Triadica sebifera* on 2026-05-29.** All panels and annotations are as in Fig. S5, differing only in the measurement date (2026-05-29).

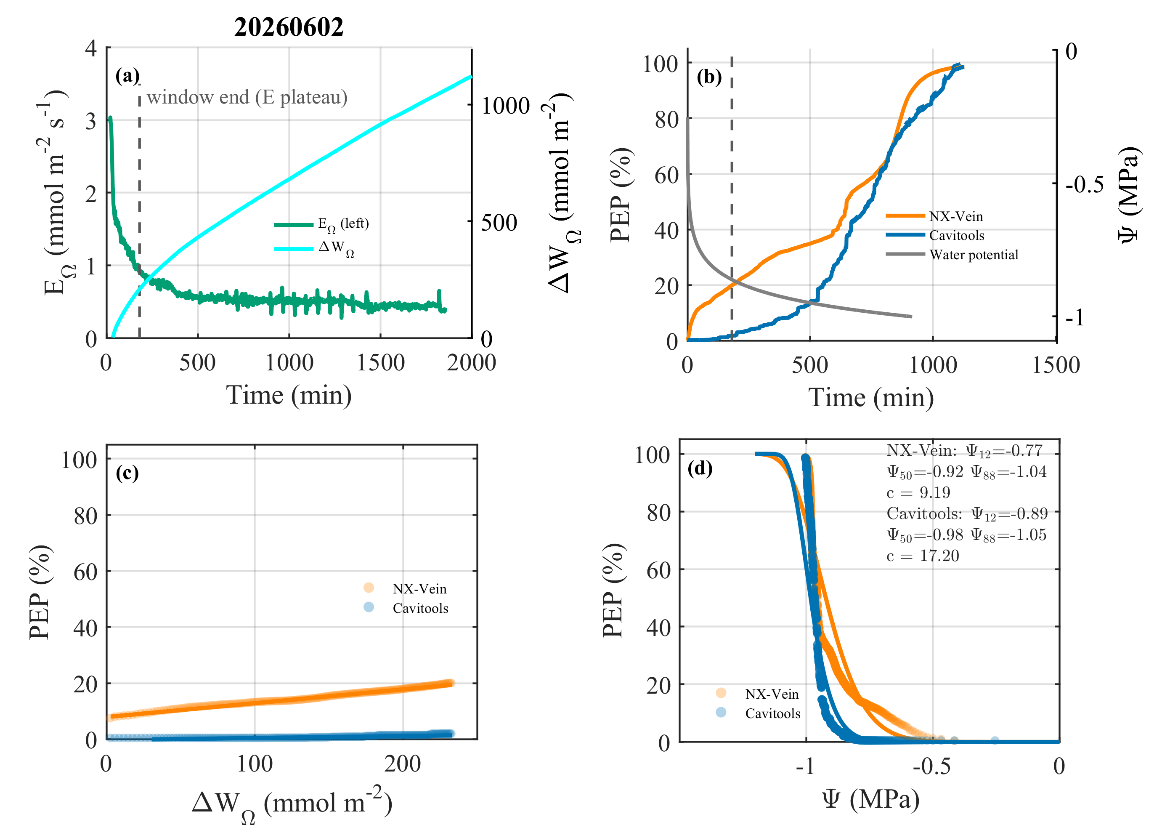

**Fig. S22.** **Dual-algorithm optical embolism analysis for *Triadica sebifera* on 2026-06-02.** All panels and annotations are as in Fig. S5, differing only in the measurement date (2026-06-02).

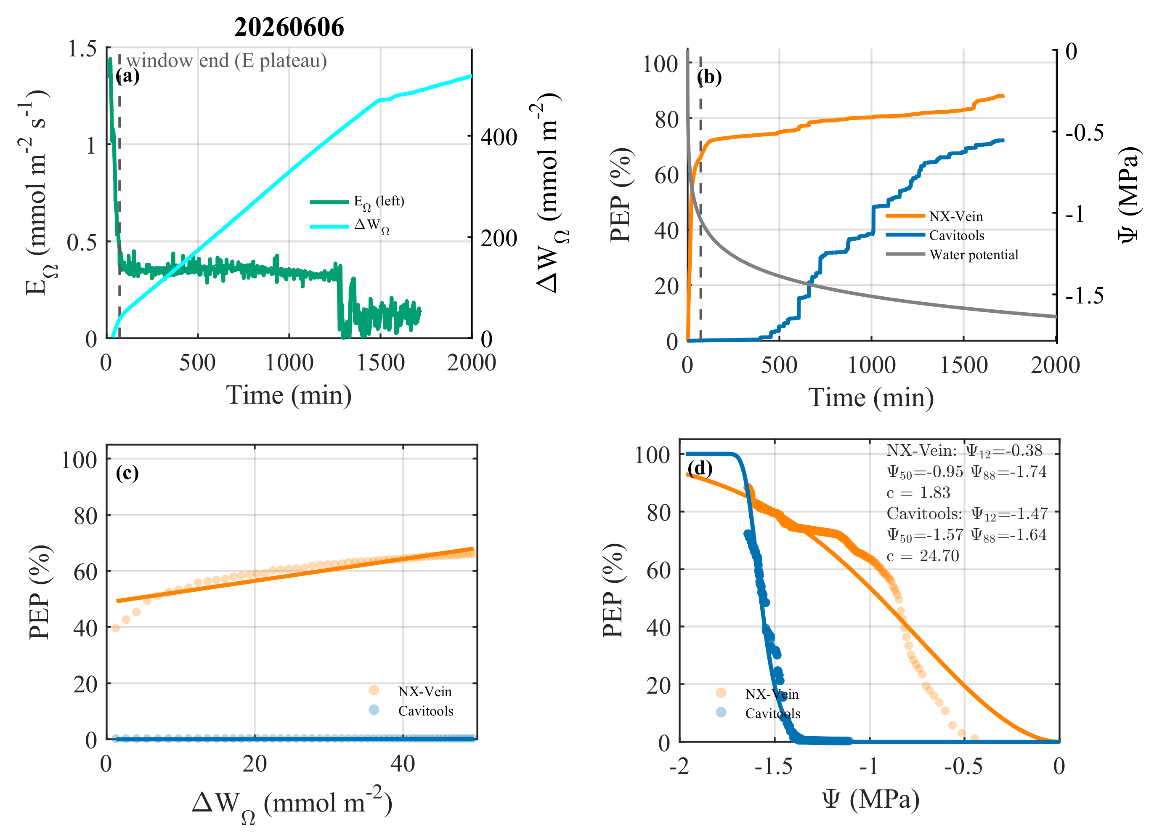

**Fig. S23.** **Dual-algorithm optical embolism analysis for *Triadica sebifera* on 2026-06-06.** All panels and annotations are as in Fig. S5, differing only in the measurement date (2026-06-06).

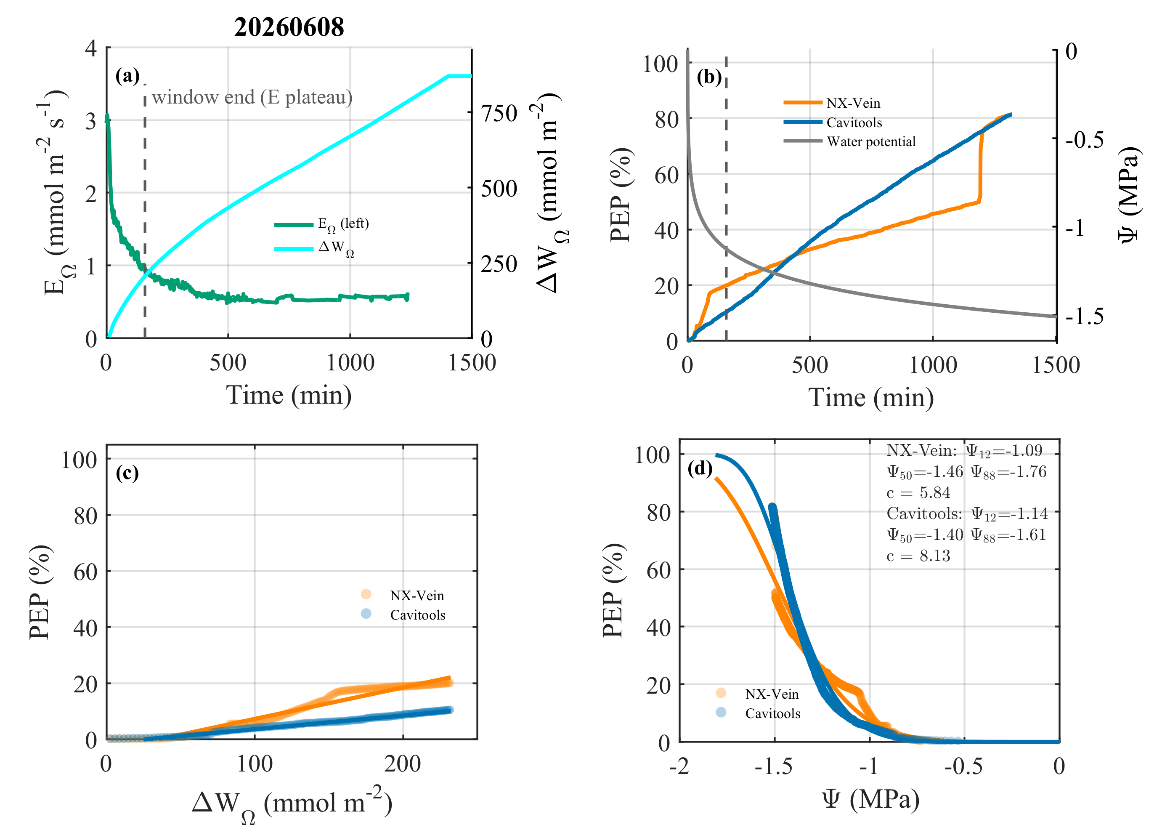

**Fig. S24.** **Dual-algorithm optical embolism analysis for *Triadica sebifera* on 2026-06-08.** All panels and annotations are as in Fig. S5, differing only in the measurement date (2026-06-08).

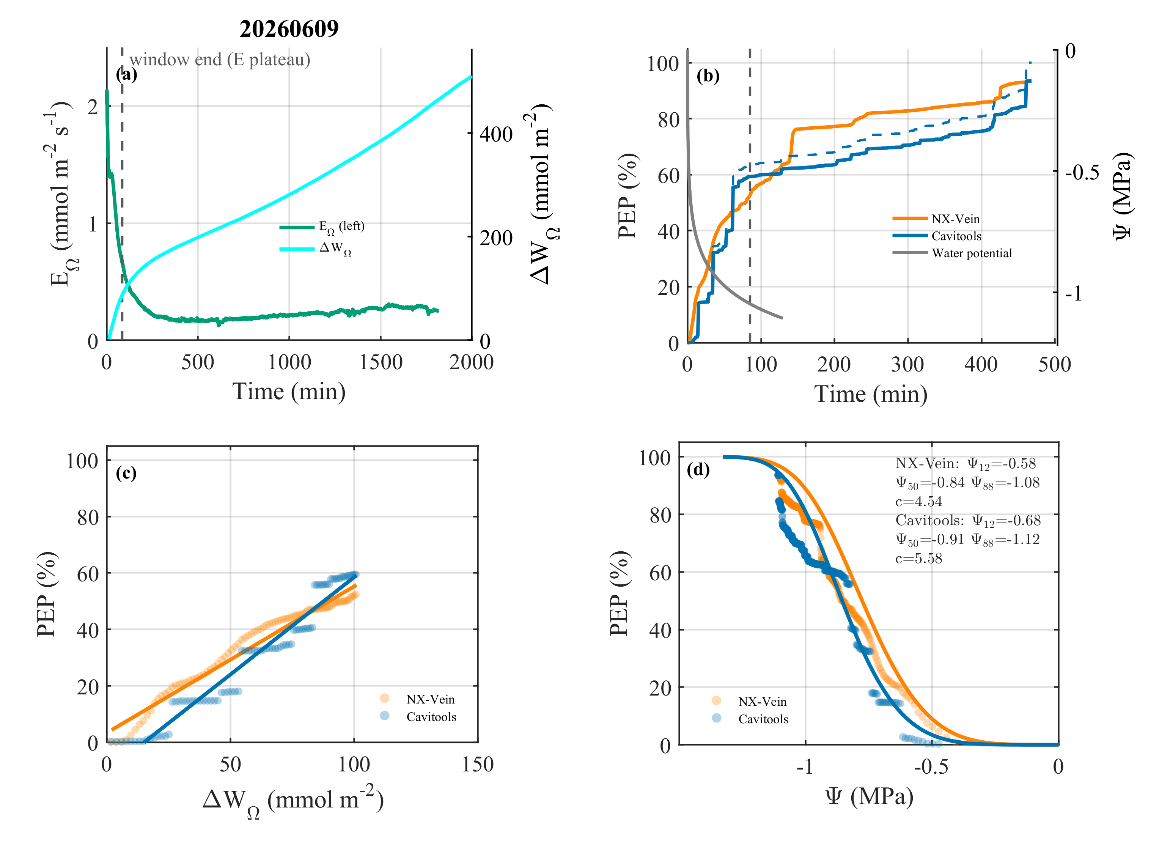

**Fig. S25.** **Dual-algorithm optical embolism analysis for *Triadica sebifera* on 2026-06-09.** All panels and annotations are as in Fig. S5, differing only in the measurement date (2026-06-09).

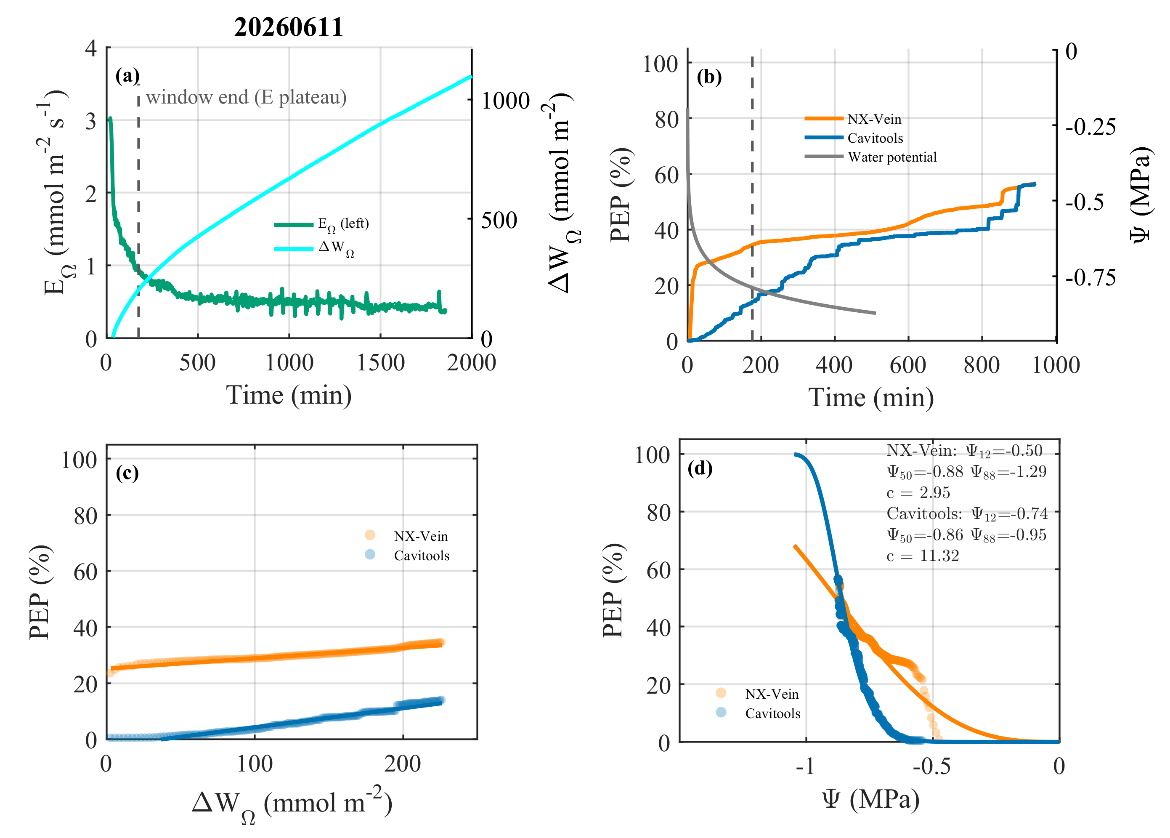

**Fig. S26.** **Dual-algorithm optical embolism analysis for *Triadica sebifera* on 2026-06-11.** All panels and annotations are as in Fig. S5, differing only in the measurement date (2026-06-11).

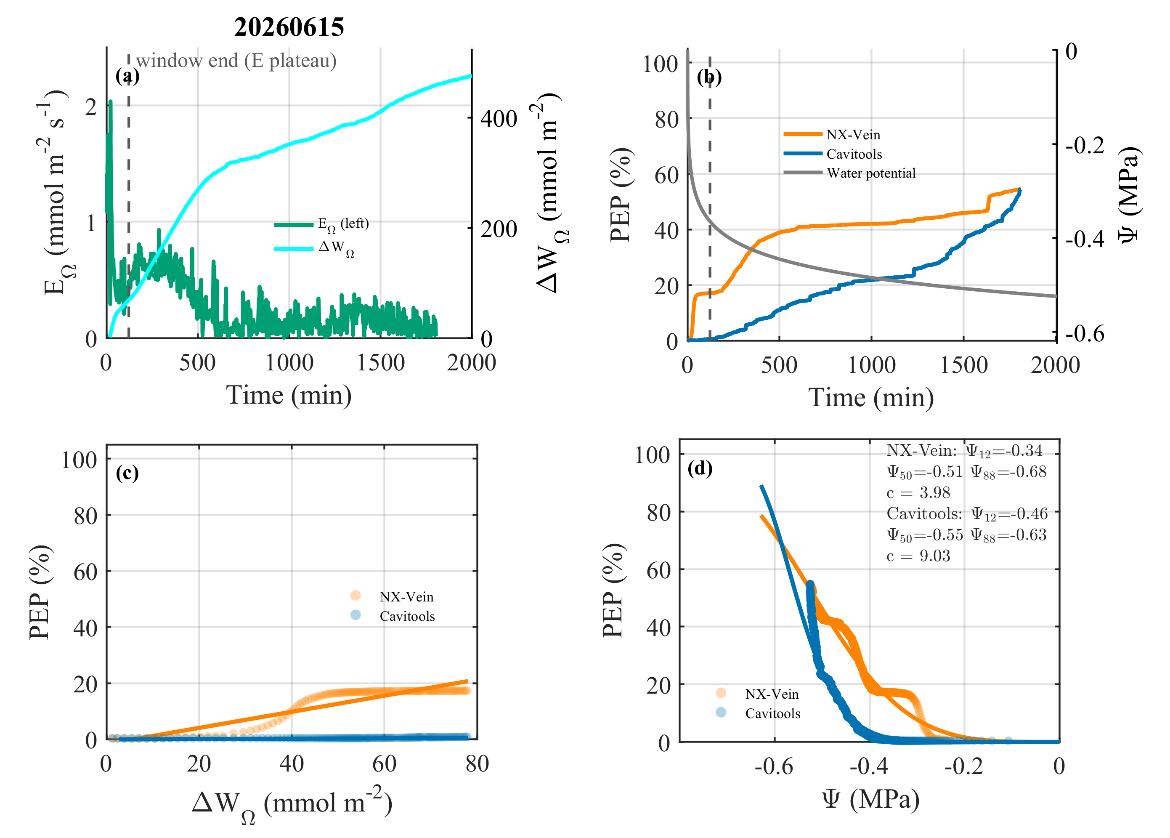

**Fig. S27.** **Dual-algorithm optical embolism analysis for *Triadica sebifera* on 2026-06-15.** All panels and annotations are as in Fig. S5, differing only in the measurement date (2026-06-15).

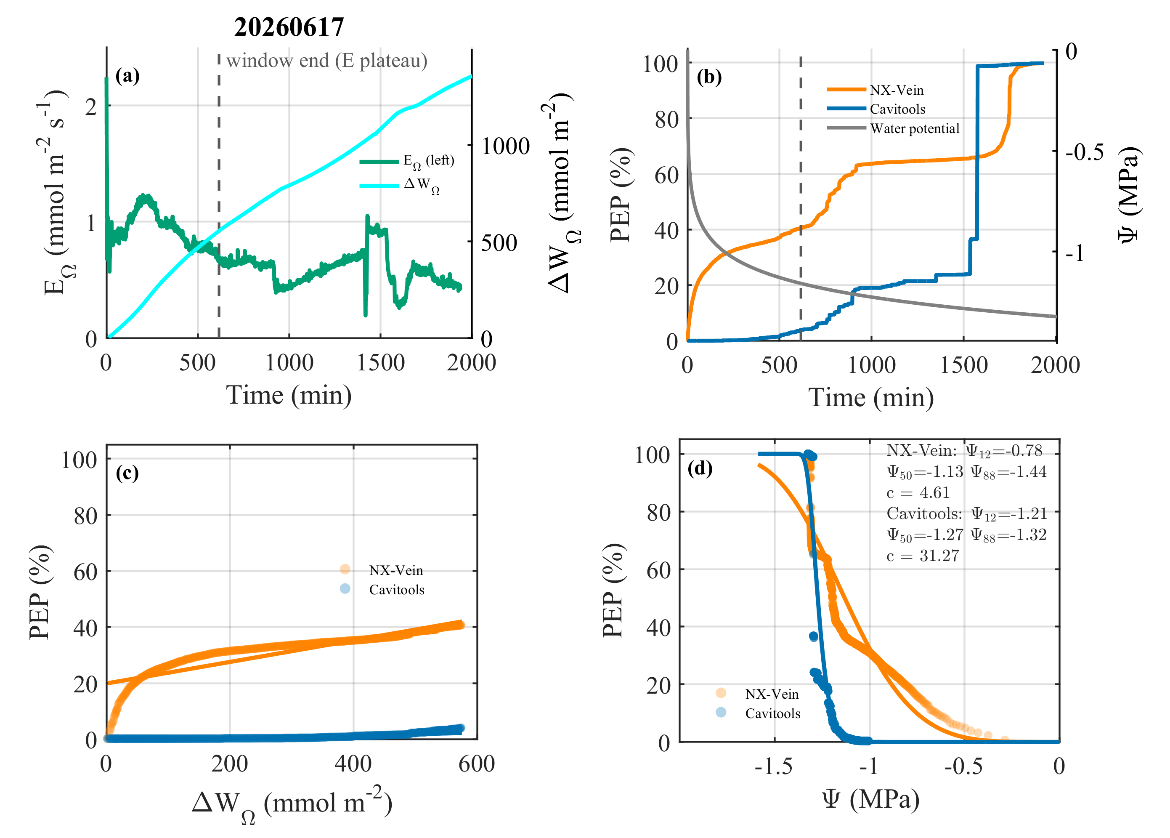

**Fig. S28.** **Dual-algorithm optical embolism analysis for *Triadica sebifera* on 2026-06-17.** All panels and annotations are as in Fig. S5, differing only in the measurement date (2026-06-17).

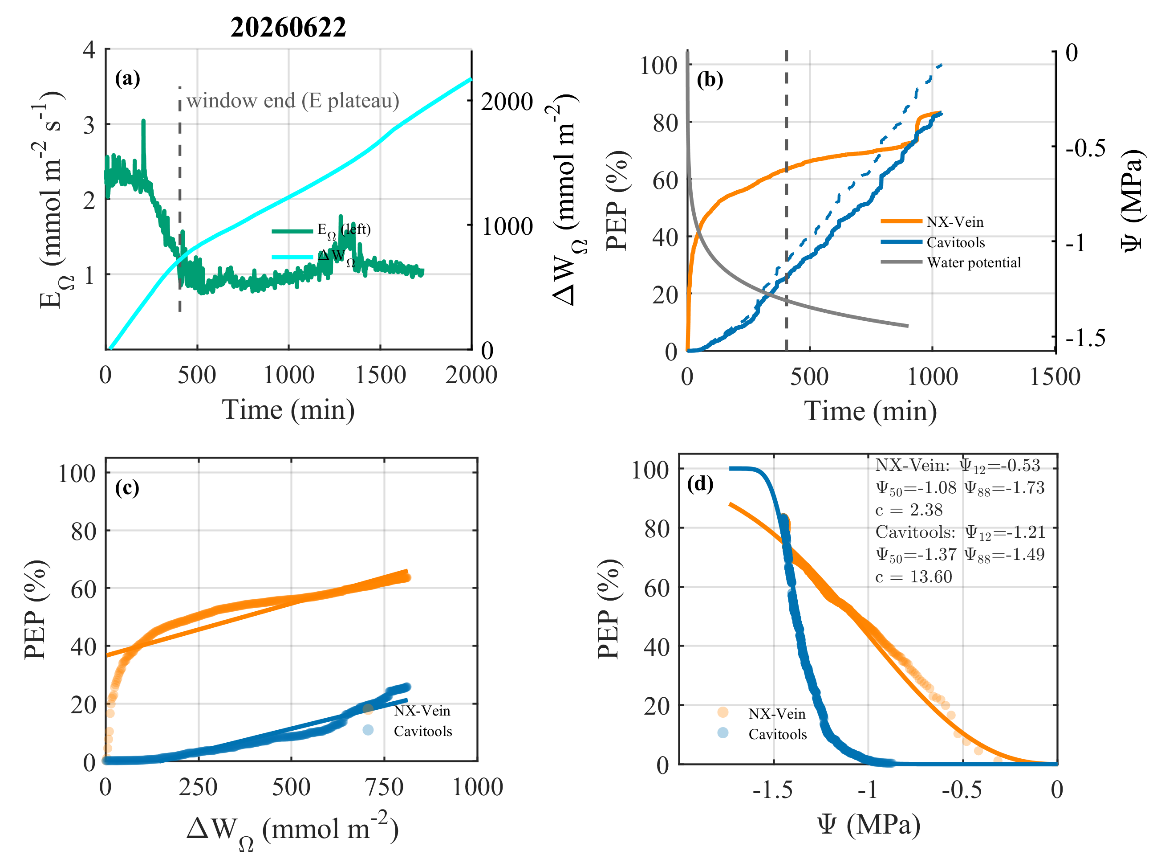

**Fig. S29.** **Dual-algorithm optical embolism analysis for *Triadica sebifera* on 2026-06-22.** All panels and annotations are as in Fig. S5, differing only in the measurement date (2026-06-22).

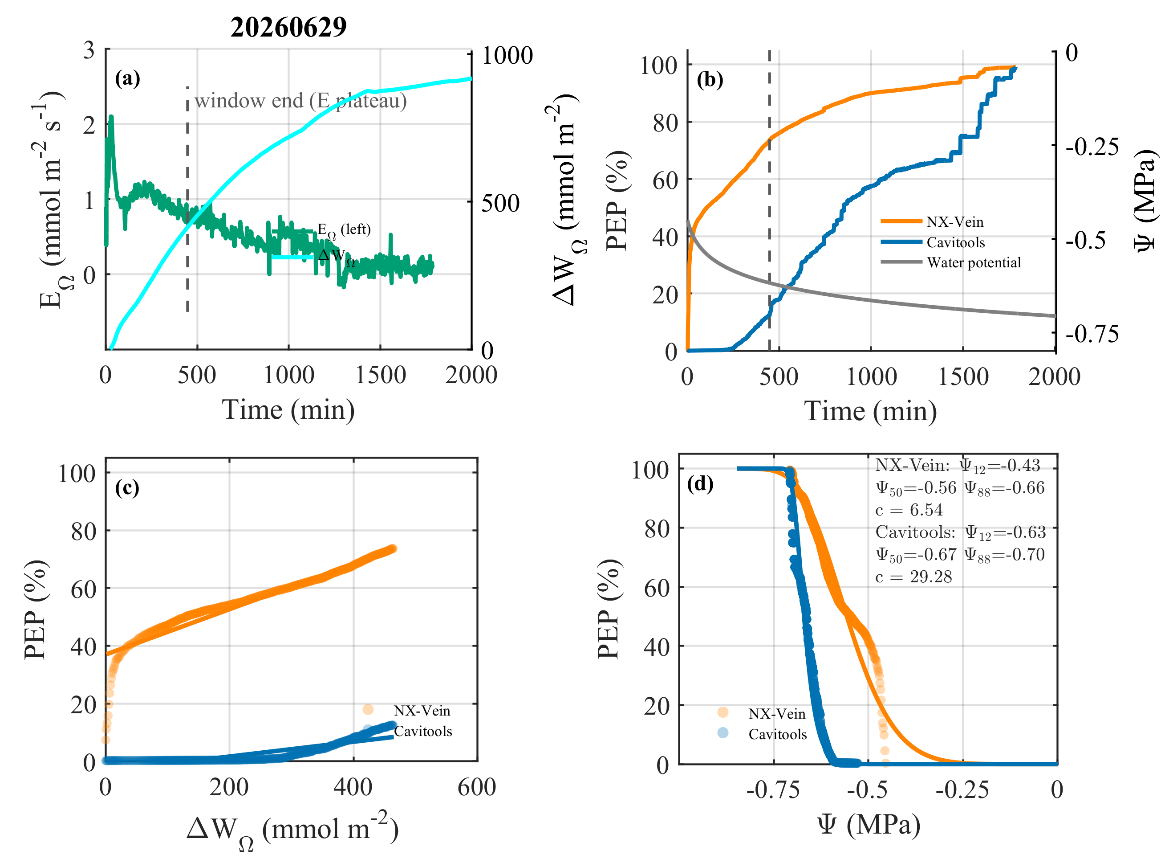

**Fig. S30.** **Dual-algorithm optical embolism analysis for *Triadica sebifera* on 2026-06-29.** All panels and annotations are as in Fig. S5, differing only in the measurement date (2026-06-29).

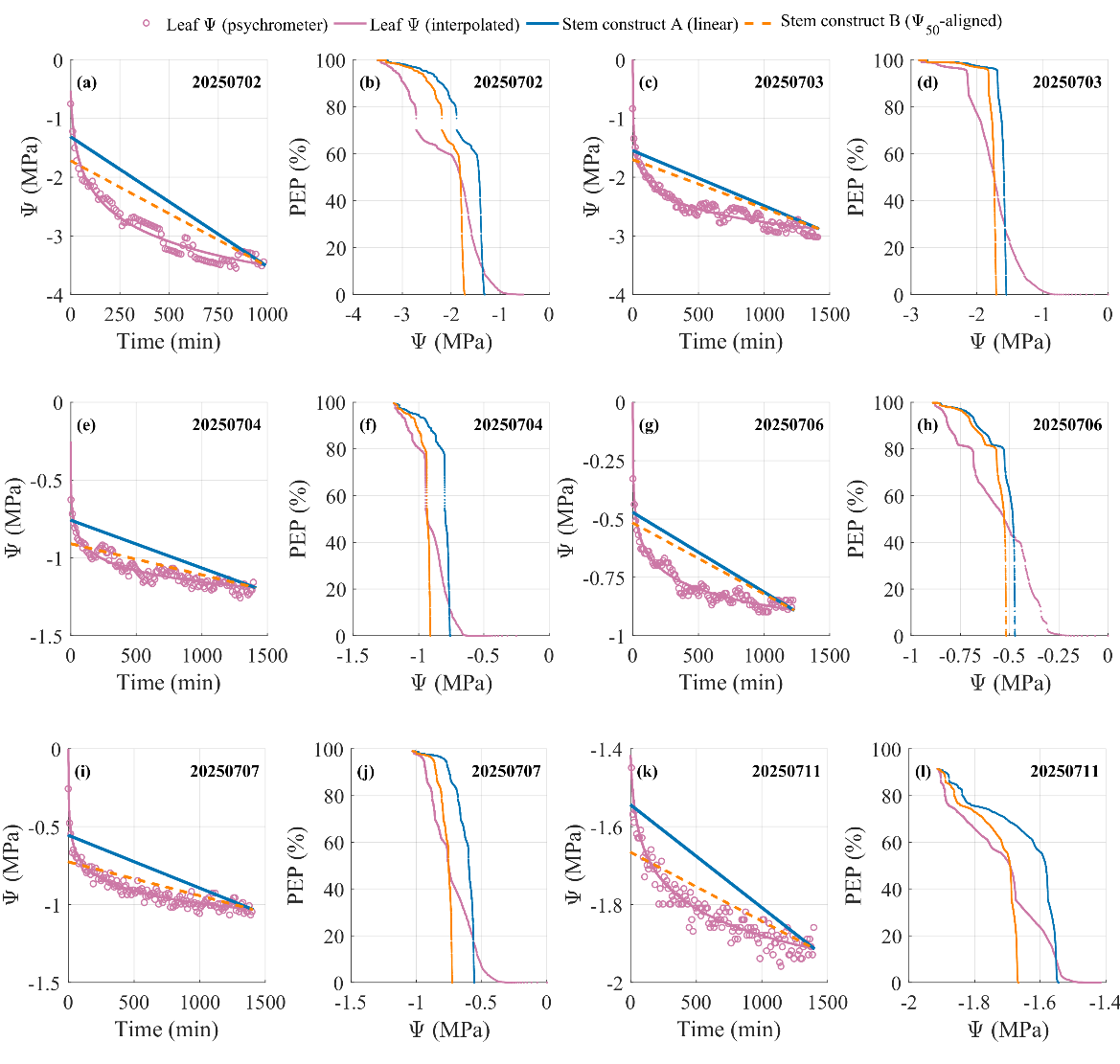

**Fig. S31. Organ-mismatch simulation for six plant-runs of *Triadica sebifera*: 2025-07-02, 2025-07-03, 2025-07-04, 2025-07-06, 2025-07-07, and 2025-07-11.** For each run (one column, two stacked panels): (upper) time course of measured leaf water potential (pink dots; exponential fit, solid line) and the two stem-$\Psi$ constructs — Scheme A (blue solid, linear decline from initial to final $\Psi$) and Scheme B (orange dashed, linear through the PEP = 50% point and the tail); (lower) PEP against the measured leaf-$\Psi$ axis and the two stem axes. Curves shift toward zero under Scheme A and flatten under Scheme B. Summary statistics for all 29 plant-runs are tabulated in Table S6.

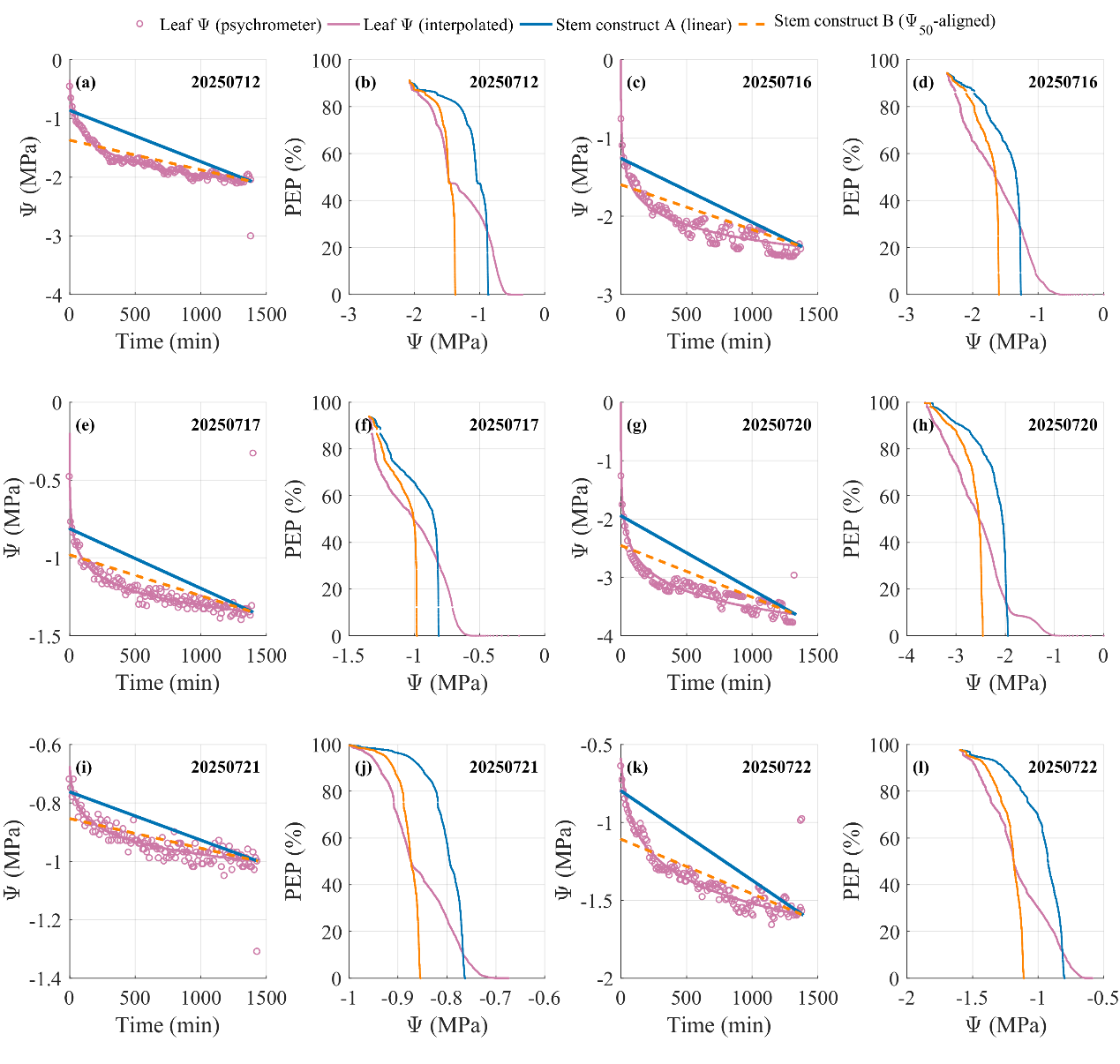

**Fig. S32. Organ-mismatch simulation for six plant-runs of *Triadica sebifera*: 2025-07-12, 2025-07-16, 2025-07-17, 2025-07-20, 2025-07-21, and 2025-07-22.** All panels, symbols, and curves are as described in Fig. S31. Summary statistics for all 29 plant-runs are tabulated in Table S6.

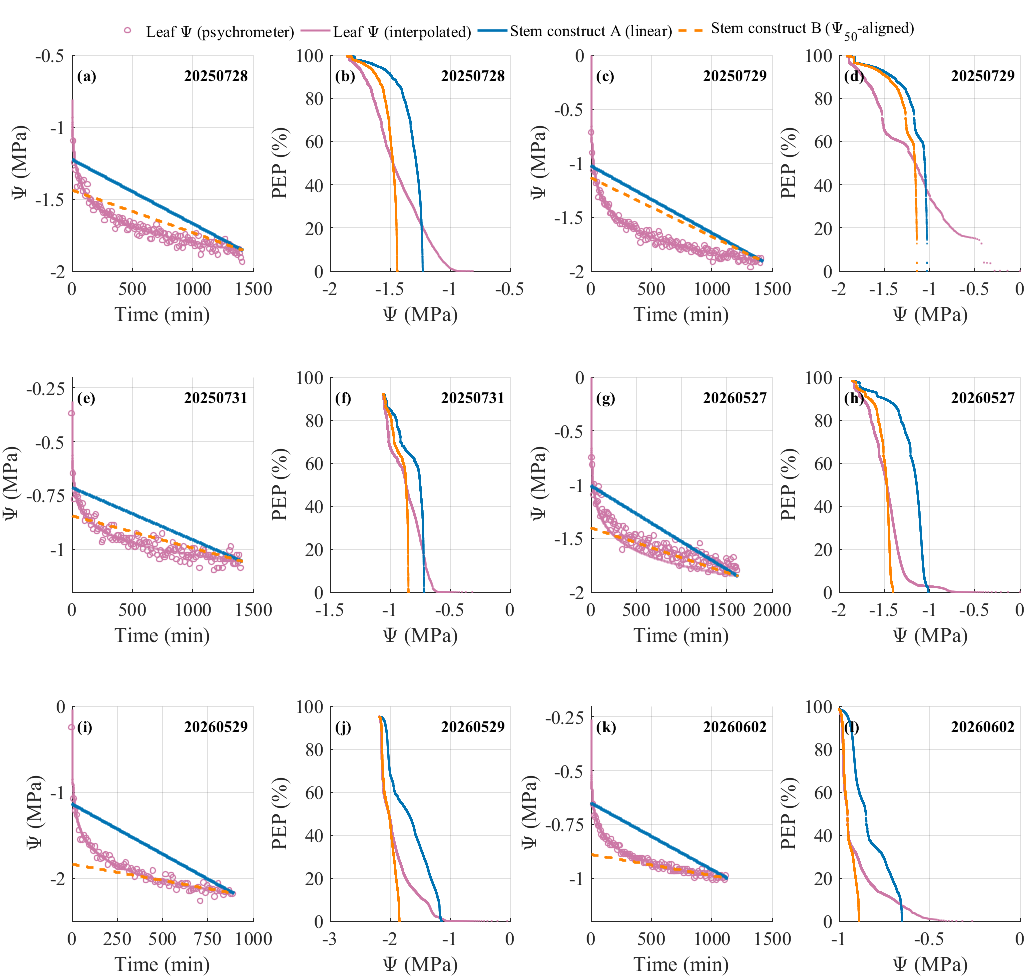

**Fig. S33.** **Organ-mismatch simulation for six plant-runs of *Triadica sebifera*: 2025-07-28, 2025-07-29, 2025-07-31, 2026-05-27, 2026-05-29, and 2026-06-02.** All panels, symbols, and curves are as described in Fig. S31. Summary statistics for all 29 plant-runs are tabulated in Table S6.

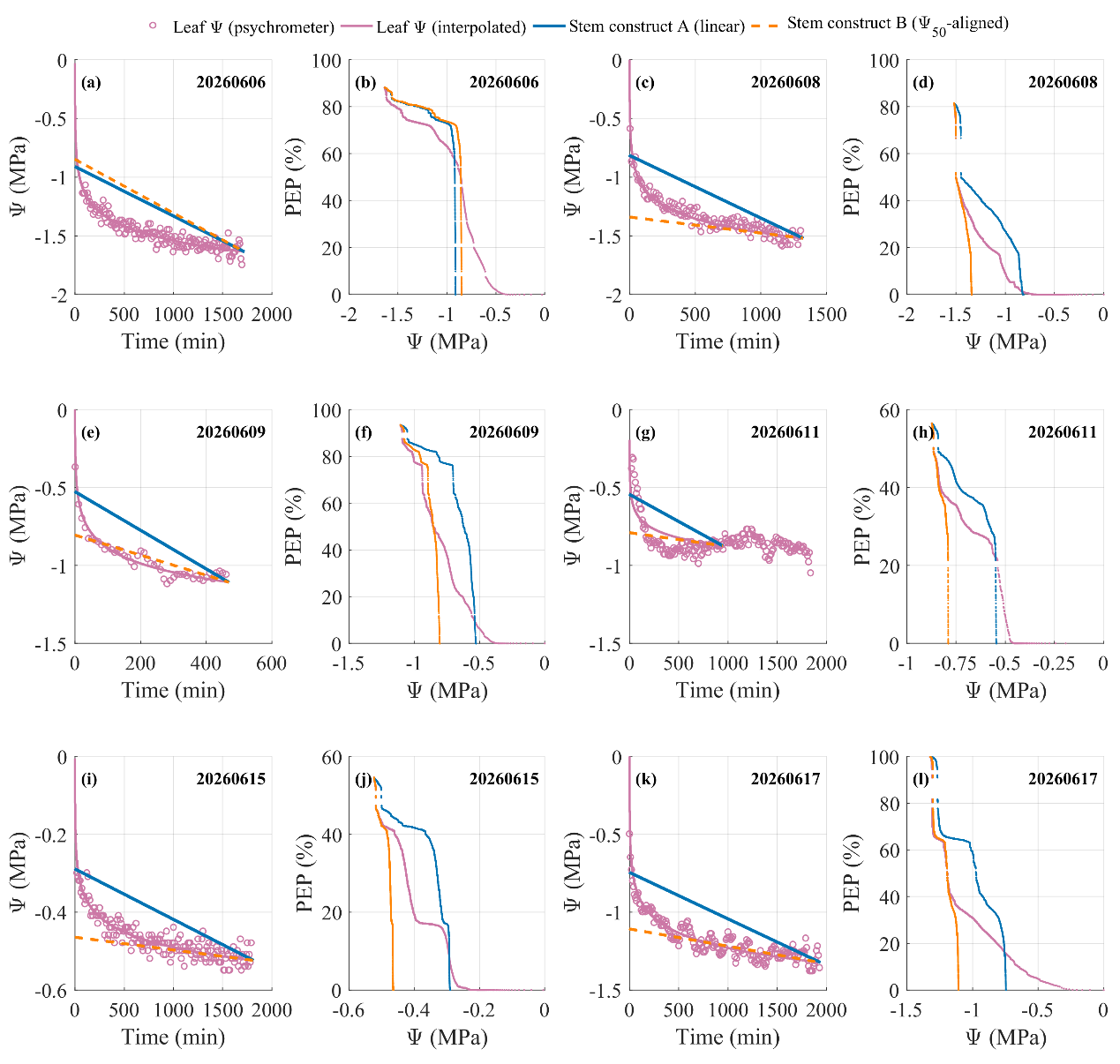

**Fig. S34.** **Organ-mismatch simulation for six plant-runs of *Triadica sebifera*: 2026-06-06, 2026-06-08, 2026-06-09, 2026-06-11, 2026-06-15, and 2026-06-17.** All panels, symbols, and curves are as described in Fig. S31. Summary statistics for all 29 plant-runs are tabulated in Table S6.

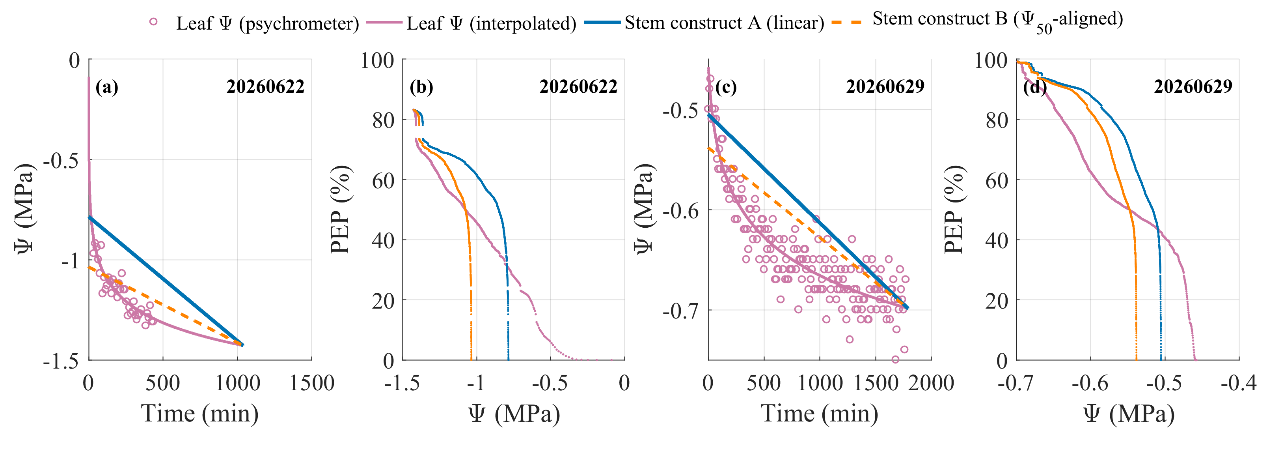

**Fig. S35.** **Organ-mismatch simulation for two plant-runs of *Triadica sebifera*: 2026-06-22 and 2026-06-29.** Note that the layout differs from Figs. S31–S34, with the two runs arranged side-by-side in a single row (one run per column, horizontal pair of panels). Symbols and curves are as described in Fig. S31. Summary statistics for all 29 plant-runs are tabulated in Table S6.
